# Stapled Peptides that Bind LRP1 and Block Tau Uptake

**DOI:** 10.64898/2026.12.09.772533

**Authors:** Amarachi O. Osuji, Caiqin Wang, Mollie K. McGibbon, Jennifer N. Rauch, Joshua A. Kritzer

## Abstract

Alzheimer’s disease and other tauopathies are characterized by the intracellular accumulation of misfolded tau in the brain, resulting in neuronal dysfunction. Tau-dependent pathology is propagated from affected neurons to healthy neurons in a pattern which matches disease progression. The Low-density Lipoprotein Receptor-related Protein 1 (LRP1) was identified as the primary neuronal receptor responsible for tau uptake, and LRP1 depletion slowed spread of tau pathology. In this work, we tested the ability of synthetic peptides to block the LRP1-tau interaction and prevent tau uptake. We developed novel assays for LRP1-tau interactions, tested a panel of peptides, developed comprehensive sequence-activity relationships for the most potent peptide, and tested analogs with all-hydrocarbon staples. The best-performing stapled peptides were nontoxic, they were resistant to biological degradation, and they showed inhibition of tau uptake in a neuroglioma cell line. Additionally, a stapled peptide inhibitor blocked tau uptake in human induced pluripotent stem cell (iPSC)-derived neurons, and it had a 30-minute plasma half-life in mouse after intravenous injection with 0.3% of administered compound reaching the brain. These results suggest that brain-penetrant peptides may be a viable modality for blocking the LRP1-tau interaction and slowing the progression of tau pathology in Alzheimer’s disease and other tauopathies.

## Introduction

Tauopathies such as Alzheimer’s disease (AD), progressive supranuclear palsy, corticobasal degeneration, Pick’s disease, and chronic traumatic encephalopathy are neurodegenerative conditions characterized by the misfolding and accumulation of the microtubule-associated protein tau.^1^ Disease progression is mediated by neuron-to-neuron transmission of pathological tau seeds which, following internalization, template the misfolding of healthy tau leading to neuronal death.^2,3^ Spread of tau pathology correlates with regions of neurodegeneration and associated worsening of cognitive symptoms,^2–5^ suggesting that slowing or preventing tau propagation may slow progression of the disease.

Recently, low-density lipoprotein receptor-related protein 1 (LRP1) has been identified as the primary receptor for tau uptake and spread in neurons.^6,7^ LRP1 knockdown reduced uptake of tau in H4 neuroglioma cells and in induced pluripotent stem cell (iPSC)-derived neurons. LRP1 knockdown also decreased the spread of tau in an AAV-based mouse model of tau propagation.^6^ This work suggests that blocking the LRP1/tau interaction using a pharmacological agent could also slow or stop tau propagation. Work by other researchers has tested the abilities of antibodies, proteins, and LRP1-derived peptides to block the LRP1/tau interaction, validating this protein-protein interaction as a target for blocking tau internalization.^7–10^

LRP1 is a large signalling and endocytic receptor with many native ligands including the receptor-associated protein (RAP), which acts as a chaperone to promote proper folding,^11^ and apolipoprotein E (apoE), which mediates its lipid-internalization functions.^12^ Due to the role of LRP1 as a transporter across the blood-brain barrier (BBB), several groups have reported efforts to develop LRP1-binding peptides and demonstrated their activity as BBB shuttles.^13–18^ Additional groups have sought to use LRP1 as a receptor for the targeted internalization and degradation of extracellular proteins.^19–21^ However, no existing peptide ligands of LRP1 have been reported as inhibitors of the LRP1-tau interaction. In this work, we sought to evaluate LRP1-binding peptides as brain-penetrant compounds for blocking tau uptake (Fig. 1). We developed a new and sensitive AlphaLISA to detect direct LRP1/tau binding. We used this assay to screen candidate peptides as inhibitors of the LRP1-tau interaction. We then applied all-hydrocarbon staples to the most potent inhibitor, producing stapled peptides which block tau uptake in cultured neuroglioma cells and in human iPSC-derived neurons.

**Figure 1.**
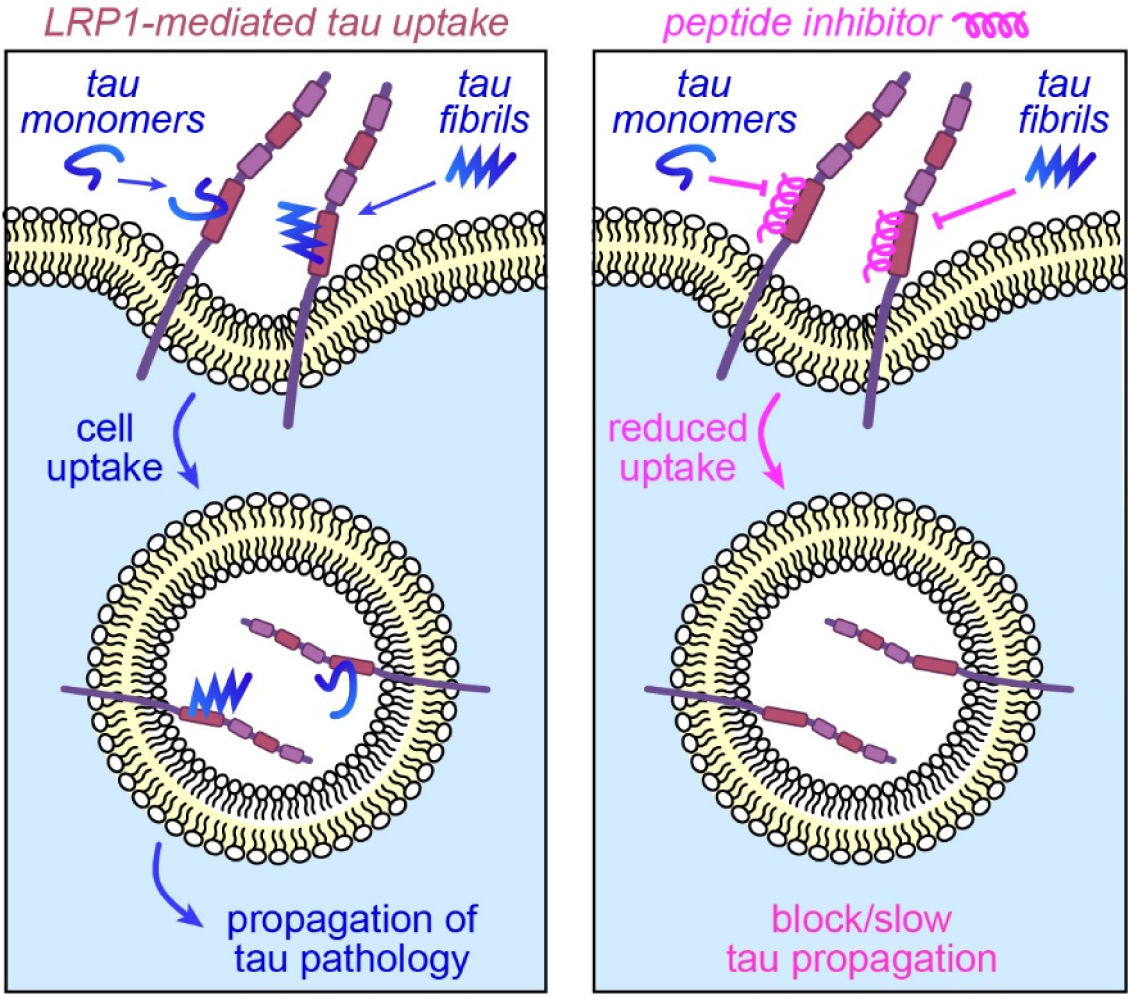
Blocking LRP1-mediated tau uptake with a peptide inhibitor. We hypothesized that a peptide ligand for LRP1 could block tau uptake by healthy neurons. Based on prior work on the LRP1-tau interaction, this would potentially slow tau propagation in AD and other tauopathies.

## Results

### Peptide Ligands of LRP1 inhibit the LRP1-d4/tau Interaction

Prior work implicated extracellular domain 4 of LRP1 (LRP1-d4) as the most critical domain for tau binding and uptake.^6,22^ To more sensitively detect inhibition of the LRP1-d4/tau interaction, we developed a new AlphaLISA assay. Cross-titration tests showed that this assay could detect association of recombinant, Fc-fused LRP1-d4 (Fc-LRP1-d4) with recombinant tau monomers and pre-formed tau fibrils at reagent concentrations in the 100 to 1000 ng/mL range (Figs. S1, S2). These tests also suggested optimal concentrations for a competitive inhibition assay. To validate the competitive inhibition AlphaLISA, we used full-length Receptor-Associated Protein (RAP) as a positive control. In this assay, we found that RAP inhibited LRP1-d4/tau with an IC_50_ of 3.1 nM for tau monomers and 50.0 nM for tau fibrils (Fig. 2a,b); these results are consistent with prior work.^6,22^ Next, we surveyed prior work which developed LRP1 ligands as shuttles for the blood-brain-barrier, identifying nine candidate sequences derived from native proteins or phage display selections.^13–18,23–29^ Seven were linear peptides, one was disulfide-cyclized, and one was hydrocarbon-stapled. We synthesized and tested these peptides in the LRP1/tau inhibition assay. The results were characterized by three distinct subsets (Fig. 2a-c, Table 1). One group of peptides showed dose-dependent inhibition of LRP1-d4’s interaction with both tau monomers and fibrils. These included a peptide derived from RAP, a stapled version of the RAP-derived peptide, disulfide-constrained KS-847, and the phage-display-derived peptide L57 (Fig. 2a).^13,16,17,28–30^ A separate subgroup of peptides showed inhibitory potency for blocking association of LRP1-d4 with tau fibrils, but not monomers. This subgroup included peptide P3, a sequence from the human prion protein,^27^ and angiopep-2, which is the most widely applied LRP1-based peptide BBB shuttle (Fig. 2b).^23,24^ A third set of peptides inhibited the association of tau monomers with LRP1-d4 in a simple, dose-dependent manner, but with tau fibrils these peptides *increased* LRP1-d4/tau association at moderate concentrations before returning to baseline or inhibiting association at high concentrations (Fig. 2c). This subgroup of peptides included M1, peptide 2, and apoE_(130-149)_, which are derived from a phage display selection, matrix metalloprotease 9, and apolipoprotein E, respectively.^18,25,26,31^ The mechanisms of these peptides were not examined further. However, biphasic behavior in a proximity-driven assay (a “hook effect”) can arise when compounds have affinity for both interaction partners, such that sub-stoichiometric amounts bring the interaction partners together and super-stoichiometric amounts block the interaction.

**Figure 2.**
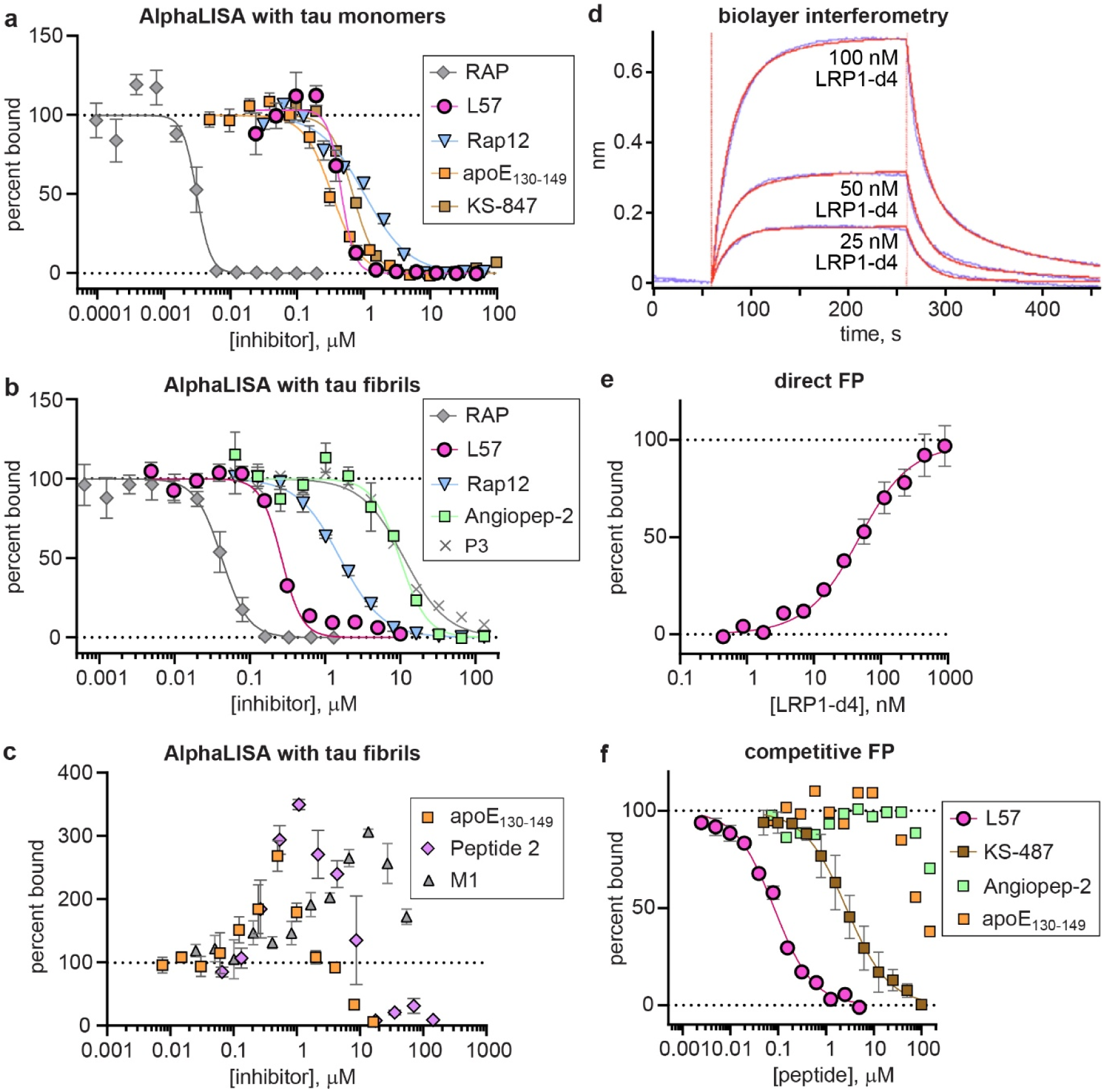
Peptide inhibitors of the LRP1/tau interaction. (a) Data from AlphaLISA assays measuring inhibition of Fc-LRP1-d4 binding to recombinant monomeric tau. (b) Data from AlphaLISA assays measuring inhibition of Fc-LRP1-d4 binding to pre-formed tau fibrils. IC_50_ values are shown in Table 1 and complete data are shown in Fig. S5. (c) AlphaLISA data showing a hook effect for LRP1-d4 binding to tau fibrils for peptides M1, Peptide 2, and apoE_(130-149)_. (d) Binding of biotinylated L57 to recombinant fc-LRP1-d4 measured by biolayer interferometry. Blue curves show raw experimental data at the indicated concentrations of L57 and red curves are theoretical curve fits used to calculate K_d_. (e) Binding of 20 nM fluorescein-labeled L57 to indicated concentrations of recombinant maltose-binding protein-fused LRP1-d4, measured by fluorescence polarization as previously reported.^22^ (f) Competition of peptides KS-487, apoE_(130-149)_, and angiopep-2 with 20 nM fluorescein-labeled L57 for binding to 100 nM maltose-binding protein-fused LRP1-d4. All error bars show standard error of the mean of three independent trials.

**Table 1.** Inhibitory potencies for peptides that block the interaction between LRP1 domain 4 and tau monomers or tau fibrils. *n/o* indicates no inhibition observed up to 65 μM peptide. *`R`_8_* and *`S`_5_* denote the unnatural amino acids (*R*)-2-(7-octenyl)alanine and (*S*)-2-(4-pentenyl)alanine, respectively. `J` denotes norleucine, a methionine isostere. IC_50_ values are reported as the average and standard error of the mean for three independent trials.

| **Name** | **Sequence** | **IC<sub>50</sub> (μM)<br>tau monomers** | **IC<sub>50</sub> (μM)<br>tau fibrils** |
|---|---|---|---|
| L57 | TWPKHFDKHTFYSILKLGKH | 0.39 ± 0.04 | 0.17 ± 0.06 |
| Rap12 | EAKIEKHNHYQK | 2.06 ± 0.54 | 3.56 ± 1.65 |
| st-Rap12 | *R<sub>8</sub>*AKIEKH*S<sub>5</sub>*HYQK | 9.64 ± 2.86 | 5.61 ± 0.65 |
| KS-487 | GTPCTYKYJLAEJC | 7.50 ± 1.85 | 1.19 ± 0.12 |
| Angiopep-2 | TFFYGGSRGKRNNFKTEEY | *n/o* | 7.94 ± 1.49 |
| P3 | QWNKPSKPKTNMKH | *n/o* | 10.7 ± 2.38 |
| apoE<sub>(130-149)</sub> | TEELRVRLASHLRKLRKRLL | 0.20 ± 0.06 | *hook effect* |
| M1 | TFYGGRPKRNNFLRGIR | 4.63 ± 2.08 | *hook effect* |
| Peptide 2 | SGRGKMLLFSGRRLWRFDVKAQ | 0.60 ± 0.16 | *hook effect* |

### Peptide L57 is a mid-nanomolar LRP1 ligand

L57 showed the highest inhibitory potency for blocking LRP1-d4’s association with both tau monomers and tau fibrils (IC_50_ values of 390 nM for tau monomers and 170 nM for tau fibrils, Fig. 2a,b). We next sought to confirm that L57 binds directly to LRP1-d4. We used biolayer interferometry (BLI) to measure binding between a biotin-labeled L57 and Fc-LRP1-d4, and we found that L57 binds LRP1-d4 with a K_d_ of 34 nM (Fig. 2d). We also used a recently reported fluorescence polarization assay, which measured the binding between fluorescein-labeled L57 and a minimized recombinant maltose-binding protein fusion of LRP1-d4.^22^ In the fluorescence polarization assay, L57 bound with a K_d_ of 37 nM (Fig. 2e) which is consistent with our recently reported results^22^ and with the BLI results. We observed no binding of L57 to tau in both assays (Fig. S6).

### Peptides bind LRP1 in distinct binding modes

Having observed three distinct effects of LRP1-binding peptides on LRP1’s association with tau, we hypothesized that these peptides may have distinct binding modes with LRP1 domain 4. To evaluate this hypothesis, we used the fluorescence polarization assay to examine whether representative peptides from each subset were competitive with fluorescein-labelled L57 for LRP1-d4 binding. Non-labelled L57 had an IC_50_ of 81 ± 4 nM in this assay. KS-487, another peptide which inhibited association of LRP1 with both tau monomers and tau fibrils, showed direct and saturating competition with fluorescein-labelled L57, with an IC_50_ of 2.8 ± 0.8 μM. By contrast, angiopep-2 (which inhibited LRP1 binding to tau fibrils but not monomers) and apoE_(130-149)_ (which inhibited LRP1 binding to tau monomers with similar potency to L57, but showed a hook effect with tau fibrils) showed some competition but only at the highest concentrations tested. Overall, these data support a model in which peptides can bind to LRP1-d4 in multiple independent binding modes.

### Structure-Activity Relationships of L57

L57 is a 20-mer peptide with all natural amino acids. To better understand its structure-activity relationships, we prepared a 479-peptide microarray which included comprehensive amino acid scans, systematic truncations, and substitution of several non-canonical amino acids at each position. The microarray was probed with Fc-fused LRP1-d4, and the Fc domain was detected with dye-labeled anti-human IgG antibody. The resulting data provided a global snapshot of structure-activity relationships for peptide L57 (Fig. 3a, Table S2).

**Figure 3.**
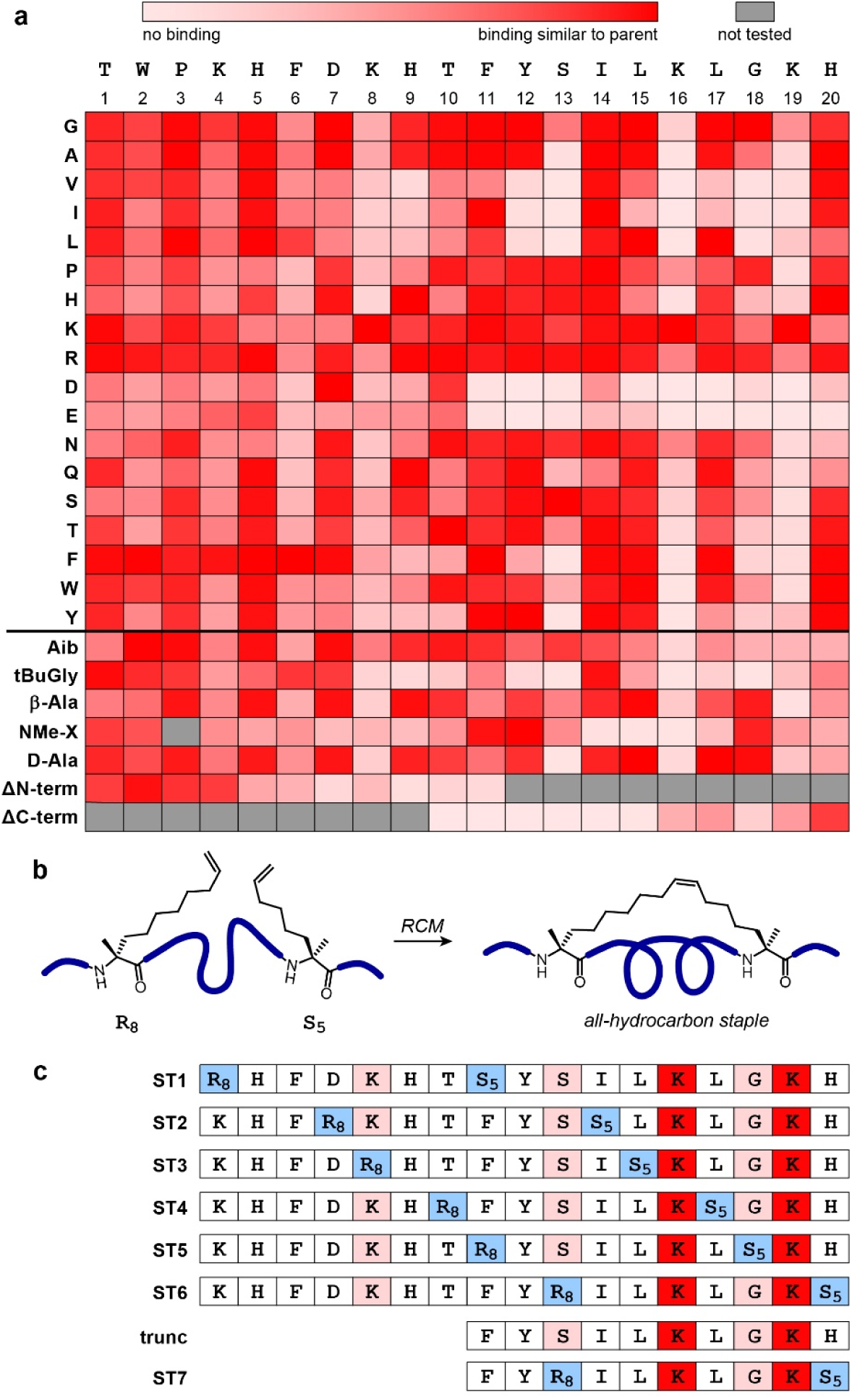
Structure-activity relationships for L57 and design of stapled analogs. (a) A library of 479 peptides was synthesized and immobilized on microarray slides, then incubated with 0.1 μg/mL recombinant Fc-LRP1-d4 for 1 hour at 30 °C. Following incubation, fluorescently labeled anti-human IgG antibody was added at 1 mg/mL for 1 hour. After washing, slides were scanned to capture fluorescence intensity. Data are shown as a relative heat map, with red color intensity correlating to normalized signal. Complete data are provided in Table S2. (b) Side-chain stapling using α-methylated, olefin-containing amino acids and ring-closing metathesis (RCM).^33,34^ (c) Structure-activity data from the microarray were used to design seven *(i,i+7)*-stapled peptides, numbered ST1-ST7.

The data revealed three important hotspot residues in the C-terminal half of L57 (Ser13, Lys16, and Lys19). Positive charges at Lys16 and Lys19 were important, since substitution of Arg at these positions retained activity while most other substitutions lost activity. A strong contribution of lysine residues to binding was expected given the overall negatively charged composition of LRP1-d4 and the overall positively charged composition of the LRP1-interacting domain of tau.^6,22^ Importantly, Lys8 in the N-terminal half of L57 was identified as a secondary hot spot, while Lys4 was relatively tolerant to substitutions. We also observed that introduction of negatively charged residues was particularly detrimental to binding in the C-terminal half of L57, further indicating that positive charges in the C-terminal portion (Lys16 and Lys19) were specifically important for binding to LRP1-d4. Truncation studies also suggested that up to four residues could be removed from the N-terminus while retaining high binding activity, but only one residue could be removed from the C-terminus. While these truncation studies may be influenced by the fact that the peptides were anchored to the array at their C-termini, overall they added to the evidence that the C-terminal portion of L57 was the most critical for binding to LRP1-d4.

The microarray data suggested a complex role for Ser13. Substitution of alanine, other aliphatic residues, and negatively charged residues led to a large loss of activity, but a variety of other substitutions were tolerated including glycine and proline. These results suggested a structural role for Ser13 rather than participation in a discrete binding interaction. More broadly, substitutions of α-helix-destabilizing residues such as N-methylated residues or *tert*-butylglycine generally led to loss of binding to Fc-LRP1-d4, especially when substituted in the C-terminal half. Conversely, α-helix-compatible and α-helix-promoting substitutions such as β-alanine and aminoisobutyric acid were better tolerated. These artificial amino acid scans thus provided multiple independent pieces of evidence that suggested L57 binds LRP1-d4 in an α-helical conformation, especially in the C-terminal half of the peptide. In this context, the structural role of Ser13 could be as a helix cap,^32^ which is consistent with the other residues tolerated at this position.

### Design and Evaluation of Stapled Peptides

Proteolytic stability is a common liability for unmodified peptides, including L57.^13^ We next sought to structurally stabilize L57 using covalent constraints, which we hypothesized would increase proteolytic stability. Since multiple lines of data from the microarrays suggested α-helical structure and broad tolerance for α, α-disubstituted amino acids, we used the well-established all-hydrocarbon stapling strategy.^33,34^ Specifically, we employed (*i, i+7)* olefin stapling using *R*-2-(7′-octenyl)alanine (R_8_) and S-2-(4′-pentenyl)alanine (S_5_) residues and a ring-closing metathesis reaction (Fig. 3b).^33,34^ We also truncated the first three residues of L57, as the microarray data suggested these residues were relatively unimportant for binding to LRP1-d4. We prepared six 17-mer peptides with staples at different positions, avoiding substitutions at Lys16 and Lys19, the most important hotspot residues (Fig. 3c). We also prepared a shorter truncated peptide, containing only the C-terminal ten residues, and a stapled version of the truncated peptide. The ring-closing metathesis reaction is known to generate a mix of *cis* and *trans* isomers, either of which can promote helical structures for *(i,i+7)* stapling.^33,34^ For six of the seven stapled peptides, we were able to separate and test both stereoisomers. Since pairs of stereoisomers generally showed similar results, we report results for the later-eluting set of isomers (ST1, ST2, etc) in the main text and results for the earlier-eluting set of isomers (ST1.1, ST2.1, etc) in the supplement. For peptide ST5, we were unable to resolve stereoisomers and we assumed the product was a mixture of both stereoisomers.

We tested the stapled peptides in the AlphaLISA assays, and we found that most of the stapled peptides inhibited LRP1-d4 binding to tau monomers and tau fibrils in a clear, dose-dependent manner (Fig. S7, Table S3). Peptides ST3 and ST4 showed some irregular behavior in assays with tau fibrils, suggesting potential nonspecific interactions. IC_50_ values for all stapled peptides ranged from 0.2 to 1.05 μM. None of the stapled analogs inhibited the interaction between LRP1-d4 and tau fibrils more potently than L57, but ST2 and ST6 showed mild improvement of inhibitory potency for blocking the interaction of LRP1-d4 with tau monomers.

The all-hydrocarbon stapling strategy can enhance secondary structure of helical peptides and improve their resistance to degradation by proteases.^33^ We used circular dichroism (CD) spectroscopy to examine the secondary structure of L57 and its stapled analogs. L57 showed a CD spectrum consistent with a random coil, while all the stapled peptides showed the characteristic spectrum of a primarily α-helical peptide, with negative bands near 222 and 208 nm (Fig. S8). The intensities of these minima indicated a mild to moderate degree of α-helical structure across the series.

We also measured the proteolytic stability of peptides by measuring persistence in a fresh HeLa cell lysate. This assay represents a more stringent test than incubation in pre-frozen serum.^35–37^ L57 degraded rapidly, with only 38% remaining after 1 hour and no peptide remaining after 3 hours. All stapled peptides showed much greater proteolytic resistance, with between 10% and 74% remaining even after 6 hours (Fig. S9).

Peptide ST5 showed a relatively high degree of helical structure (53%, Fig. S8) and excellent resistance to proteolytic degradation (over 50% remaining after six hours, Fig. S9). We prepared a biotinylated version of ST5 and tested its binding affinity by biolayer interferometry. ST5 had a Kd of 250 ± 25 nM for binding Fc-LRP1-d4, roughly 7-fold less affinity than L57 (Fig. S6).

### L57 and Stapled Analogs Block Tau Uptake

Previous work showed that LRP1-binding proteins such as RAP could block tau uptake in H4 neuroglioma cells.^6^ To test whether our stapled peptides could also block tau uptake, we exposed cells to Alexa Fluor 647-labeled tau monomers and peptides for 1 hour, then quantified uptake by flow cytometry. This was a relatively short time point which allowed us to measure effects on initial uptake of tau. We observed that L57 inhibited tau uptake with an IC_50_ of 0.29 μM (Fig. 4a), consistent with recently published data.^22^ As a control, we prepared an L57 analog with the three most important hotspot residues (Ser13, Lys16, and Lys19) substituted with alanine. While the triple-substituted analog retained some inhibitory potency in the AlphaLISA (Fig. S5), it showed no activity for blocking tau uptake in the cell-based assay (Fig. 4a). We next tested the stapled peptides in this assay. We found they were somewhat less potent than L57, with IC_50_ values ranging from 1.5 μM to over 40 μM (Figs. 4a, S10).

**Figure 4.**
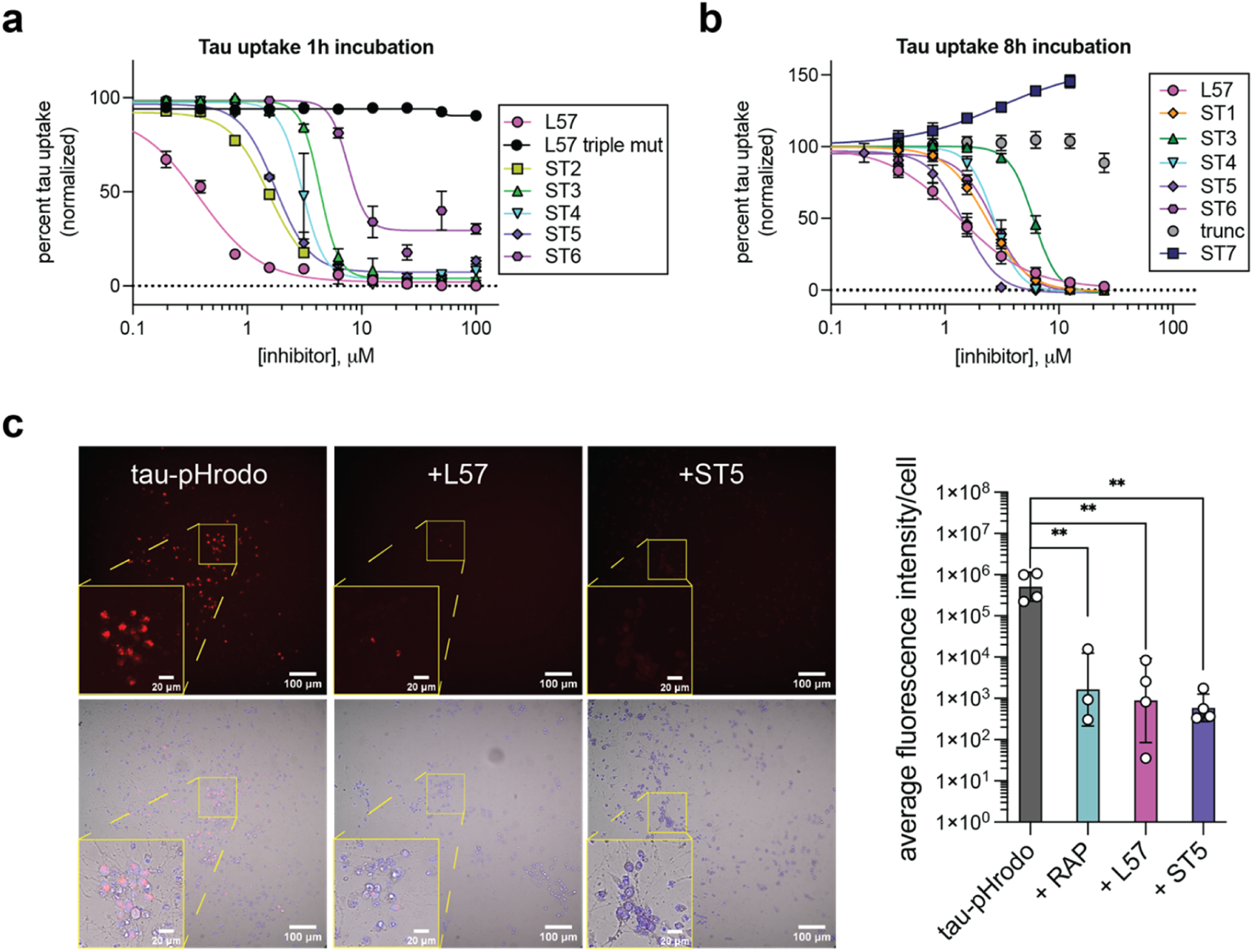
Stapled peptides inhibit tau uptake in cultured neuroglioma cells and in induced pluripotent stem cell-derived neurons (iPSNs). (a) Competition of monomeric tau uptake in H4 neuroglioma cells after 1 hour of incubation. Percent tau uptake was quantified by flow cytometry and data were normalized to untreated cells (0% positive) and cells treated with tau only (100% positive). Additional data are shown in Fig. S10. (b) Competition of monomeric tau uptake in H4 neuroglioma cells after 8 hours of incubation. Percent tau uptake was quantified by flow cytometry and data were normalized to untreated cells (0% positive) and cells treated with tau only (100% positive). Average IC_50_ values from 3 or 4 independent experiments are listed in Table S4. (c) Competition of pHrodo-labeled monomeric tau uptake in IPSC-derived neurons after 8 hours of incubation. Images were quantified for average fluorescence per cell as described in Methods.

Based on the lysate stability assays, which suggested the stapled peptides have better biological stability than L57, we next tested L57 and stapled analogs over a longer time course. After a pilot test of different time points and after assessing cell viability at high peptide concentrations (Fig. S11), we decided to measure dose-dependence for an 8 hour incubation. Under these conditions, L57 had an IC_50_ value of 1.44 μM while stapled peptides ranged in potency from 1.7 to > 25 μM (Figs. 4b, S12, Table S4). Unexpectedly, the truncated 10-mer stapled peptides ST7 and ST7.1 showed *increased* tau uptake at low micromolar concentrations, and substantial toxicity at higher micromolar concentrations (Figs. 4b, S12). This effect could be due to direct promotion of LRP1-tau interactions, or possibly indirect effects on LRP1 endosomal recycling and/or membrane integrity.

Based on our results in H4 neuroglioma cells, we then tested inhibition of tau uptake by human iPSC-derived neurons. To increase sensitivity of the uptake assay, we labelled monomeric tau with pHrodo, a pH-sensitive dye that fluoresces only upon internalization and acidification of late endosomes. When applied at 5 μM, control protein RAP blocked over 99% of tau-pHrodo internalization. When tested at high concentrations, we found that both L57 and ST5 also blocked over 99% of tau-pHrodo internalization in iPSC-derived neurons (Fig. 4c).

Finally, while greater potency is likely required for testing in animal models, we sought to identify whether L57 and a representative stapled analog would penetrate the blood-brain barrier. We administered L57 and peptide ST5 at 20 mg/kg through intravenous injection and monitored plasma levels and brain levels over 30 minutes. L57 had a half-life of roughly 3.2 minutes, with no detectable penetration to the brain. By contrast, ST5 had a half-life of 25.5 minutes and maintained a concentration in brain of roughly 1.1% of the concentration in plasma, representing a total amount delivered of roughly 0.3% of injected material (Fig. S14).

## Discussion

LRP1 has been extensively studied for its roles in lipid metabolism, BBB transport, and receptor-mediated endocytosis of various ligands.^38,39^ Its role as a primary mediator of tau uptake and propagation was only recently identified.^6^ Many mechanistic details regarding tau propagation remain poorly understood, including how tau escapes endosomes, the most relevant forms of tau which cause propagation of tau pathology, the effects of tau propagation on astrocytes and glia, and additional mechanisms of tau propagation such as exosomes.^40,41^ Still, robust inhibition of tau propagation is observed when LRP1 is knocked down or blocked in human cultured cell lines and in mouse models.^6^ These prior results suggest that pharmacological agents that block LRP1-mediated tau uptake could slow propagation of tau and thus slow progression of Alzheimer’s disease and other tauopathies.

Prior work sought antibodies and proteins that could block tau propagation, mostly by binding tau,^7,9,42,43^ and our recent work identified candidate small molecules to block the LRP1-tau interaction.^22^ In this work, we sought to develop peptides that bind LRP1 and block its interactions with tau monomers and tau fibrils. Peptides are a privileged chemical space for blocking protein-protein interactions and while peptides are normally challenging to deliver to the brain, LRP1 binding was previously shown to confer substantial brain penetration to a large collection of peptides.^13–21^ However, it was unclear whether any of these peptides bound the domains of LRP1 that are relevant for tau binding (domain 4 and, to a lesser extent, domain 2).^6,22^ Our work demonstrates that the artificial peptide L57 and the natural-sequence-derived peptides apoE_(120-149)_ and RAP_(251-262)_ bind domain 4 of LRP1 and that they compete with tau. Further, different subsets of peptides showed divergent effects on LRP1-tau interactions with tau monomers and tau fibrils. Prior work has suggested that LRP1-d4 may engage tau and other ligands through multiple overlapping binding sites,^6,7,9,22^ and our findings are consistent with this model. Our data also suggest that monomeric and fibrillar tau engage LRP1 through similar, but not identical, binding mechanisms.

L57 was originally identified as an LRP1 ligand through phage display screening and it was subsequently developed as a BBB shuttle.^14,29^ Here, we showed L57 has nanomolar affinity for LRP1-d4 using multiple binding assays, and that it inhibited tau binding. L57 was able to block completely the association of tau monomers and tau fibrils with LRP1-d4, suggesting that L57 binds and blocks the major tau-binding surface of LRP1-d4. The peptide contains several positively charged residues including Lys16 and Lys19 which were identified as hotspots during amino acid scans. This matches previous work showing that LRP1 recognition is largely driven by lysine residues in LRP1 ligands, including RAP, L57, and tau.^6,22,44–46^

Prior work applying hydrocarbon stapling to RAP_(251-262)_ produced stapled analogs with improved BBB penetration.^17^ We found that stapled analogs of L57 were similar in potency to L57 in biochemical competition assays and in cell-based assays measuring tau uptake after 8 hours of incubation. The lack of correlation between helical structure and activity suggests that receptor recognition may not be dependent on a rigidly preorganized secondary structure. Instead, LRP1 binding may occur through an ensemble of partially helical ligand conformations in which omnidirectional electrostatic interactions mediated by key lysine residues remain the dominant energetic contributors.

Our results imply that the binding between LRP1 and tau is complex, involving multiple distinct binding sites or modes. This was most evident in competition experiments, where peptides with similar potency in inhibition assays showed different degrees of competition with L57. Also, a hook effect was observed for three peptides, including apoE_(120-149)_, exclusively with fibrillar tau, while a regular dose-dependent inhibition curve was observed with monomeric tau. These data suggest that these peptides may engage a binding pocket on fibrillar tau that is not present on monomeric tau, leading to ternary complex formation between the peptide, tau, and LRP1. Alternatively, an avidity-driven, multi-site interaction between LRP1 and tau may be potentiated by the peptide through its binding to LRP1. These effects are consistent with the effects of Angiopep-2 and prion-derived peptide P3, which modestly block LRP1 from binding fibrils but not monomers. These differential effects could be explored in the future as the basis for compounds that selectively block internalization of tau fibrils, or for compounds which promote cellular uptake to facilitate targeted degradation of extracellular tau. Recent work described SPYTACs, peptides with the ability to bind LRP1 and extracellular amyloid-β and mediate uptake and lysosomal degradation of amyloid-β.^19^ These unmodified peptides were brain-penetrant but had short half-lives. This work develops LRP1-binding peptides with higher potency and improved half-life and brain penetration compared to those used in SPYTACs, providing starting points for second-generation brain-targeted degraders.

## Author Contributions

JAK conceived the project. AOO and MKM designed and prepared peptides and conducted biochemical experiments, and CW conducted cell-based experiments. JAK and JNR supervised the research and assisted AOO, CW, and MKM with data analysis. All authors contributed to manuscript writing and editing.

## Acknowledgments

This work was funded by a Sanofi iAward (JAK), a research grant from Coins for Alzheimer’s Research Trust (JAK), R01 AG077672 (JNR), and a University of Massachusetts IALS Translational Fellowship (CW). We acknowledge a gift from Paul Slavik (JNR) and we thank the UMass Light Microscopy Core Facility (RRID:SCR_021148) for the use of the facility.

## Data availability

The data supporting the findings of this study are contained within and provided in the Supporting Information file.

## Methods

### Peptide Synthesis and Purification

The 9 initial peptides were synthesized by standard Fmoc solid-phase peptide synthesis on an automated Tribute peptide synthesizer or an automated Prelude peptide synthesizer both by Gyros Protein Technologies. Peptides were synthesized on Rink amide resin and were Fmoc deprotected in 20% piperidine in *N,N*-dimethylformamide (DMF). 5 equivalents of amino acid were used for coupling along with 5 equivalents of coupling reagent (HATU), 5 equivalents of the racemization suppression reagent (HOAt), and 10 equivalents of *N,N*-diisopropylethylamine (DIPEA). DMF and DCM washes were performed between each step. To couple biotin to L57, the N-terminus was deprotected in 20% piperidine in DMF for 7 min followed by 2-hour incubation in 5 equivalents of biotin-N-hydroxysuccinimideester (Millipore Sigma) and 10 equivalents of DIPEA in DMF. All peptides were globally deprotected and cleaved using a trifluoroacetic acid (TFA) cleavage cocktail (95: 2: 2:2 TFA:water:ethane 1,2-dithiol: triisopropylsilane) for 3 hours. Cleaved peptides were precipitated in cold diethyl ether, pelleted, and washed with additional cold diethyl ether. Peptides were then lyophilized and resuspended in water/acetonitrile (50: 50) for reverse phase HPLC purification on a preparative-scale C8 or C18 column using a gradient of 5–100 % acetonitrile (with 0.1% trifluoroacetic acid) over 20 min. Peptides were purified to at least 95% purity as determined by analytical HPLC. The following method was used to assess peptide purity - 3.5 mm, 4.6 x 100 mm Eclipse Plus C18 column at 1 mL/min, 5-100% acetonitrile gradient over 10 minutes. MALDI-TOF mass spectrometry was used to determine peptide mass in a matrix of 20 mg/mL α-cyano-4-hydroxycinnamic acid in water/acetonitrile (70: 30). Truncated and stapled versions of L57 were synthesized and purified by JPT Peptide Technologies. Following purification, peptides were again lyophilized and resuspended in Millipore water to make working stocks which were quantified based on their A280 using a Thermo Scientific Nanodrop 1000.

### Peptide Microarray

The peptide microarray was produced by JPT Peptide Technologies. The library of 479 peptides was synthesized and immobilized on microarray slides. One human protein (Recombinant Human LRP-1 Cluster IV Fc Chimera, R&D systems Catalog Number: 5395-L4B) was applied in three dilutions, ranging from 10 μg/ml to 0.1 μg/ml, and incubated for 1 hour at 30°C on microarray slides. Following sample incubation, a secondary fluorescently labeled anti-human IgG antibody at 1 μg/ml was added to the corresponding wells and allowed to react for 1 hour. A control incubation, applying only the detection antibody without any sample, was performed in parallel to assess false-positive binding to the peptides. After washing and drying, the slides were scanned using a high-resolution laser scanner at 635 nm to capture fluorescence intensity profiles. The images were subsequently analyzed to determine the mean pixel value for each peptide.

### AlphaLISA Inhibition

Recombinant Fc-LRP1-d4 (R&D systems cat# 5395-L4B), recombinant human tau monomers (StressMarq cat# SPR-479) and peptides were thawed on ice while recombinant human tau Preformed fibrils (StressMarq cat# SPR-480) were thawed on the benchtop. Fc-LRP1-d4 and tau were vortexed for 30 seconds, tau PFFs were sonicated for 5 minutes and pipetted up and down. Peptides were spun down at 4°C with maximum rpm before use. 6x working stock solutions of Fc-LRP1-d4 and peptides were prepared. Serial dilutions of peptides were prepared in assay buffer (0.5% Bovine serum albumin in 1x PBS) and incubated with Fc-LRP-d4 in a 384-well alpha plate (Revvity cat# 6005350). Before each incubation, the plate was covered with aluminum foil and spun down at 1200 rpm for 3 minutes. Incubations were performed by shaking on a benchtop shaker at room temperature for one hour. 5 μL of 6x working stock solution of tau was added, and plates were incubated for an additional hour. 5 μL tau monoclonal antibody (ThermoFisher cat# MN1000B) was added at 1:1000 dilution, and plates were incubated for 1 hour. AlphaLISA nanoparticles were vortexed and spun down in a benchtop microcentrifuge for 30 seconds. 6x working solutions of nanoparticles were prepared with assay buffer to a final concentration of 100 mg/mL, 5 μL was added to each well and the plate was incubated for 1 hour. For inhibition assays with tau monomers, the final concentrations were 0.25 μg/mL (3.3 nM) Fc-LRP1-d4 and 0.5 μg/mL (10.9 nM) tau monomers. For inhibition assays with tau preformed fibrils, the final concentrations were 1 μg/mL (13.0 nM) Fc-LRP1-d4 and 0.25 μg/mL (5.5 nM) tau pre-formed fibrils. For all inhibition assays, the final concentrations in the AlphaLISA were 0.1 μg/mL anti-tau antibody, 100 mg/mL donor nanoparticle, and 100 mg/mL acceptor nanoparticle. The plate was excited using a 680 nm laser and the Alpha signal was read at 615 nm on a TECAN Spark plate reader. Experiments were performed with 3 technical replicates, and each experiment was repeated in 3 independent trials. replicates, and each experiment was repeated in 3 independent trials.

For inhibition assays with tau monomers, protein-A coated donor beads (Revvity cat #AS102D) and streptavidin coated acceptor beads (Revvity cat # AL125C) were used. For inhibition assays with tau preformed fibrils, streptavidin coated donor beads (Revvity cat # 6760002S) and protein-A coated acceptor beads (Revvity cat #AL101M) were used.

### Biolayer Interferometry

BLI assay was performed on an Octet K2 System (Forté Bio). Biotinylated peptides were diluted to 50 nM in assay buffer (PBS pH 7.4, 0.05% Tween-20, 1 mM EDTA, 1 mg/mL BSA) at a final volume of 200 μL in a flat, black 96-well polypropylene plate (Greiner Bio-One). Biotinylated peptide was loaded onto streptavidin-coated tips, tips were washed, and then association to Fc-LRP1-d4 was measured for 200 s. Serial dilutions of protein were diluted in assay buffer to a final volume of 200 mL. The range of protein concentrations was optimized empirically based on strength of binding events. Following association of the protein with the immobilized peptide, dissociation of the protein was measured for an additional 200 s. Assays were run at 30 °C with shaking at 1000 rpm. A reference well measuring buffer association to the immobilized peptide was subtracted from the data. Responses were aligned to the average of the baseline step, and inter-step correction was applied to correct for jumps in responses between steps. Octet Data Analysis HT 10.0 software (FortéBio) was used to generate curve fits, using a 1:1 global fitting model for combined association and disassociation for each peptide: protein pair with Rmax unlinked. Protein concentrations where the residual of the curve fit was less than 10% of the maximal response were included in kinetics analysis. At least 3 concentrations were used to determine global kon, koff, and Kd for the peptide-protein interaction. All peptides were tested in at least three independent replicates and average K_d_, k_on_, and k_off_ values and standard errors were calculated.

### Cell culture and maintenance

HeLa cells for lysate stability assays and H4 neuroglioma cells used for tau uptake assays were grown in Dulbecco’s Modified Eagle Medium (DMEM) supplemented with 10% fetal bovine serum (FBS) and 1% penicillin/streptomycin. All cell lines were grown at 37 °C with 5% CO_2_ and passaged every 2–3 days around 70% confluency.

To produce iPSC-derived neurons (iPSNs), we utilized CRISPRi to knockdown endogenous LRP1 (confirmed by qPCR) and expressed a mini LRP1 receptor with only the 4th ligand binding domain in WTC-iPSCs carrying a doxycycline-inducible Neurogenin2 (Ngn2) transgene.^6^ The modified iPSCs were then differentiated into neurons following a previously published protocol.^47^ Briefly, iPSCs were pre-differentiated for 3 days on Matrigel coated plates with Knockout DMEM/F12, NEAA (1X), N2 supplement (1X), 10ng/ml NT-3, 10ng/ml BDNF, 1μg/ml mouse laminin and 2 μg/mL doxycycline. Three days later, cells were released with Accutase and seeded on IBIDI imaging dishes coated with 0.1 mg/mL dendritic polyglycerol amine (dPGA) and 0.1 mg/mL poly-L-lysine (PLL) with DMEM/F12 (0.5X), Neurobasal A (0.5X), NEAA (1X), GlutaMax (0.5X), N2 supplement (1X), B27-VA Supplement (0.5X), 10ng/ml NT-3, 10ng/ml BDNF, 1μg/ml mouse laminin and 2 μg/mL doxycycline. Media was fully replaced on day 3 with the same media without doxycycline. iNeurons were assayed between days 7 and 9.

### Lysate stability assay

HeLa cells (1 million cells per lysate) were trypsinized, washed in PBS, spun down, and resuspended in 100 μL lysis buffer (50 mM Tris, 250 mM NaCl, 0.5 % IGEPAL CA-630 detergent, pH 8.0) per lysate. Cells in lysis buffer were incubated on ice for 15 min. Lysates were centrifuged for 10 min at 4 °C and 21,000 g, and the clarified lysate was collected. Peptides were added to the lysate at a final concentration of 100 μM and were incubated at 37 °C. Aliquots of 10 μL were taken at each time point and quenched in 40 μL of ice-cold methanol. Samples were spun down for 10 min at 21,000 g prior to analysis by reversed-phase analytical HPLC on a C18 column. Chromatogram peaks at 214 nm were integrated to quantify the amount of peptide remaining at each time point. Peak areas for each time point were normalized to the zero-hour time point to determine percentage of peptide remaining. Data presented is the average of three independent replicates performed with different lysates on different days.

### Tau uptake assays

H4 neuroglioma cells were plated in tissue culture-treated 96-well plates at a density of 5×10^4^ cells/well and incubated overnight. The next day culture medium was removed, cells were washed with PBS, and pre-warmed media (45 μL) was added to each well. Alexa Fluor 647–labeled tau (tau-647) was added to each well at a final concentration of 6nM, and peptides at indicated concentrations were added concurrently (to bring total well concentration to 50 μL). Plates were gently mixed and incubated for either 1h or 8h at 37°C. Following incubation, the media was aspirated and cells were detached using 100μL of 25% trypsin in PBS for 4 min at 37 °C. Trypsinization was quenched by addition of 100μL of 25% FBS in PBS containing propidium iodide (2.5ug/ml) for live/dead discrimination. Cells were analyzed by flow cytometry. Samples that had >90% viability as measured by propidium iodide positivity (Figure S11) were further quantified for tau uptake, with any propidium iodide positive cell excluded from downstream analysis. Tau uptake was quantified based on Alexa Fluor 647 fluorescence intensity in viable cells. Cells incubated in the absence of tau-647 served as negative controls for gating and background fluorescence determination.

Tau uptake in iPSC-derived neurons was measured after incubation with 30 nM pHrodo-labeled tau (tau-pHrodo) alone or in combination with 5 µM RAP, 200 µM L57 or 200 µM ST5 peptide in iNeuron differentiation medium for 8 h at 37°C with 5% CO_2_. Hoechst nuclear stain (1 µg/ml) was added prior to imaging. Live-cell fluorescence images were acquired using a Nikon Crest spinning disk confocal with a 20x objective. Tau uptake was quantified by measuring the mean Tau-pHrodo fluorescence intensity per cell using the Nikon GA3 software. Cells treated with Tau-pHrodo alone served as positive controls.

### Circular Dichroism Spectroscopy

Peptide concentrations for all circular dichroism (CD) spectroscopy measurements were calculated using A280 measurements on a Nanodrop-1000. CD spectra were acquired using a Jasco J-1500 CD spectrometer at a concentration of 100 μM in 10 mM KF (pH = 7.4) in a 0.1 cm pathlength cell.

### Mouse Plasma and Brain concentration measurements

Mouse dosing, sample extraction, and analysis were performed by Charles River Laboratories. Three mice per group (each group mixed male/female) were injected intravenously via tail vein with 20 mg/kg L57 or ST5. Plasma and brain samples were collected at 5, 15, and 30 minutes, brain samples were homogenized, and cellular matter was precipitated in cold methanol and 0.12% trifluoroacetic acid. Supernatants were analyzed using LC-MS. Pure peptide standards were used to set up a calibration curve and buserelin was used as an internal standard.

