## supporting methods and data for "Stapled Peptides that Bind LRP1 and Block Tau Uptake"

*Email: joshua.kritzer@tufts.edu


#### Table of Contents


Materials and Methods ... 2

Peptide characterization, inhibition, and binding data ... 5

Data from biophysical and cell-based assays ... 35

References ... 40

### Materials and Methods

**Peptide Synthesis.** The 9 starting peptides were synthesized by standard Fmoc solid-phase peptide synthesis on an automated Tribute peptide synthesizer or an automated Prelude peptide synthesizer, both by Gyros Protein Technologies. Peptides were synthesized on Rink amide resin and were Fmoc deprotected in 20% piperidine in *N,N*-dimethylformamide (DMF). 5 equivalents of amino acid were used for coupling along with 5 equivalents of coupling reagent (HATU), 5 equivalents of the racemization suppression reagent (HOAt), and 10 equivalents of *N,N*-diisopropylethylamine (DIPEA). DMF and DCM washes were performed between each step. To couple biotin to L57, the N-terminus was deprotected in 20% piperidine in DMF for 7 min followed by 2 h incubation in 5 equivalents of biotin-N-hydroxysuccinimideester (Millipore Sigma) and 10 equivalents of DIPEA in DMF. All peptides were globally deprotected and cleaved using a trifluoroacetic acid (TFA) cleavage cocktail (95: 2: 2:2 TFA:water:ethane 1,2-dithiol: triisopropylsilane) for 3 h. Cleaved peptides were precipitated in cold diethyl ether, pelleted, and washed with additional cold diethyl ether. Peptides were then lyophilized and resuspended in water/acetonitrile (50: 50) for reverse phase HPLC purification on a preparative-scale C8 or C18 column using a gradient of 5–100 % acetonitrile (with 0.1% trifluoroacetic acid) over 20 min. Peptides were purified to at least 95% purity as determined by analytical HPLC. The following method was used to assess peptide purity - 3.5 μm, 4.6 x 100 mm Eclipse Plus C18 column at 1 mL/min, 5-100% acetonitrile gradient over 10 minutes. MALDI-TOF mass spectrometry was used to determine peptide mass in a matrix of 20 mg/mL α-cyano-4- hydroxycinnamic acid in water/acetonitrile (70: 30). Following purification, peptides were again lyophilized and resuspended in Millipore water to make working stocks which were quantified based on their A280 using a Thermo Scientific Nanodrop 1000. Truncated and stapled versions of L57 were synthesized and purified by JPT Peptide Technologies.

**Peptide Microarray.** The peptide microarray was produced by JPT Peptide Technologies. The library of 479 peptides was synthesized and immobilized on microarray slides. One human protein (Recombinant Human LRP-1 Cluster IV Fc Chimera, R&D systems Catalog Number: 5395-L4B) was applied in three dilutions, ranging from 10 μg/mL to 0.1 μg/mL, and incubated for 1 hour at 30°C on microarray slides. Following sample incubation, a fluorescently labeled anti-human IgG antibody at 1 μg/mL was added to the corresponding wells and allowed to react for 1 hour. A control incubation, applying only the detection antibody without any sample, was performed in parallel to assess false-positive binding to the peptides. After washing and drying, the slides were scanned using a high-resolution laser scanner at 635 nm to capture fluorescence intensity profiles. The images were subsequently analyzed to determine the mean pixel value for each array feature.

**AlphaLISA inhibition assay.** Recombinant Fc-LRP1-d4 (R&D systems cat# 5395-L4B), recombinant human tau monomers (StressMarq cat# SPR-479) and peptides were thawed on ice while recombinant human tau pre-formed fibrils (PFFs, StressMarq cat# SPR-480) were thawed on the benchtop. Fc-LRP1-d4 and tau were vortexed for 30 seconds, tau PFFs were sonicated for 5 minutes and pipetted up and down. Peptides were spun down at 4°C with maximum rpm before use. 6x working stock solutions of Fc-LRP1-d4 and peptides were prepared. Serial dilutions of peptides were prepared in assay buffer (0.5% Bovine serum albumin in 1x PBS) and incubated with Fc-LRP-d4 in a 384-well alpha plate (Revvity cat# 6005350). Before each incubation, the plate was covered with aluminum foil and spun down at 1200 rpm for 3 minutes. Incubations were performed by shaking on a benchtop shaker for one hour. 5 µL of 6x working stock solution of tau was added, and plates were incubated for an additional hour. 5 µL tau monoclonal antibody (thermofisher cat# MN1000B) was added at 1:1000 dilution, and plates were incubated for 1 hour. AlphaLISA nanoparticles were vortexed and spun down in a benchtop microcentrifuge for 30 seconds. 6x working solutions of nanoparticles were prepared with assay buffer to a final concentration of 100 µg/mL, 5 µL was added to each well and the plate was incubated for 1 hour. The alpha signal of the plate was read at 615 nm on a TECAN plate reader. Experiments were performed with 3 technical replicates, and each experiment was repeated in 3 independent trials.

For inhibition assays with tau monomers, protein A-coated donor beads (Revvity cat #AS102D) and streptavidin-coated acceptor beads (Revvity cat # AL125C) were used. For inhibition assays with tau preformed fibrils, streptavidin-coated donor beads (Revvity cat # 6760002S) and protein A-coated acceptor beads (Revvity cat #AL101M) were used.

**Fluorescence polarization (FP).** FP assays measuring direct binding of fluorescein-labeled peptides to recombinant MBP-LRP1-d4, and competition assays examining the effects of inhibitor peptides on the binding of dye-labeled L57 to MBP-LRP1-d4, were performed as described.[1]

**Biolayer interferometry (BLI).** BLI was performed on an Octet K2 System (Forté Bio). Biotinylated peptides were diluted to 100 nM in assay buffer (PBS pH 7.4, 0.05% Tween-20, 1 mM EDTA, 1 mg/mL BSA) at a final volume of 200 µL in a flat, black 96-well polypropylene plate (Greiner Bio-One). Biotinylated peptide was loaded onto streptavidin-coated tips, tips were washed, and then association to Fc-LRP1-d4 was measured for 200 s. Serial dilutions of protein were diluted in assay buffer to a final volume of 200 µL. The range of protein concentrations was optimized empirically based on strength of binding events. Following association of the protein with the immobilized peptide, dissociation of the protein was measured for an additional 200 s. Assays were run at 30 °C with shaking at 1000 rpm. A reference well measuring buffer association to the immobilized peptide was subtracted from the data. Responses were aligned to the average of the baseline step, and inter-step correction was applied to correct for jumps in responses between steps. Octet Data Analysis HT 10.0 software (FortéBio) was used to generate curve fits, using a 1 : 1 global fitting model for combined association and disassociation for each peptide : protein pair with Rmax unlinked. Protein concentrations where the residual of the curve fit was less than 10% of the maximal response were included in kinetics analysis. At least 3 concentrations were used to determine global $k_{on}$, $k_{off}$, and $K_d$ for the peptide-protein interaction. Assay was done in three independent replicates and average $K_d$, $k_{on}$, and $k_{off}$ values and standard errors were calculated.

**Cell culture and maintenance.** HeLa cells for lysate stability assays were grown in DMEM supplemented with 10% fetal bovine serum (FBS) and 1% penicillin/streptomycin. All HeLa cell lines were grown at 37 °C with 5% CO2 and passaged every 2 to 3 days, at roughly 70% confluency. H4 cells were cultured and prepared for assays as described.[1]

**Lysate stability assay.** HeLa cells (1 million cells per lysate) were trypsinized, washed in PBS, spun down, and resuspended in 100 µL lysis buffer (50 mM Tris, 250 mM NaCl, 0.5 % IGEPAL CA-630 detergent, pH 8.0) per lysate. Cells in lysis buffer were incubated on ice for 15 min. Lysates were centrifuged for 10 min at 4 °C and 21,000 g, and the clarified lysate was collected. Peptides were added to the lysate at a final concentration of 100 µM and were incubated at 37 °C. Aliquots of 10 µL were taken at each time point and quenched in 40 µL of ice-cold methanol. Samples were spun down for 10 min at 21,000 g prior to analysis by reversed-phase analytical HPLC on a C18 column. Chromatogram peaks at 214 nm were integrated to quantify the amount of peptide remaining at each time point. Peak areas for each time point were normalized to the zero-hour time point to determine percentage of peptide remaining. Data presented are the average of three independent replicates performed with different lysates on different days.

**Circular Dichroism Spectroscopy.** Peptide concentrations for all circular dichroism (CD) spectroscopy measurements were calculated using A280 measurements on a Nanodrop-1000. CD spectra were acquired using a Jasco J-1500 CD spectrometer at a concentration of 100 µM in 10 mM KF (pH = 7.4) in a 0.1 cm pathlength cell.

### Peptide characterization, inhibition, and binding data

**Figure S1.** Representative AlphaLISA cross-titration data to detect association of recombinant, Fc-fused LRP1 domain 4 (Fc-LRP1-d4) and tau monomers**.** Both curves show the same data with different proteins plotted on the x-axis.

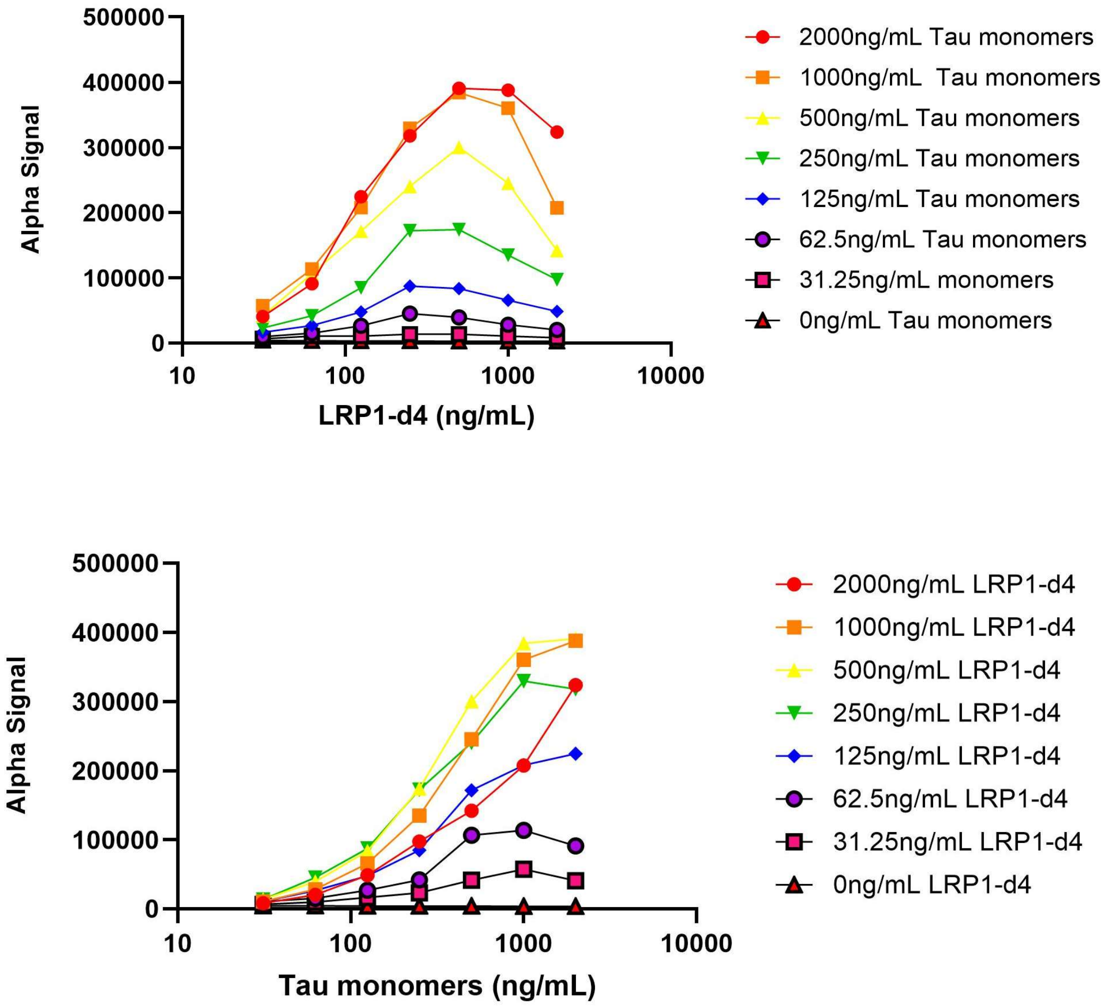

**Figure S2.** Representative AlphaLISA cross-titration data to detect association of recombinant, Fc-fused LRP1 domain 4 (Fc-LRP1-d4) and tau fibrils**.** Both curves show the same data with different proteins plotted on the x-axis**.**

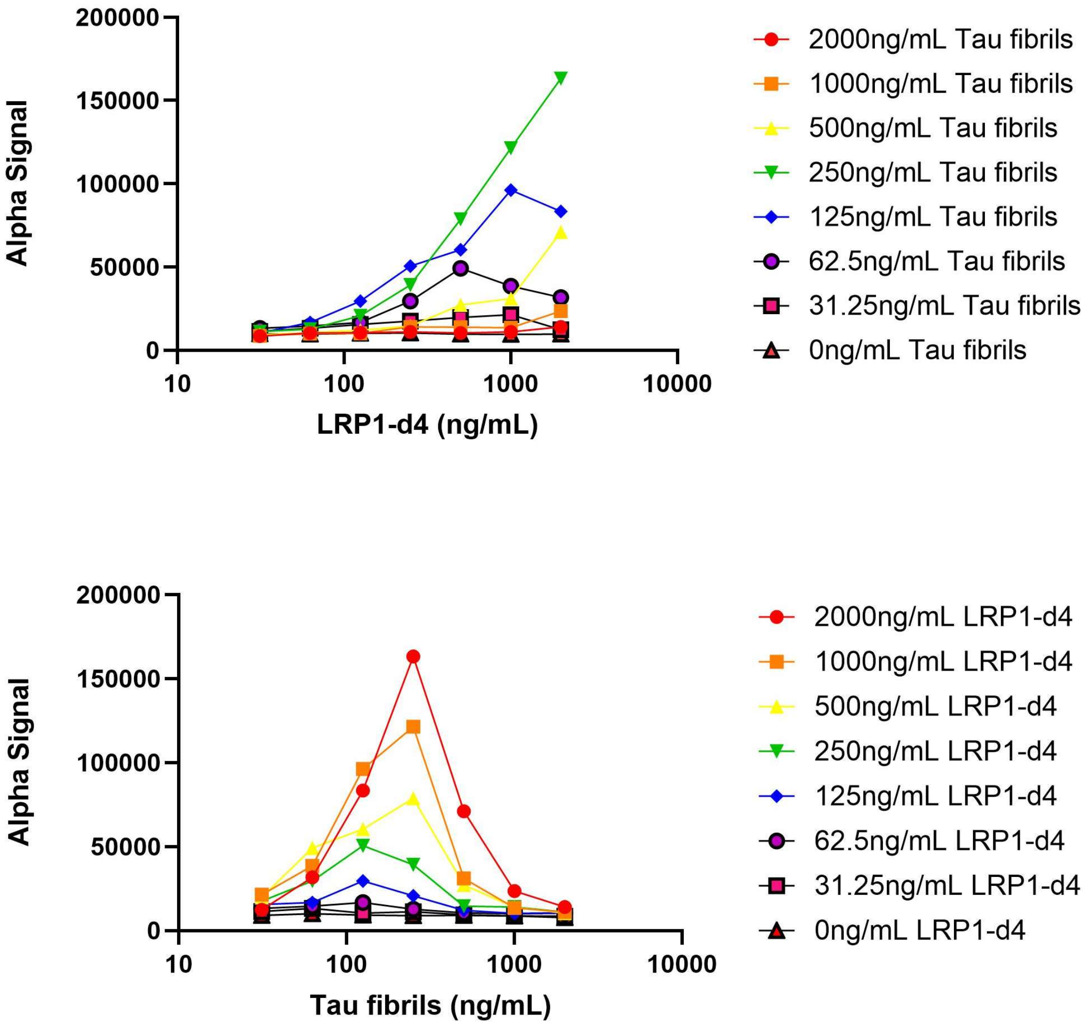

**Table S1. Expected and observed masses of peptides used in AlphaLISA and biolayer interferometry assays.** $R_8$ and $S_5$ denote the non-canonical amino acids (R)-2-(7-octenyl)alanine and (S)-2-(4-pentenyl)alanine respectively. Ƞ denotes norleucine. W on the apoE peptide was added for visualization by UV-vis spectrophotometry. All peptides have a C-terminal amide. Bio-L57 was tagged with biotin on the N-terminus spaced by two β-alanine residues. Flu-L57 was tagged with 5,6-carboxyfluorescein on the N-terminus spaced by two β-alanine residues.

| Name | Sequence | Expected Mass [M+H] | Observed Mass [M+H] |
| --- | --- | --- | --- |
| L57 | TWPKHFDKHTFYSILKLGKH | 2482.3 | 2485.4 |
| bio-L57 | biotin-TWPKHFDKHTFYSILKLGKH | 2850.4 | 2851.68 |
| flu-L57 | flu-TWPKHFDKHTFYSILKLGKH | 2982.5 | 2983.3 |
| M1 | TFYGGRPKRNNFLRGIR | 2051.1 | 2047.1 |
| Angiopep-2 | TFFYGGSRGKRNNFKTEEY | 2300.1 | 2299.5 |
| Rap12 | EAKIEKHNHYQK | 1523.7 | 1522.7 |
| St-Rap12 | $R_8$AKIEKH$S_5$HYQK | 1571.9 | 1571.2 |
| Peptide 2 | SGRGKȠLLFSGRRLWRFDVKAQ | 2589.4 | 2585.7 |
| P3 | QWNKPSKPKTNȠKH | 1704.9 | 1706.1 |
| KS487 | TPCTYȠKYLAEȠC | 1515.7 | 1517.4 |
| $apoE_{(130-149)}$ | TEELRVRLASHLRKLRKRLLW | 2671.6 | 2668.1 |
| L57 triple-mut | TWPKHFDKHTFYAILALGAH | 2422.8 | 2423.0 |
| ST1 | $R_8$HFDKHT$S_5$YSILKLGKH | 2157.2 | 2156.3 |
| ST2 | KHF$R_8$KHTFYS$S_5$LKLGKH | 2204.2 | 2207.4 |
| ST3 | KHFD$R_8$HTFYSI$S_5$KLGKH | 2191.2 | 2195.5 |
| ST4 | KHFDKH$R_8$FYSILK$S_5$GKH | 2218.2 | 2222.6 |
| ST5 | KHFDKHT$R_8$YSILKL$S_5$KH | 2228.3 | 2232.0 |
| bio-ST5 | biotin-KHFDKHT$R_8$YSILKL$S_5$KH | 2554.4 | 2555.2 |
| ST6 | KHFDKHTFY$R_8$ILKLGK$S_5$ | 2208.3 | 2208.2 |
| L57 truncated | FYSILKLGKH | 1246.7 | 1246.4 |
| ST7 | FY$R_8$ILKLGK$S_5$ | 1314.9 | 1315.9 |

**Figure S3. HPLC Chromatograms of linear peptides.** X-axis is retention time in minutes, and Y-axis is absorbance at 214 nm.

L57

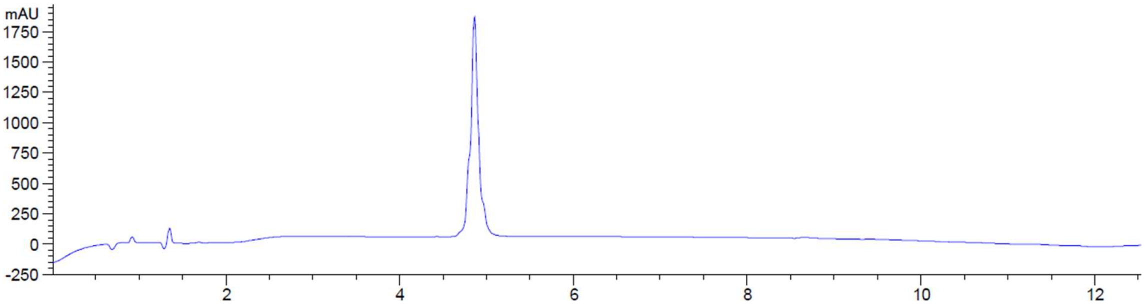


biotinylated L57

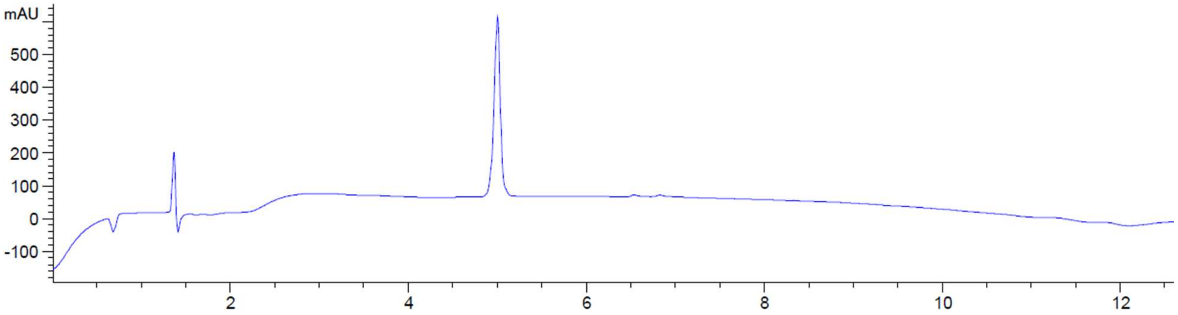


M1

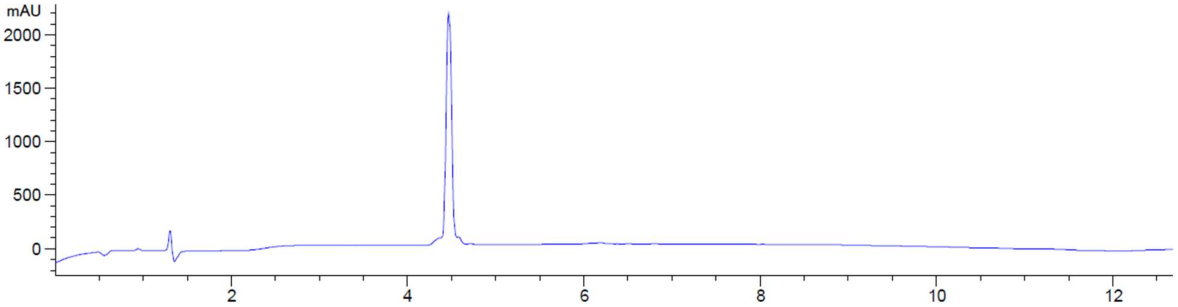


Angiopep-2

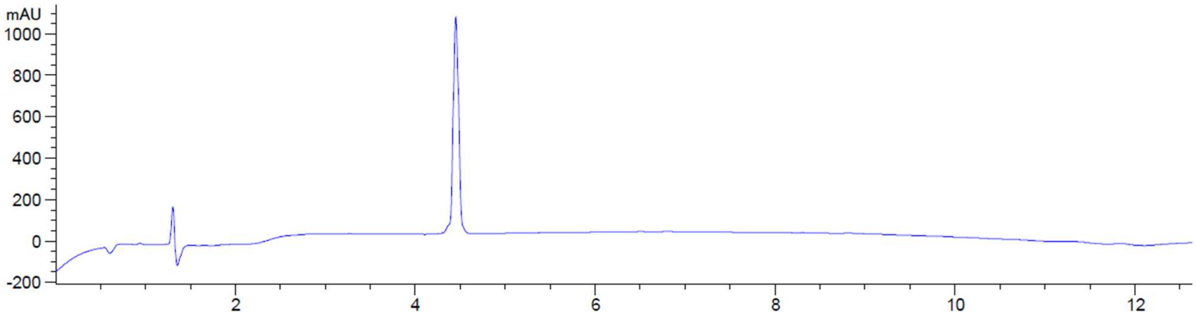

Rap12

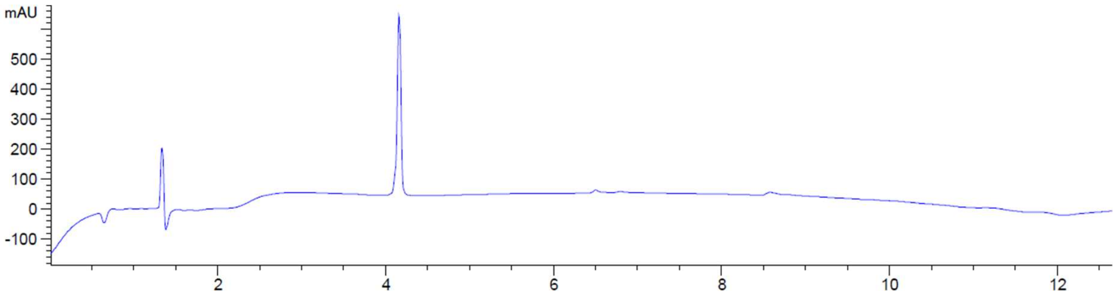


st-Rap12

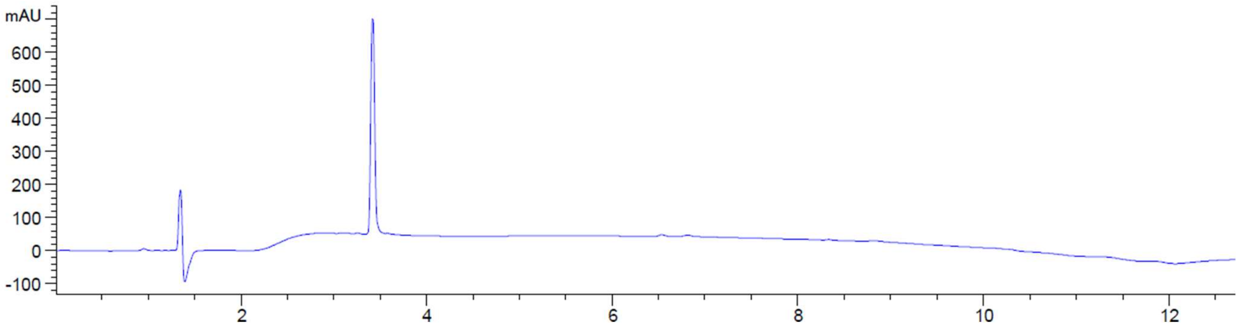


Peptide 2

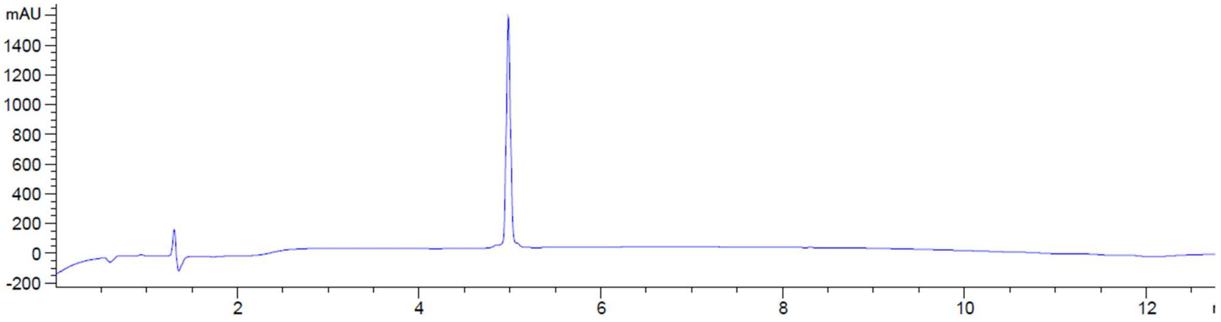


P3

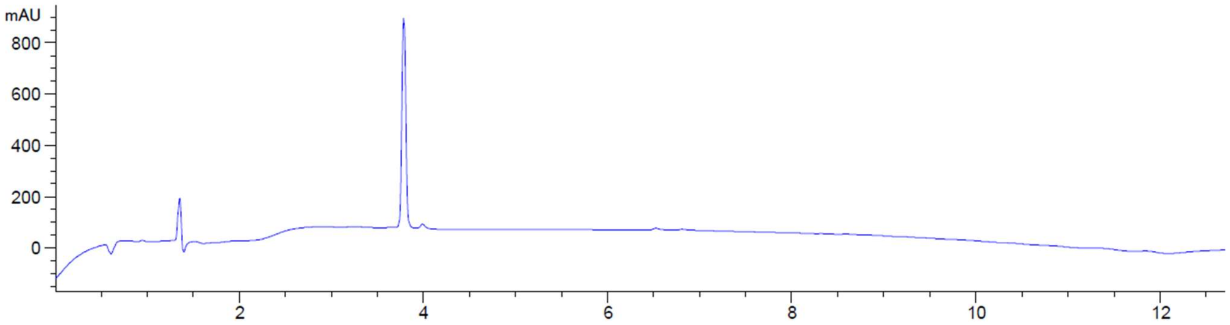

KS-487

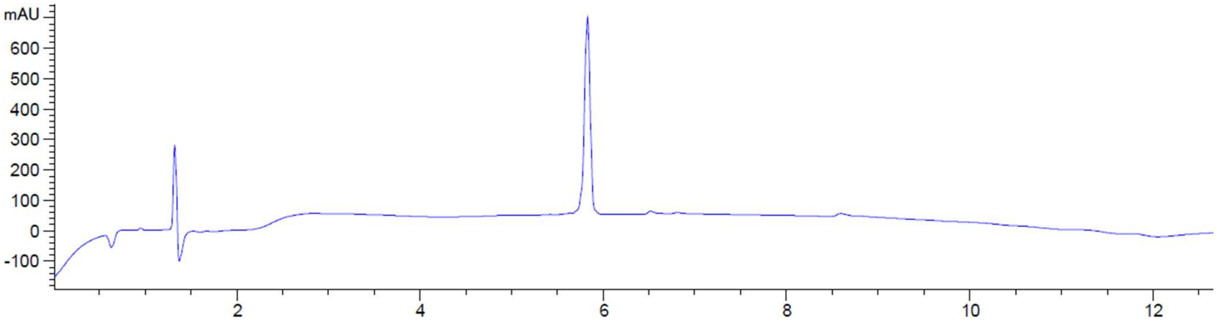


$apoE_{(130-149)}$

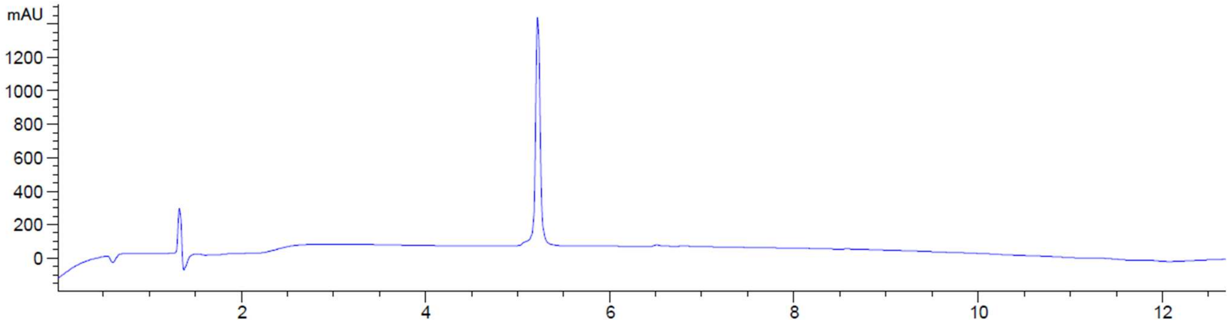


L57 Truncated

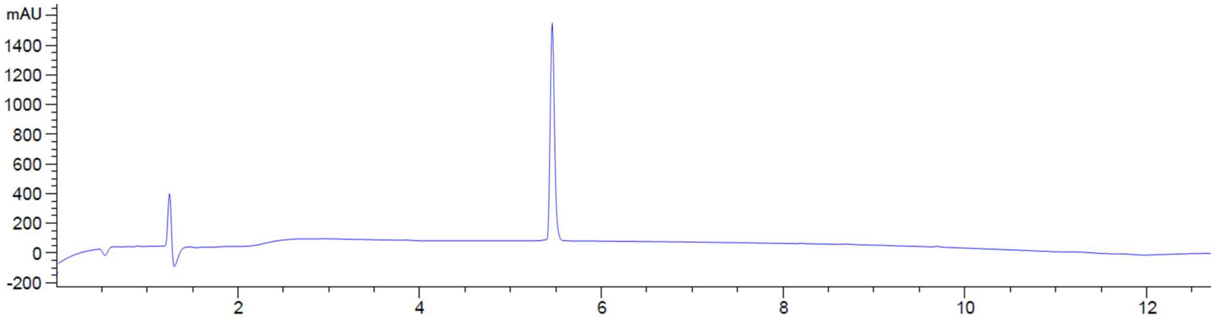


L57 Triple-mut

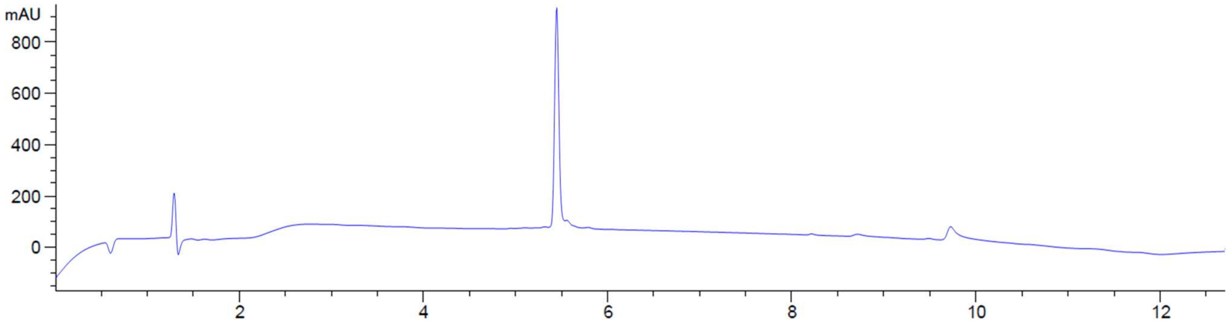

#### Flu-L57

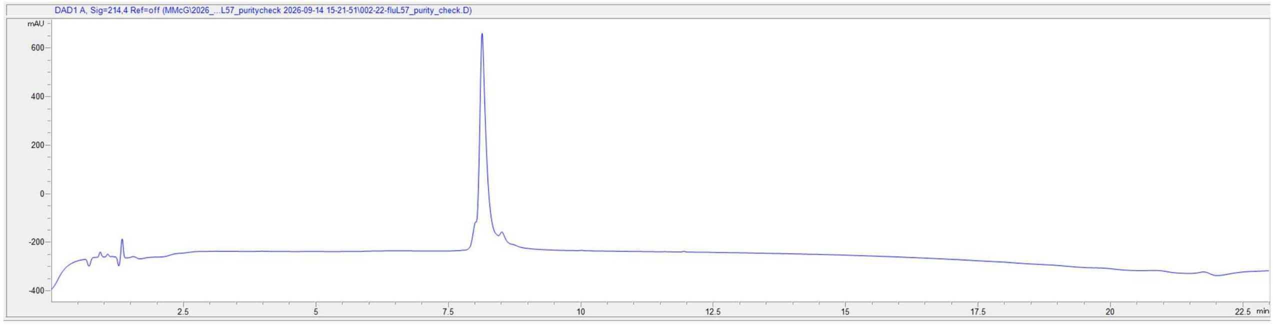


#### bio-ST5

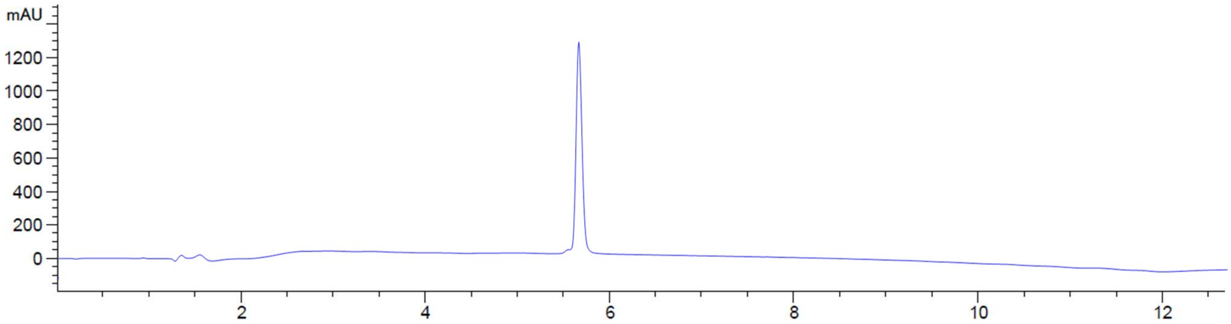

**Figure S4. HPLC Chromatograms of stapled peptides.** X-axis is retention time in minutes, and Y-axis is absorbance at 214 nm.

ST1

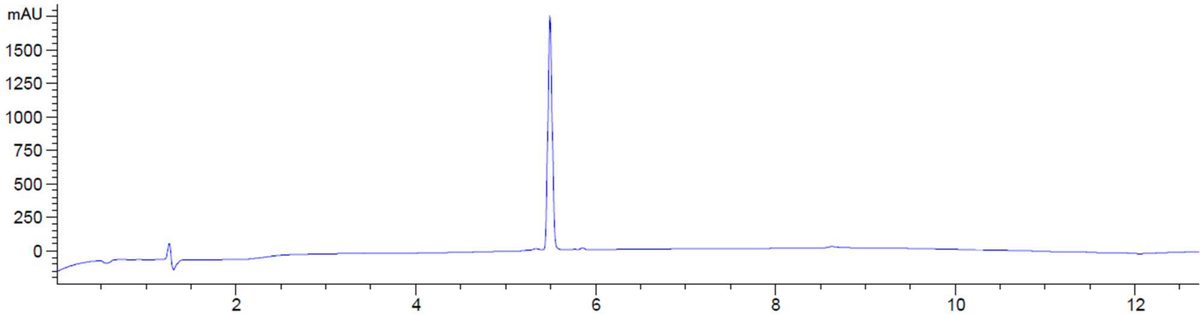


ST1.1

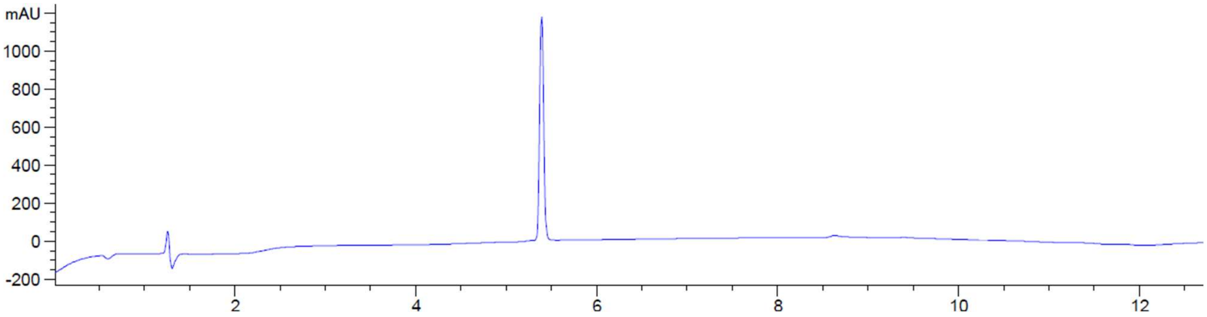


ST2

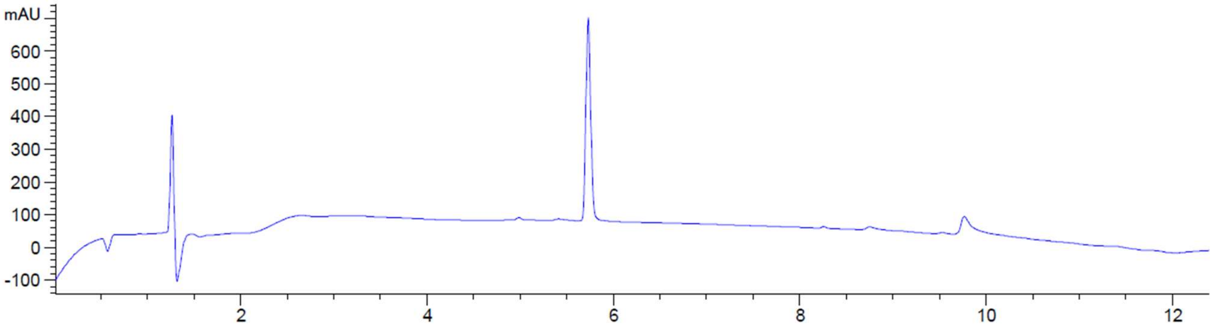


ST2.1

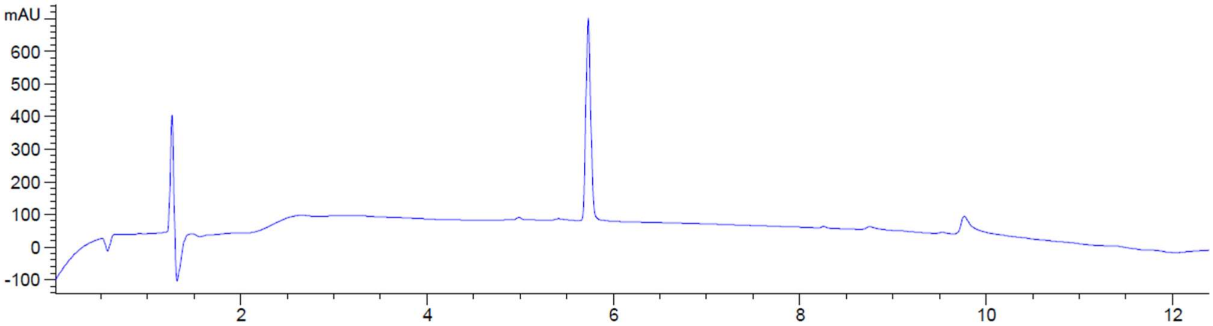

ST3

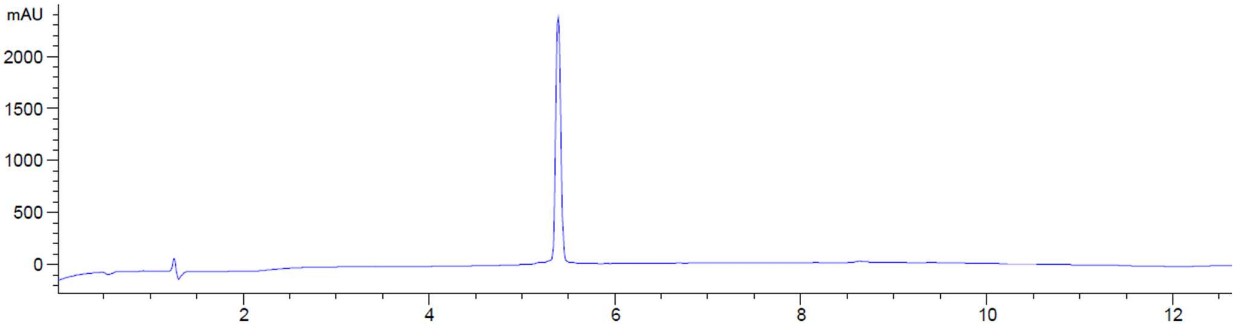


ST3.1

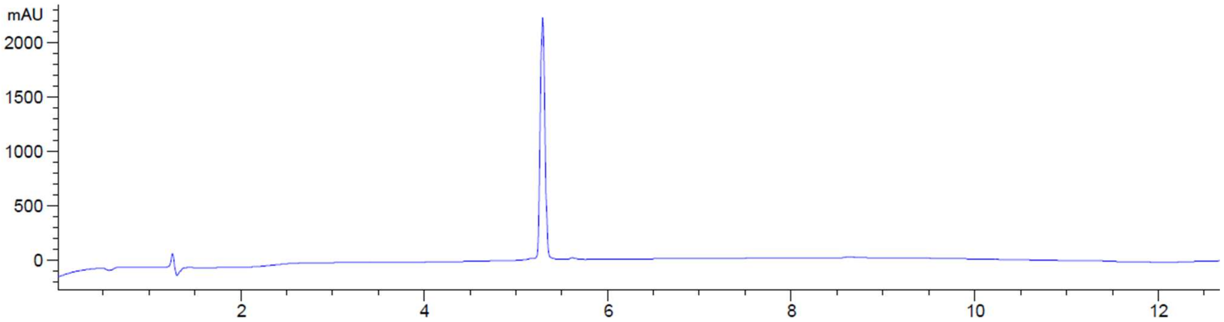


ST4

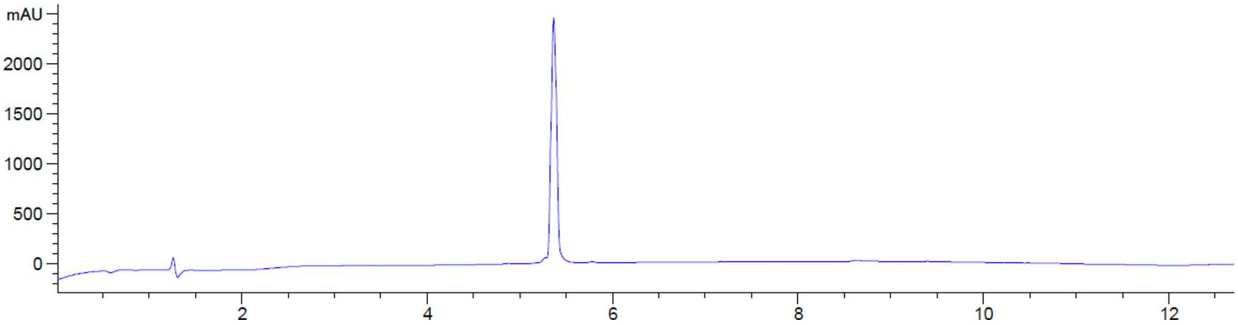


ST4.1

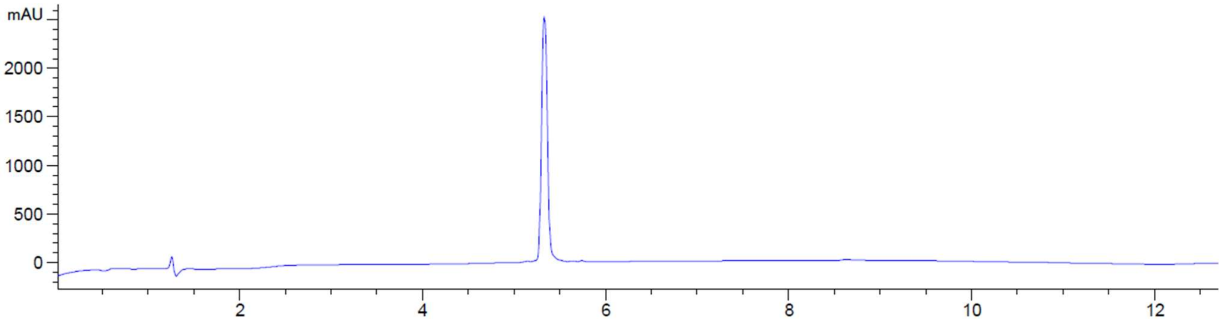

ST5

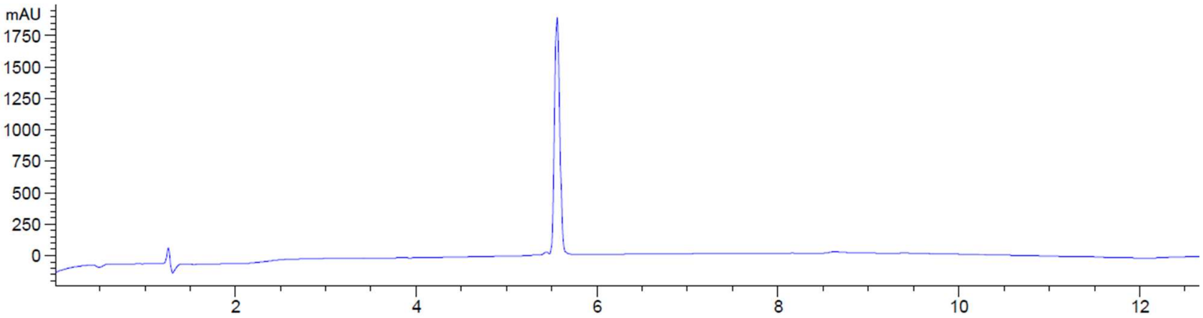


ST6

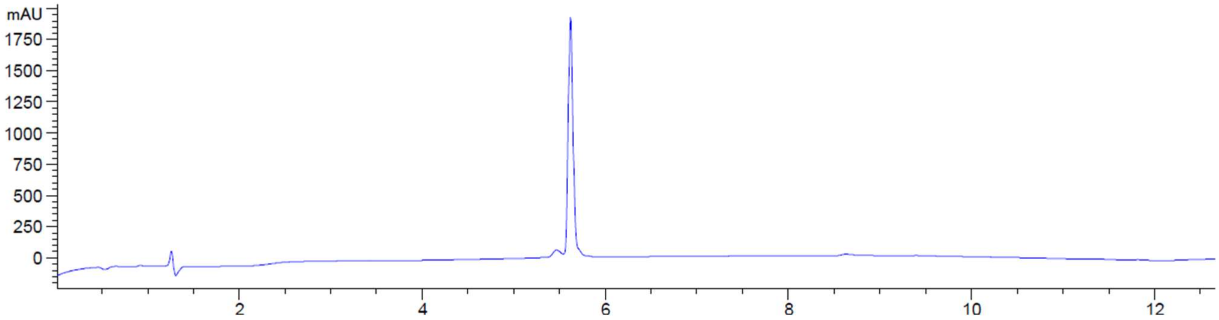


ST6.1

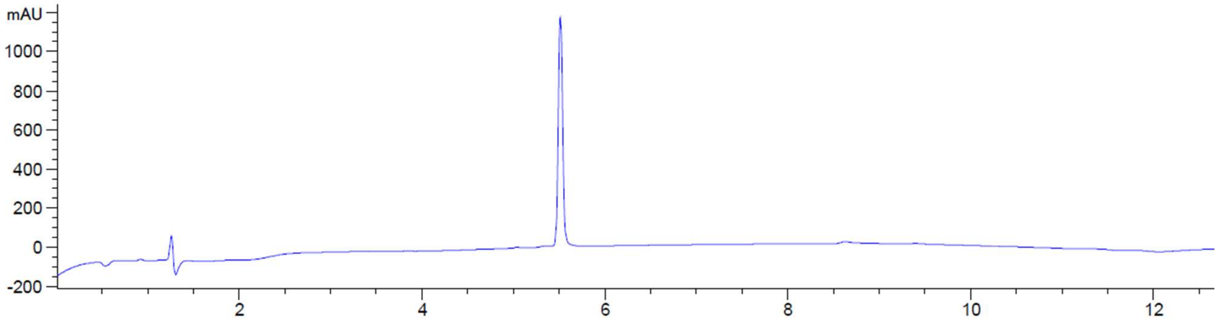


ST7.1

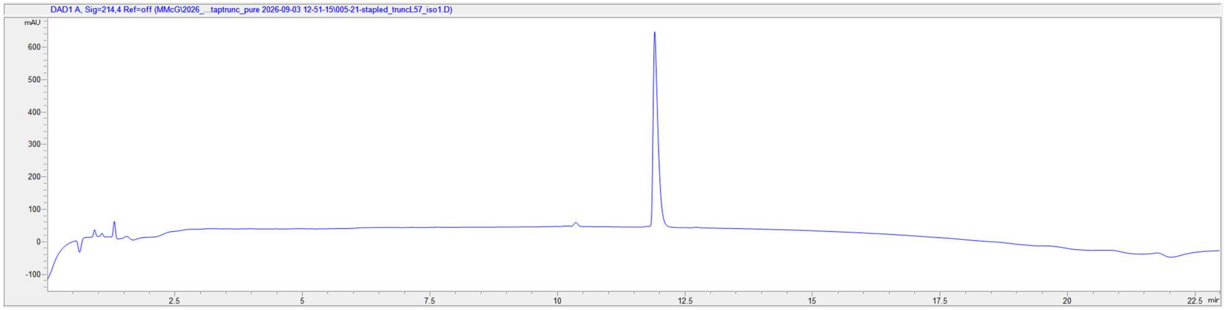

# ST7

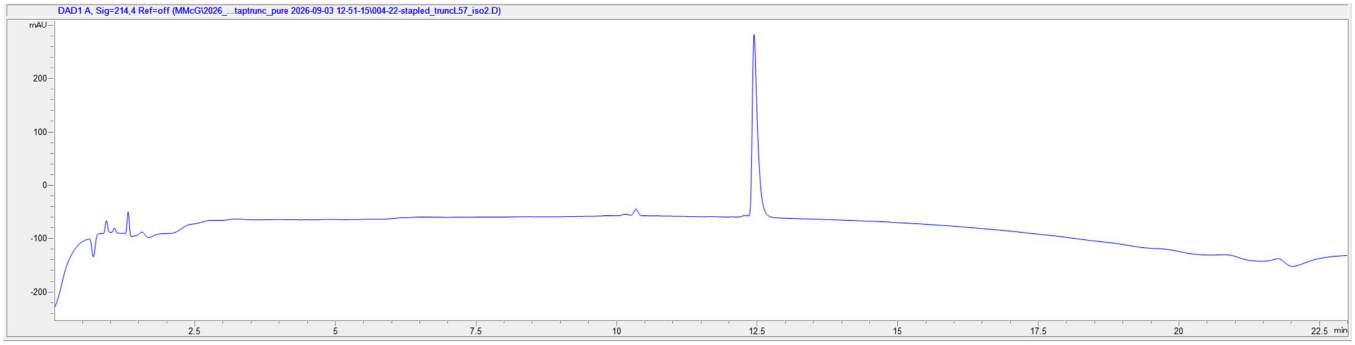

DAD1 A, Sig=214,4 Ref=off (MMcG\2026_...taptrunc_pure 2026-09-03 12-51-15\004-22-stapled_truncL57_iso2.D)
mAU
200
100
0
-100
-200
2.5
5
7.5
10
12.5
15
17.5
20
22.5
min

**Figure S5. AlphaLISA data and curve fits for linear peptides.** Three independent trials are shown.

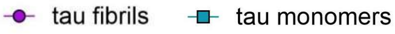


L57

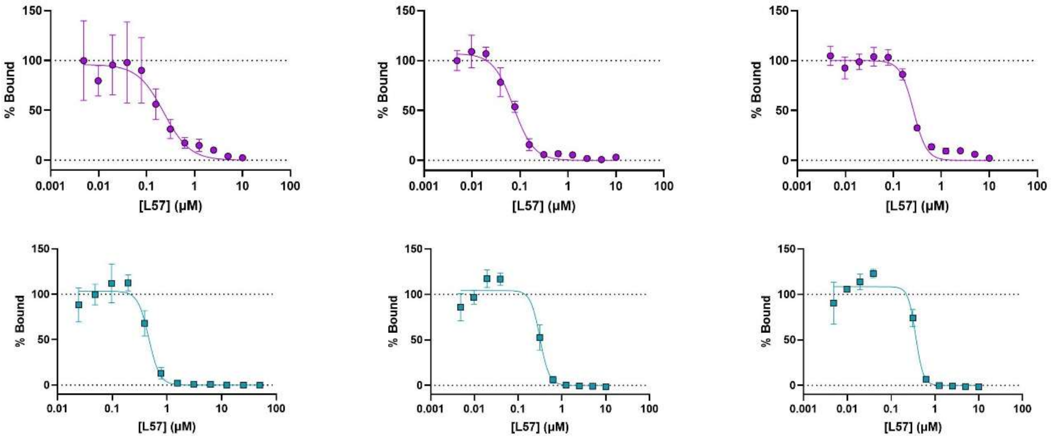


Rap12

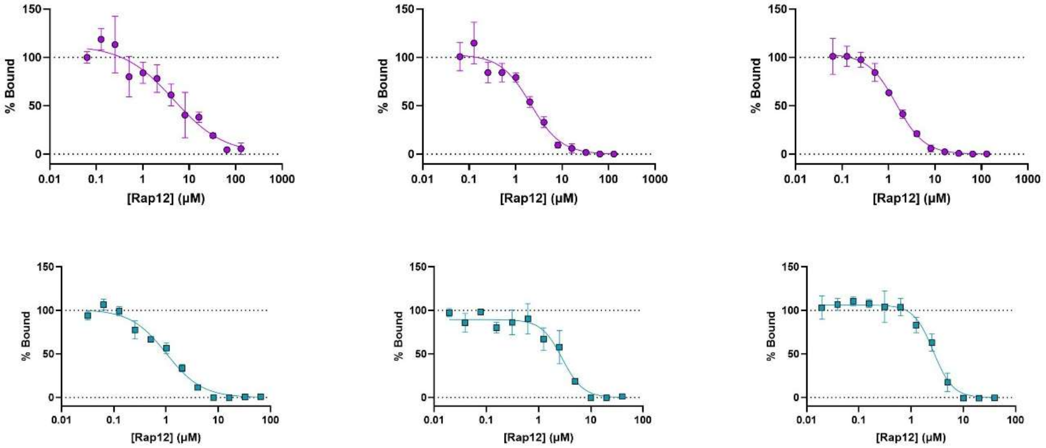

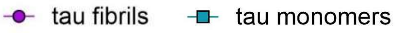


#### st-Rap12

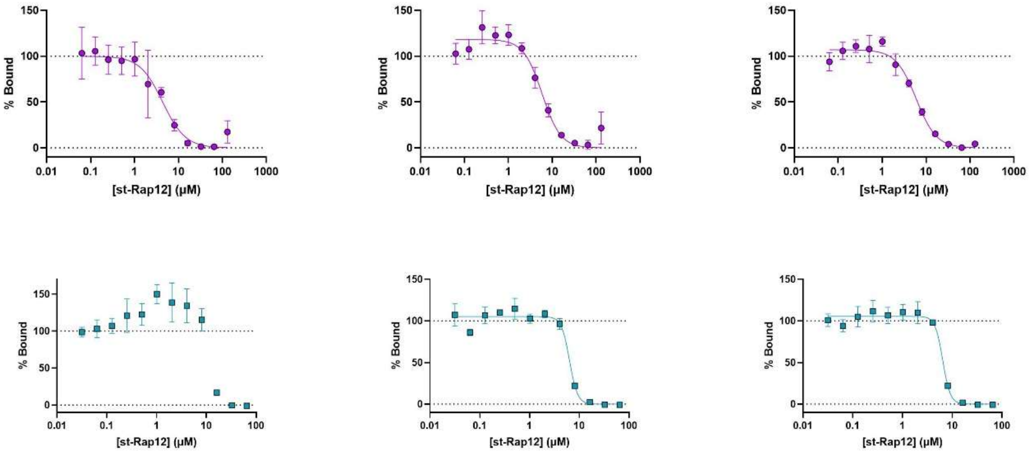


#### apoE

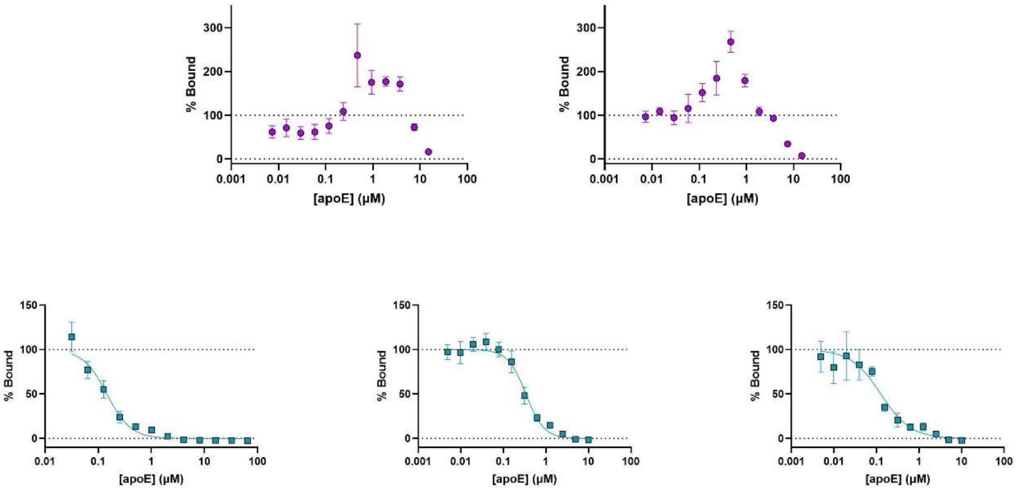

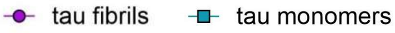


#### Peptide 2

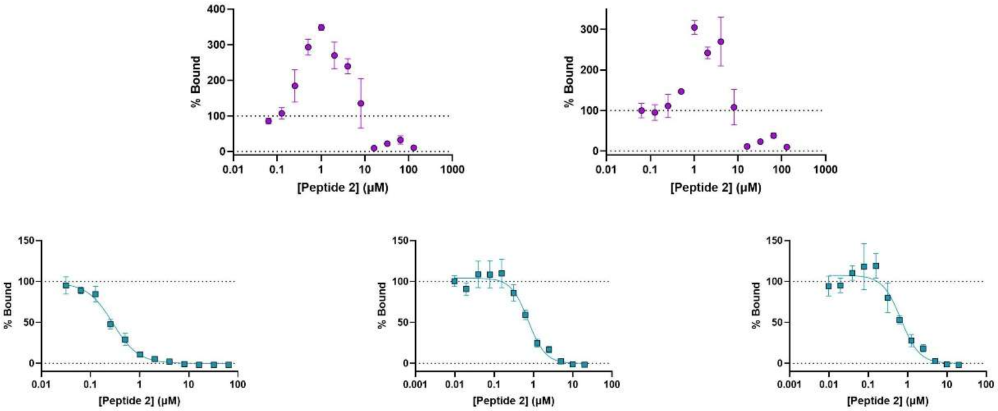


#### Angiopep-2

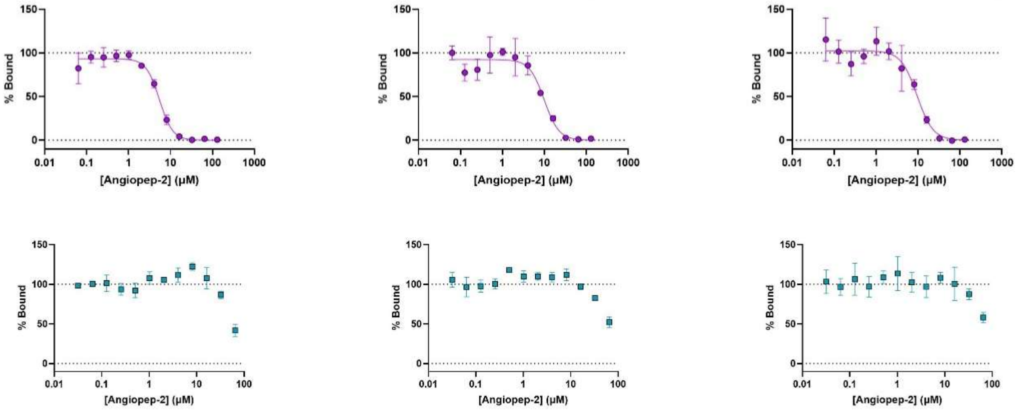

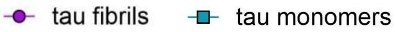

tau fibrils
tau monomers


## M1

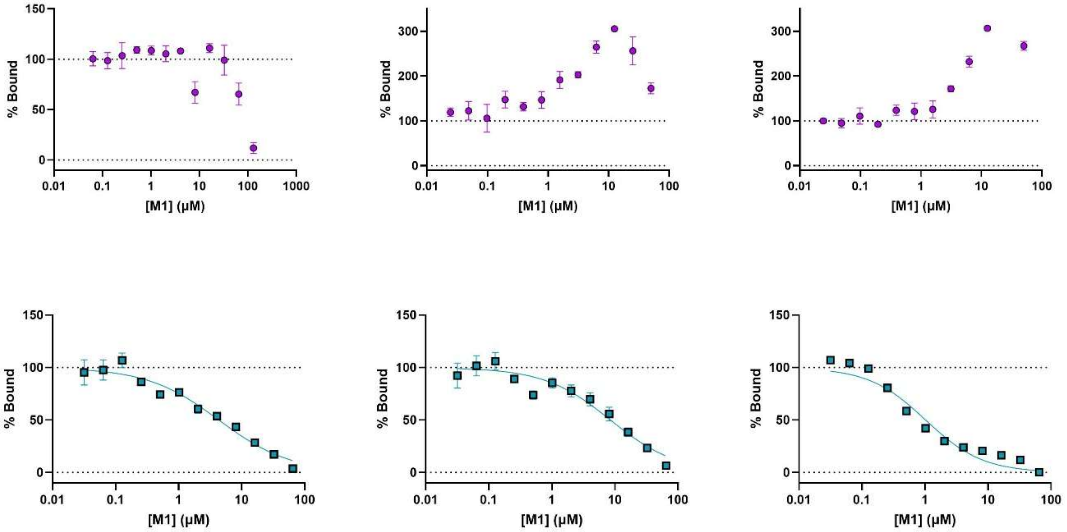

% Bound
150
100
50
0
0.01 0.1 1 10 100 1000
[M1] (µM)
% Bound
300
200
100
0
0.01 0.1 1 10 100
[M1] (µM)
% Bound
300
200
100
0
0.01 0.1 1 10 100
[M1] (µM)
% Bound
150
100
50
0
0.01 0.1 1 10 100
[M1] (µM)
% Bound
150
100
50
0
0.01 0.1 1 10 100
[M1] (µM)
% Bound
150
100
50
0
0.01 0.1 1 10 100
[M1] (µM)


## P3

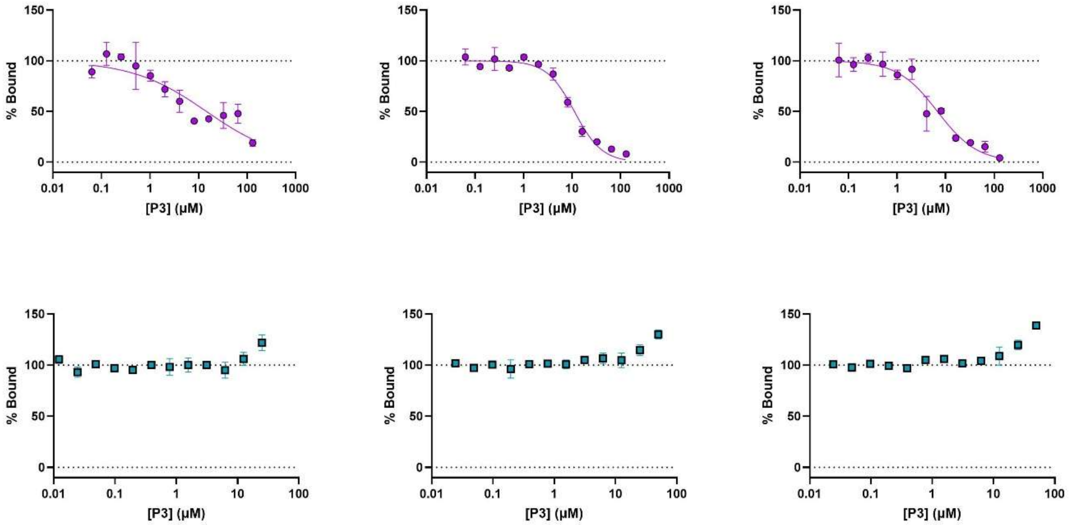

% Bound
150
100
50
0
0.01 0.1 1 10 100 1000
[P3] (µM)
% Bound
150
100
50
0
0.01 0.1 1 10 100 1000
[P3] (µM)
% Bound
150
100
50
0
0.01 0.1 1 10 100 1000
[P3] (µM)
% Bound
150
100
50
0
0.01 0.1 1 10 100
[P3] (µM)
% Bound
150
100
50
0
0.01 0.1 1 10 100
[P3] (µM)
% Bound
150
100
50
0
0.01 0.1 1 10 100
[P3] (µM)

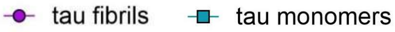


## KS487

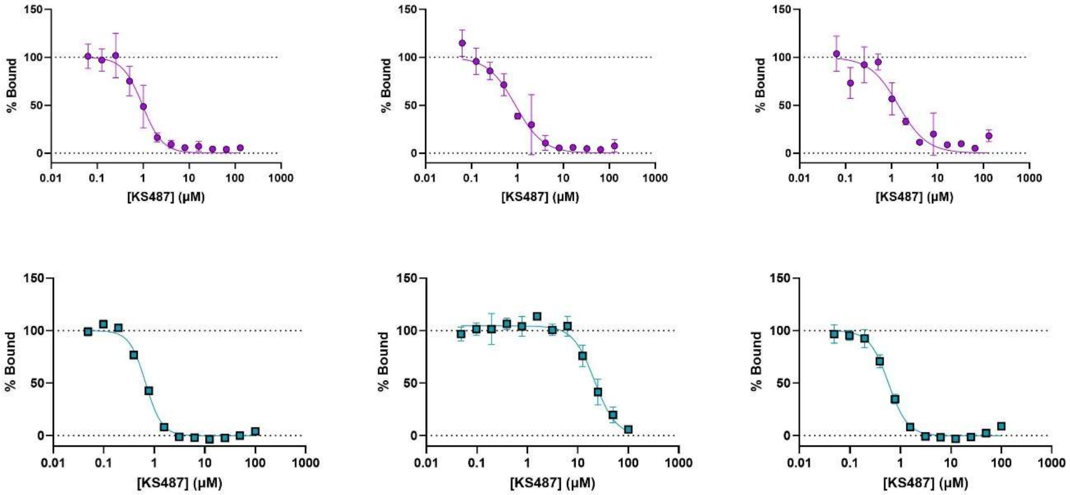


#### L57 triple-mutant

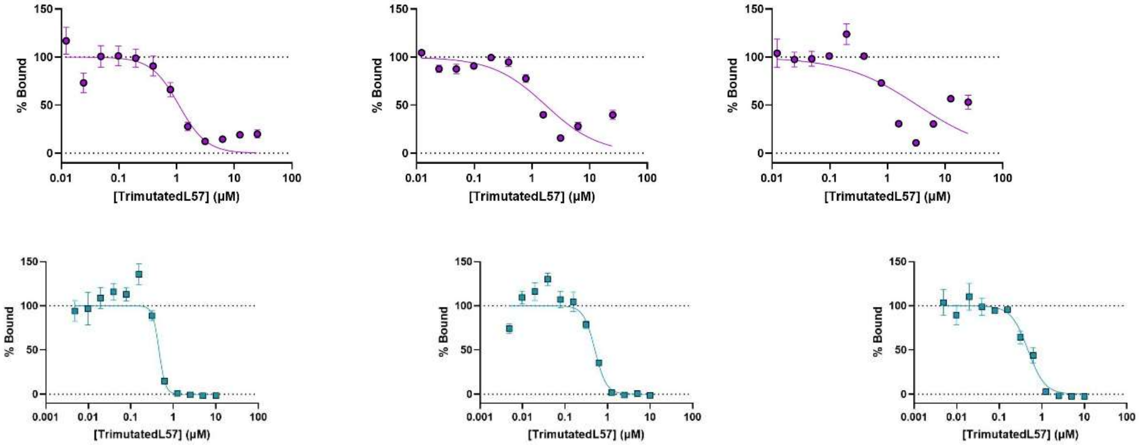

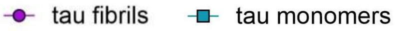


#### L57 Truncated

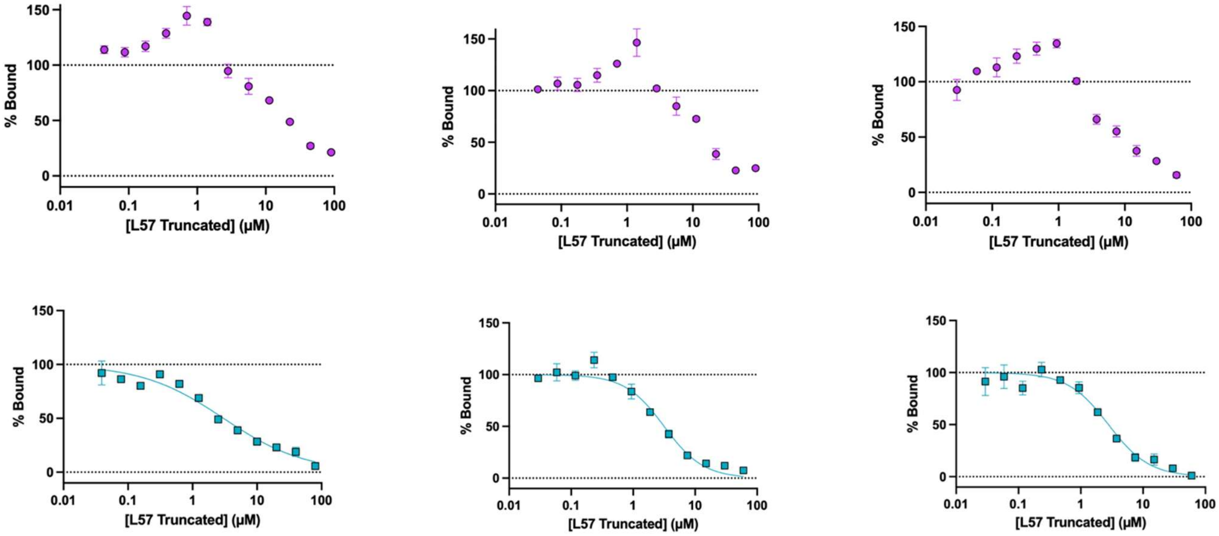

**Figure S6. Additional binding assay data.** a. Biolayer interferometry data show only non-specific interactions between biotinylated L57 immobilized on the sensor chip and pre-formed tau fibrils applied in solution. b. Fluorescence polarization data show no binding between fluorescein-labelled L57 and recombinant monomeric tau. c. Biolayer interferometry data show binding between biotinylated stapled peptide ST5 and Fc-LRP1-d4. Raw data are shown in blue and curve fits are shown in red. Global curve fitting indicated a $K_d$ value of 250 ± 25 nM.

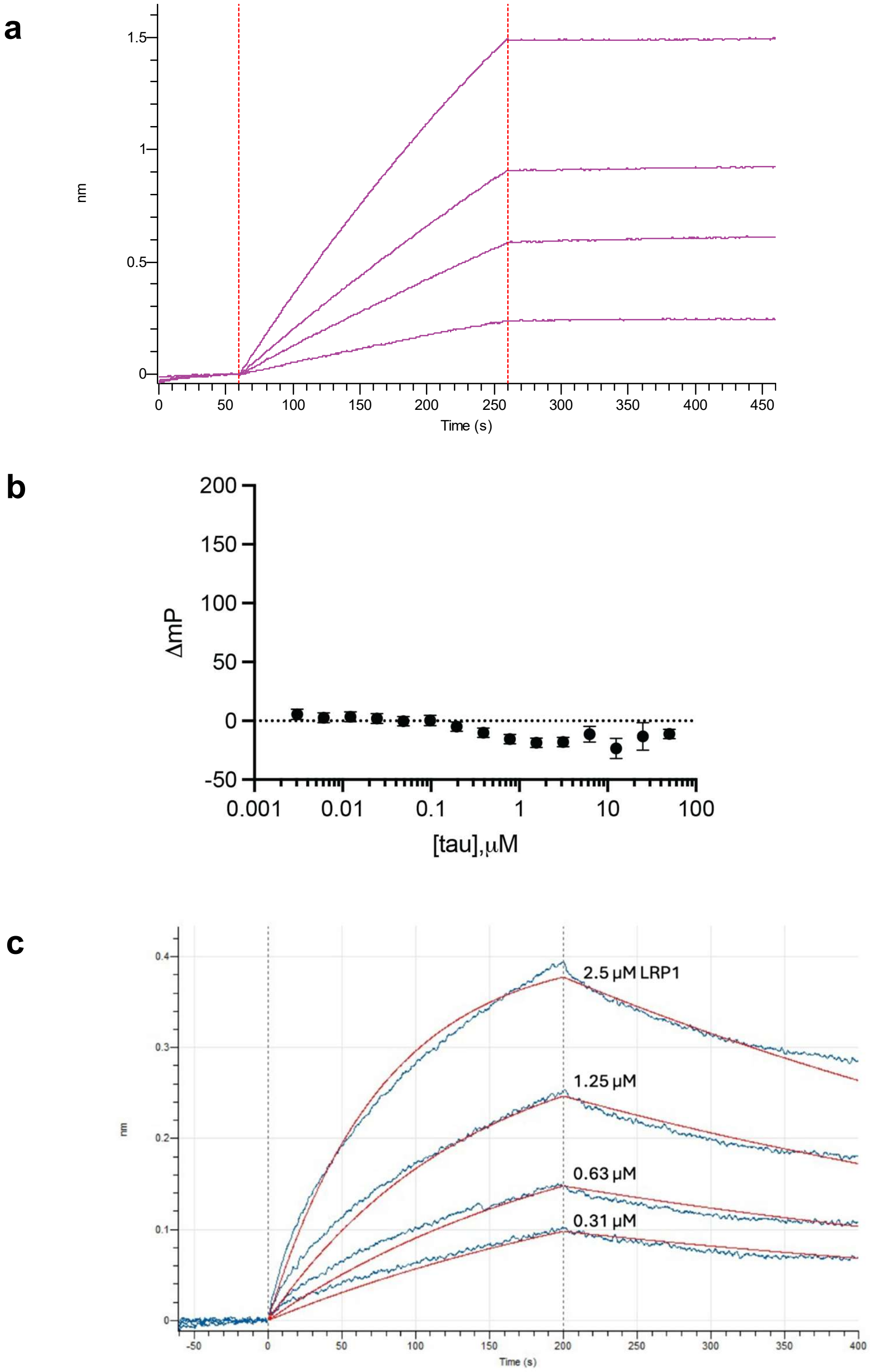

**Table S2. Raw data from peptide microarray.** Peptide sequences comprise a full substitution scan of every position with every natural amino acid except Cys and Met (peptides 1-360) and substitution scans of every position with aminoisobutyric acid (`a`, peptides 361-380), D-alanine (`r`, peptides 381-400), beta-alanine (`n`, peptides 401-420), *tert*-butylglycine (`d`, peptides 421-440), and the N-methyl amino acid with side chain corresponding to that position of L57 (`*`, peptides 441-449).

| Index | Sequence | Control (no LRP1) | LRP-1-d4 0.1 μg/mL | Index | Sequence | Control (no LRP1) | LRP-1-d4 0.1 μg/mL |
|---|---|---|---|---|---|---|---|
| 1 | AWPKHFDKHTFYSILKLGKH | 664 | 53007 | 242 | TWPKHFDKHTFYSKLKLGKH | 306 | 64575 |
| 2 | DWPKHFDKHTFYSILKLGKH | 654 | 31396 | 243 | TWPKHFDKHTFYSLLKLGKH | 1110 | 64212 |
| 3 | EWPKHFDKHTFYSILKLGKH | 651 | 25775 | 244 | TWPKHFDKHTFYSNLKLGKH | 380 | 64876 |
| 4 | FWPKHFDKHTFYSILKLGKH | 894 | 63105 | 245 | TWPKHFDKHTFYSPLKLGKH | 396 | 65405 |
| 5 | GWPKHFDKHTFYSILKLGKH | 690 | 55062 | 246 | TWPKHFDKHTFYSQLKLGKH | 389 | 57702 |
| 6 | HWPKHFDKHTFYSILKLGKH | 598 | 59635 | 247 | TWPKHFDKHTFYSRLKLGKH | 451 | 65176 |
| 7 | IWPKHFDKHTFYSILKLGKH | 814 | 63781 | 248 | TWPKHFDKHTFYSSLKLGKH | 529 | 64041 |
| 8 | KWPKHFDKHTFYSILKLGKH | 689 | 65180 | 249 | TWPKHFDKHTFYSTLKLGKH | 519 | 65091 |
| 9 | LWPKHFDKHTFYSILKLGKH | 947 | 63804 | 250 | TWPKHFDKHTFYSVLKLGKH | 856 | 64802 |
| 10 | NWPKHFDKHTFYSILKLGKH | 813 | 58224 | 251 | TWPKHFDKHTFYSWLKLGKH | 797 | 64080 |
| 11 | PWPKHFDKHTFYSILKLGKH | 686 | 61400 | 252 | TWPKHFDKHTFYSYLKLGKH | 593 | 65274 |
| 12 | QWPKHFDKHTFYSILKLGKH | 753 | 63240 | 253 | TWPKHFDKHTFYSIAKLGKH | 660 | 63368 |
| 13 | RWPKHFDKHTFYSILKLGKH | 710 | 65143 | 254 | TWPKHFDKHTFYSIDKLGKH | 152 | 1735 |
| 14 | SWPKHFDKHTFYSILKLGKH | 698 | 58412 | 255 | TWPKHFDKHTFYSIEKLGKH | 254 | 11167 |
| 15 | TWPKHFDKHTFYSILKLGKH | 710 | 62165 | 256 | TWPKHFDKHTFYSIFKLGKH | 967 | 63297 |
| 16 | VWPKHFDKHTFYSILKLGKH | 879 | 62851 | 257 | TWPKHFDKHTFYSIGKLGKH | 405 | 65535 |
| 17 | WWPKHFDKHTFYSILKLGKH | 1125 | 63269 | 258 | TWPKHFDKHTFYSIHKLGKH | 223 | 56915 |
| 18 | YWPKHFDKHTFYSILKLGKH | 1005 | 63358 | 259 | TWPKHFDKHTFYSIIKLGKH | 422 | 28938 |
| 19 | TAPKHFDKHTFYSILKLGKH | 792 | 44263 | 260 | TWPKHFDKHTFYSIKKLGKH | 273 | 64936 |
| 20 | TDPKHFDKHTFYSILKLGKH | 535 | 20716 | 261 | TWPKHFDKHTFYSILKLGKH | 745 | 59470 |
| 21 | TEPKHFDKHTFYSILKLGKH | 483 | 20664 | 262 | TWPKHFDKHTFYSINKLGKH | 288 | 63443 |
| 22 | TFPKHFDKHTFYSILKLGKH | 493 | 64729 | 263 | TWPKHFDKHTFYSIPKLGKH | 239 | 61274 |
| 23 | TGPKHFDKHTFYSILKLGKH | 395 | 47305 | 264 | TWPKHFDKHTFYSIQKLGKH | 338 | 64254 |
| 24 | THPKHFDKHTFYSILKLGKH | 421 | 46578 | 265 | TWPKHFDKHTFYSIRKLGKH | 317 | 63720 |
| 25 | TIPKHFDKHTFYSILKLGKH | 662 | 53963 | 266 | TWPKHFDKHTFYSISKLGKH | 485 | 63001 |
| 26 | TKPKHFDKHTFYSILKLGKH | 541 | 61079 | 267 | TWPKHFDKHTFYSITKLGKH | 394 | 63721 |
| 27 | TLPKHFDKHTFYSILKLGKH | 669 | 59080 | 268 | TWPKHFDKHTFYSIVKLGKH | 453 | 59474 |
| 28 | TNPKHFDKHTFYSILKLGKH | 719 | 59748 | 269 | TWPKHFDKHTFYSIWKLGKH | 767 | 65304 |
| 29 | TPPKHFDKHTFYSILKLGKH | 638 | 56508 | 270 | TWPKHFDKHTFYSIYKLGKH | 1033 | 63991 |
| 30 | TQPKHFDKHTFYSILKLGKH | 652 | 44833 | 271 | TWPKHFDKHTFYSILALGKH | 502 | 1547 |
| 31 | TRPKHFDKHTFYSILKLGKH | 696 | 64271 | 272 | TWPKHFDKHTFYSILDLGKH | 412 | 388 |
| 32 | TSPKHFDKHTFYSILKLGKH | 613 | 52722 | 273 | TWPKHFDKHTFYSILELGKH | 410 | 622 |
| 33 | TTPKHFDKHTFYSILKLGKH | 681 | 39393 | 274 | TWPKHFDKHTFYSILFLGKH | 569 | 1500 |
| 34 | TVPKHFDKHTFYSILKLGKH | 581 | 61682 | 275 | TWPKHFDKHTFYSILGLGKH | 956 | 6979 |
| 35 | TWPKHFDKHTFYSILKLGKH | 646 | 62276 | 276 | TWPKHFDKHTFYSILHLGKH | 487 | 3650 |
| 36 | TYPKHFDKHTFYSILKLGKH | 705 | 52682 | 277 | TWPKHFDKHTFYSILILGKH | 274 | 357 |
| 37 | TWAKHFDKHTFYSILKLGKH | 727 | 64724 | 278 | TWPKHFDKHTFYSILKLGKH | 597 | 63182 |
| 38 | TWDKHFDKHTFYSILKLGKH | 702 | 31208 | 279 | TWPKHFDKHTFYSILLLGKH | 490 | 1018 |
| 39 | TWEKHFDKHTFYSILKLGKH | 736 | 29602 | 280 | TWPKHFDKHTFYSILNLGKH | 390 | 54304 |
| 40 | TWFKHFDKHTFYSILKLGKH | 1222 | 57262 | 281 | TWPKHFDKHTFYSILPLGKH | 462 | 47697 |
| 41 | TWGKHFDKHTFYSILKLGKH | 813 | 63845 | 282 | TWPKHFDKHTFYSILQLGKH | 844 | 18559 |
| 42 | TWHKHFDKHTFYSILKLGKH | 862 | 60773 | 283 | TWPKHFDKHTFYSILRLGKH | 1985 | 55756 |
| 43 | TWIKHFDKHTFYSILKLGKH | 1008 | 63014 | 284 | TWPKHFDKHTFYSILSLGKH | 851 | 12701 |
| 44 | TWKKHFDKHTFYSILKLGKH | 471 | 63952 | 285 | TWPKHFDKHTFYSILTLGKH | 979 | 7104 |
| 45 | TWLKHFDKHTFYSILKLGKH | 557 | 65437 | 286 | TWPKHFDKHTFYSILVLGKH | 615 | 1271 |
| 46 | TWNKHFDKHTFYSILKLGKH | 442 | 63807 | 287 | TWPKHFDKHTFYSILWLGKH | 759 | 2254 |
| 47 | TWPKHFDKHTFYSILKLGKH | 431 | 47658 | 288 | TWPKHFDKHTFYSILYLGKH | 470 | 1038 |
| 48 | TWQKHFDKHTFYSILKLGKH | 720 | 59880 | 289 | TWPKHFDKHTFYSILKAGKH | 611 | 61059 |
| 49 | TWRKHFDKHTFYSILKLGKH | 865 | 63454 | 290 | TWPKHFDKHTFYSILKDGKH | 354 | 677 |

| | | | | | | | | |
|---|---|---|---|---|---|---|---|---|
| 50 | TWSKHFDKHTFYSILKLGKH | 734 | 63147 | | 291 | TWPKHFDKHTFYSILKEGKH | 379 | 776 |
| 51 | TWTKHFDKHTFYSILKLGKH | 691 | 62457 | | 292 | TWPKHFDKHTFYSILKFGKH | 1006 | 63906 |
| 52 | TWVKHFDKHTFYSILKLGKH | 628 | 63294 | | 293 | TWPKHFDKHTFYSILKGGKH | 750 | 64634 |
| 53 | TWWKHFDKHTFYSILKLGKH | 768 | 63564 | | 294 | TWPKHFDKHTFYSILKHGKH | 441 | 62570 |
| 54 | TWYKHFDKHTFYSILKLGKH | 809 | 62788 | | 295 | TWPKHFDKHTFYSILKIGKH | 775 | 25767 |
| 55 | TWPAHFDKHTFYSILKLGKH | 827 | 37655 | | 296 | TWPKHFDKHTFYSILKKGKH | 255 | 63233 |
| 56 | TWPDHFDKHTFYSILKLGKH | 884 | 22056 | | 297 | TWPKHFDKHTFYSILKLGKH | 845 | 64634 |
| 57 | TWPEHFDKHTFYSILKLGKH | 1143 | 37977 | | 298 | TWPKHFDKHTFYSILKNGKH | 466 | 63095 |
| 58 | TWPFHFDKHTFYSILKLGKH | 1388 | 60696 | | 299 | TWPKHFDKHTFYSILKPGKH | 594 | 60487 |
| 59 | TWPGHFDKHTFYSILKLGKH | 987 | 50796 | | 300 | TWPKHFDKHTFYSILKQGKH | 534 | 64693 |
| 60 | TWPHHFDKHTFYSILKLGKH | 895 | 42873 | | 301 | TWPKHFDKHTFYSILKRGKH | 533 | 64377 |
| 61 | TWPIHFDKHTFYSILKLGKH | 1223 | 56070 | | 302 | TWPKHFDKHTFYSILKSGKH | 445 | 61904 |
| 62 | TWPKHFDKHTFYSILKLGKH | 966 | 63232 | | 303 | TWPKHFDKHTFYSILKTGKH | 378 | 60195 |
| 63 | TWPLHFDKHTFYSILKLGKH | 1319 | 59370 | | 304 | TWPKHFDKHTFYSILKVGKH | 261 | 22551 |
| 64 | TWPNHFDKHTFYSILKLGKH | 1129 | 48627 | | 305 | TWPKHFDKHTFYSILKWGKH | 383 | 64161 |
| 65 | TWPPHFDKHTFYSILKLGKH | 1199 | 46336 | | 306 | TWPKHFDKHTFYSILKYGKH | 345 | 45323 |
| 66 | TWPQHFDKHTFYSILKLGKH | 961 | 43904 | | 307 | TWPKHFDKHTFYSILKLAKH | 616 | 33568 |
| 67 | TWPRHFDKHTFYSILKLGKH | 869 | 63232 | | 308 | TWPKHFDKHTFYSILKLDKH | 401 | 4772 |
| 68 | TWPSHFDKHTFYSILKLGKH | 738 | 49248 | | 309 | TWPKHFDKHTFYSILKLEKH | 411 | 1074 |
| 69 | TWPTHFDKHTFYSILKLGKH | 606 | 56041 | | 310 | TWPKHFDKHTFYSILKLFKH | 742 | 5523 |
| 70 | TWPVHFDKHTFYSILKLGKH | 761 | 58397 | | 311 | TWPKHFDKHTFYSILKLGKH | 843 | 64623 |
| 71 | TWPWHFDKHTFYSILKLGKH | 729 | 45015 | | 312 | TWPKHFDKHTFYSILKLHKH | 371 | 25119 |
| 72 | TWPYHFDKHTFYSILKLGKH | 895 | 39034 | | 313 | TWPKHFDKHTFYSILKLIKH | 697 | 4593 |
| 73 | TWPKAFDKHTFYSILKLGKH | 659 | 63454 | | 314 | TWPKHFDKHTFYSILKLKKH | 273 | 58970 |
| 74 | TWPKDFDKHTFYSILKLGKH | 576 | 32418 | | 315 | TWPKHFDKHTFYSILKLLKH | 586 | 3937 |
| 75 | TWPKEFDKHTFYSILKLGKH | 810 | 47541 | | 316 | TWPKHFDKHTFYSILKLNKH | 638 | 59291 |
| 76 | TWPKFFDKHTFYSILKLGKH | 886 | 65395 | | 317 | TWPKHFDKHTFYSILKLPKH | 819 | 63524 |
| 77 | TWPKGFDKHTFYSILKLGKH | 715 | 63251 | | 318 | TWPKHFDKHTFYSILKLQKH | 613 | 38422 |
| 78 | TWPKHFDKHTFYSILKLGKH | 591 | 63599 | | 319 | TWPKHFDKHTFYSILKLRKH | 861 | 63459 |
| 79 | TWPKIFDKHTFYSILKLGKH | 1020 | 64723 | | 320 | TWPKHFDKHTFYSILKLSKH | 688 | 46631 |
| 80 | TWPKKFDKHTFYSILKLGKH | 827 | 56990 | | 321 | TWPKHFDKHTFYSILKLTKH | 400 | 18837 |
| 81 | TWPKLFDKHTFYSILKLGKH | 1261 | 65406 | | 322 | TWPKHFDKHTFYSILKLVKH | 376 | 3946 |
| 82 | TWPKNFDKHTFYSILKLGKH | 1023 | 56803 | | 323 | TWPKHFDKHTFYSILKLWKH | 655 | 44847 |
| 83 | TWPKPFDKHTFYSILKLGKH | 931 | 58148 | | 324 | TWPKHFDKHTFYSILKLYKH | 463 | 15095 |
| 84 | TWPKQFDKHTFYSILKLGKH | 956 | 64994 | | 325 | TWPKHFDKHTFYSILKLGAH | 1003 | 4787 |
| 85 | TWPKRFDKHTFYSILKLGKH | 1326 | 65258 | | 326 | TWPKHFDKHTFYSILKLGDH | 338 | 315 |
| 86 | TWPKSFDKHTFYSILKLGKH | 915 | 64700 | | 327 | TWPKHFDKHTFYSILKLGEH | 324 | 556 |
| 87 | TWPKTFDKHTFYSILKLGKH | 933 | 64072 | | 328 | TWPKHFDKHTFYSILKLGFH | 1128 | 3020 |
| 88 | TWPKVFDKHTFYSILKLGKH | 1315 | 65107 | | 329 | TWPKHFDKHTFYSILKLGGH | 1141 | 24656 |
| 89 | TWPKWFDKHTFYSILKLGKH | 1286 | 64937 | | 330 | TWPKHFDKHTFYSILKLGHH | 839 | 14170 |
| 90 | TWPKYFDKHTFYSILKLGKH | 691 | 64606 | | 331 | TWPKHFDKHTFYSILKLGIH | 1503 | 5239 |
| 91 | TWPKHADKHTFYSILKLGKH | 382 | 33748 | | 332 | TWPKHFDKHTFYSILKLGKH | 904 | 63755 |
| 92 | TWPKHDDKHTFYSILKLGKH | 327 | 9721 | | 333 | TWPKHFDKHTFYSILKLGLH | 1676 | 17398 |
| 93 | TWPKHEDKHTFYSILKLGKH | 415 | 13017 | | 334 | TWPKHFDKHTFYSILKLGNH | 1182 | 7565 |
| 94 | TWPKHFDKHTFYSILKLGKH | 485 | 57656 | | 335 | TWPKHFDKHTFYSILKLGPH | 2278 | 6135 |
| 95 | TWPKHGDKHTFYSILKLGKH | 527 | 26536 | | 336 | TWPKHFDKHTFYSILKLGQH | 1122 | 8936 |
| 96 | TWPKHHDKHTFYSILKLGKH | 513 | 30662 | | 337 | TWPKHFDKHTFYSILKLGRH | 2465 | 54546 |
| 97 | TWPKHIDKHTFYSILKLGKH | 528 | 58069 | | 338 | TWPKHFDKHTFYSILKLGSH | 1180 | 4996 |
| 98 | TWPKHKDKHTFYSILKLGKH | 370 | 53406 | | 339 | TWPKHFDKHTFYSILKLGTH | 1288 | 6277 |
| 99 | TWPKHLDKHTFYSILKLGKH | 550 | 62028 | | 340 | TWPKHFDKHTFYSILKLGVH | 1547 | 5493 |
| 100 | TWPKHNDKHTFYSILKLGKH | 597 | 22490 | | 341 | TWPKHFDKHTFYSILKLGWH | 1923 | 5898 |
| 101 | TWPKHPDKHTFYSILKLGKH | 459 | 24156 | | 342 | TWPKHFDKHTFYSILKLGYH | 1389 | 22276 |
| 102 | TWPKHQDKHTFYSILKLGKH | 412 | 20670 | | 343 | TWPKHFDKHTFYSILKLGKA | 752 | 65090 |
| 103 | TWPKHRDKHTFYSILKLGKH | 622 | 51429 | | 344 | TWPKHFDKHTFYSILKLGKD | 314 | 11084 |
| 104 | TWPKHSDKHTFYSILKLGKH | 548 | 27479 | | 345 | TWPKHFDKHTFYSILKLGKE | 349 | 1612 |
| 105 | TWPKHTDKHTFYSILKLGKH | 518 | 33997 | | 346 | TWPKHFDKHTFYSILKLGKF | 1509 | 64301 |
| 106 | TWPKHVDKHTFYSILKLGKH | 698 | 48645 | | 347 | TWPKHFDKHTFYSILKLGKG | 559 | 52687 |
| 107 | TWPKHWDKHTFYSILKLGKH | 746 | 46866 | | 348 | TWPKHFDKHTFYSILKLGKH | 622 | 64636 |
| 108 | TWPKHYDKHTFYSILKLGKH | 652 | 43987 | | 349 | TWPKHFDKHTFYSILKLGKI | 851 | 64176 |
| 109 | TWPKHFAKHTFYSILKLGKH | 1453 | 64535 | | 350 | TWPKHFDKHTFYSILKLGKK | 313 | 54220 |

| | | | | | | | | |
|---|---|---|---|---|---|---|---|---|
| 110 | TWPKHFDKHTFYSILKLGKH | 813 | 64348 | | 351 | TWPKHFDKHTFYSILKLGKL | 1003 | 59168 |
| 111 | TWPKHFEKHTFYSILKLGKH | 713 | 20386 | | 352 | TWPKHFDKHTFYSILKLGKN | 460 | 25776 |
| 112 | TWPKHFFKHTFYSILKLGKH | 2092 | 62847 | | 353 | TWPKHFDKHTFYSILKLGKP | 671 | 62986 |
| 113 | TWPKHFGKHTFYSILKLGKH | 1225 | 65261 | | 354 | TWPKHFDKHTFYSILKLGKQ | 666 | 47153 |
| 114 | TWPKHFHKHTFYSILKLGKH | 523 | 64465 | | 355 | TWPKHFDKHTFYSILKLGKR | 707 | 64477 |
| 115 | TWPKHFIKHTFYSILKLGKH | 1044 | 56951 | | 356 | TWPKHFDKHTFYSILKLGKS | 722 | 63179 |
| 116 | TWPKHFKKHTFYSILKLGKH | 419 | 55974 | | 357 | TWPKHFDKHTFYSILKLGKT | 754 | 64233 |
| 117 | TWPKHFLKHTFYSILKLGKH | 1127 | 54679 | | 358 | TWPKHFDKHTFYSILKLGKV | 1196 | 64905 |
| 118 | TWPKHFNKHTFYSILKLGKH | 570 | 64299 | | 359 | TWPKHFDKHTFYSILKLGKW | 2210 | 65490 |
| 119 | TWPKHFPKHTFYSILKLGKH | 907 | 62355 | | 360 | TWPKHFDKHTFYSILKLGKY | 1969 | 65273 |
| 120 | TWPKHFQKHTFYSILKLGKH | 890 | 63129 | | 361 | aWPKHFDKHTFYSILKLGKH | 938 | 57398 |
| 121 | TWPKHFRKHTFYSILKLGKH | 985 | 63861 | | 362 | TaPKHFDKHTFYSILKLGKH | 1042 | 65393 |
| 122 | TWPKHFSKHTFYSILKLGKH | 838 | 63994 | | 363 | TWaKHFDKHTFYSILKLGKH | 998 | 65010 |
| 123 | TWPKHFTKHTFYSILKLGKH | 711 | 61985 | | 364 | TWPaHFDKHTFYSILKLGKH | 1088 | 54889 |
| 124 | TWPKHFVKHTFYSILKLGKH | 874 | 57739 | | 365 | TWPKaFDKHTFYSILKLGKH | 1111 | 64786 |
| 125 | TWPKHFWKHTFYSILKLGKH | 927 | 53681 | | 366 | TWPKHaDKHTFYSILKLGKH | 959 | 37585 |
| 126 | TWPKHFYKHTFYSILKLGKH | 584 | 55472 | | 367 | TWPKHFaKHTFYSILKLGKH | 1300 | 64960 |
| 127 | TWPKHFDAHTFYSILKLGKH | 573 | 17828 | | 368 | TWPKHFDaHTFYSILKLGKH | 1554 | 58216 |
| 128 | TWPKHFDDHTFYSILKLGKH | 1096 | 12164 | | 369 | TWPKHFDKaTFYSILKLGKH | 1629 | 63071 |
| 129 | TWPKHFDEHTFYSILKLGKH | 854 | 21990 | | 370 | TWPKHFDKHaFYSILKLGKH | 1311 | 64200 |
| 130 | TWPKHFDFHTFYSILKLGKH | 1184 | 20251 | | 371 | TWPKHFDKHTaYSILKLGKH | 1064 | 62794 |
| 131 | TWPKHFDGHTFYSILKLGKH | 866 | 16680 | | 372 | TWPKHFDKHTFaSILKLGKH | 286 | 59765 |
| 132 | TWPKHFDHHTFYSILKLGKH | 559 | 9788 | | 373 | TWPKHFDKHTFYaILKLGKH | 259 | 62241 |
| 133 | TWPKHFDIHTFYSILKLGKH | 1143 | 13579 | | 374 | TWPKHFDKHTFYSaLKLGKH | 232 | 61106 |
| 134 | TWPKHFDKHTFYSILKLGKH | 828 | 64765 | | 375 | TWPKHFDKHTFYSIaKLGKH | 245 | 55360 |
| 135 | TWPKHFDLHTFYSILKLGKH | 1452 | 18373 | | 376 | TWPKHFDKHTFYSILaLGKH | 248 | 9288 |
| 136 | TWPKHFDNHTFYSILKLGKH | 1298 | 18767 | | 377 | TWPKHFDKHTFYSILKaGKH | 287 | 49410 |
| 137 | TWPKHFDPHTFYSILKLGKH | 926 | 23488 | | 378 | TWPKHFDKHTFYSILKLaKH | 245 | 30308 |
| 138 | TWPKHFDQHTFYSILKLGKH | 766 | 20618 | | 379 | TWPKHFDKHTFYSILKLGaH | 1211 | 27061 |
| 139 | TWPKHFDRHTFYSILKLGKH | 729 | 47603 | | 380 | TWPKHFDKHTFYSILKLGKa | 468 | 30305 |
| 140 | TWPKHFDSHTFYSILKLGKH | 671 | 35573 | | 381 | rWPKHFDKHTFYSILKLGKH | 966 | 63305 |
| 141 | TWPKHFDTHTFYSILKLGKH | 653 | 25652 | | 382 | TrPKHFDKHTFYSILKLGKH | 839 | 61062 |
| 142 | TWPKHFDVHTFYSILKLGKH | 1090 | 18081 | | 383 | TWrKHFDKHTFYSILKLGKH | 996 | 64109 |
| 143 | TWPKHFDWHTFYSILKLGKH | 1299 | 25615 | | 384 | TWPrHFDKHTFYSILKLGKH | 1269 | 58576 |
| 144 | TWPKHFDYHTFYSILKLGKH | 807 | 17889 | | 385 | TWPKrFDKHTFYSILKLGKH | 1145 | 64214 |
| 145 | TWPKHFDKATFYSILKLGKH | 636 | 56362 | | 386 | TWPKHrDKHTFYSILKLGKH | 803 | 47368 |
| 146 | TWPKHFDKDTFYSILKLGKH | 696 | 17707 | | 387 | TWPKHFrKHTFYSILKLGKH | 1453 | 64363 |
| 147 | TWPKHFDKETFYSILKLGKH | 798 | 25306 | | 388 | TWPKHFDrHTFYSILKLGKH | 1013 | 13463 |
| 148 | TWPKHFDKFTFYSILKLGKH | 648 | 13874 | | 389 | TWPKHFDKrTFYSILKLGKH | 1083 | 63642 |
| 149 | TWPKHFDKGTFYSILKLGKH | 440 | 55350 | | 390 | TWPKHFDKHrFYSILKLGKH | 831 | 62008 |
| 150 | TWPKHFDKHTFYSILKLGKH | 449 | 56341 | | 391 | TWPKHFDKHTrYSILKLGKH | 507 | 58962 |
| 151 | TWPKHFDKITFYSILKLGKH | 1007 | 17273 | | 392 | TWPKHFDKHTFrSILKLGKH | 761 | 62867 |
| 152 | TWPKHFDKKTFYSILKLGKH | 531 | 61836 | | 393 | TWPKHFDKHTFYrILKLGKH | 377 | 2232 |
| 153 | TWPKHFDKLTFYSILKLGKH | 913 | 22531 | | 394 | TWPKHFDKHTFYSrLKLGKH | 462 | 63552 |
| 154 | TWPKHFDKNTFYSILKLGKH | 878 | 57295 | | 395 | TWPKHFDKHTFYSIrKLGKH | 455 | 65535 |
| 155 | TWPKHFDKPTFYSILKLGKH | 961 | 53664 | | 396 | TWPKHFDKHTFYSILrLGKH | 436 | 6494 |
| 156 | TWPKHFDKQTFYSILKLGKH | 851 | 65278 | | 397 | TWPKHFDKHTFYSILKrGKH | 497 | 65482 |
| 157 | TWPKHFDKRTFYSILKLGKH | 1346 | 65287 | | 398 | TWPKHFDKHTFYSILKLrKH | 497 | 64945 |
| 158 | TWPKHFDKSTFYSILKLGKH | 828 | 63594 | | 399 | TWPKHFDKHTFYSILKLGrH | 1193 | 19621 |
| 159 | TWPKHFDKTTFYSILKLGKH | 917 | 60102 | | 400 | TWPKHFDKHTFYSILKLGKr | 552 | 35896 |
| 160 | TWPKHFDKVTFYSILKLGKH | 670 | 6642 | | 401 | nWPKHFDKHTFYSILKLGKH | 873 | 58034 |
| 161 | TWPKHFDKWTFYSILKLGKH | 640 | 52251 | | 402 | TnPKHFDKHTFYSILKLGKH | 728 | 59086 |
| 162 | TWPKHFDKYTFYSILKLGKH | 421 | 22491 | | 403 | TWnKHFDKHTFYSILKLGKH | 973 | 64471 |
| 163 | TWPKHFDKHAFYSILKLGKH | 299 | 62720 | | 404 | TWPnHFDKHTFYSILKLGKH | 1196 | 50988 |
| 164 | TWPKHFDKHDFYSILKLGKH | 391 | 51418 | | 405 | TWPKnFDKHTFYSILKLGKH | 1142 | 64684 |
| 165 | TWPKHFDKHEFYSILKLGKH | 434 | 35172 | | 406 | TWPKHnDKHTFYSILKLGKH | 776 | 30694 |
| 166 | TWPKHFDKHFFYSILKLGKH | 670 | 19053 | | 407 | TWPKHFnKHTFYSILKLGKH | 1501 | 64687 |
| 167 | TWPKHFDKHGFYSILKLGKH | 506 | 62533 | | 408 | TWPKHFDnHTFYSILKLGKH | 1108 | 12890 |
| 168 | TWPKHFDKHHFYSILKLGKH | 575 | 56112 | | 409 | TWPKHFDKnTFYSILKLGKH | 899 | 64747 |
| 169 | TWPKHFDKHIFYSILKLGKH | 680 | 54606 | | 410 | TWPKHFDKHnFYSILKLGKH | 818 | 62833 |

| | | | | | | | | |
|---|---|---|---|---|---|---|---|---|
| 170 | TWPKHFDKHKFYSILKLGKH | 369 | 63528 | | 411 | TWPKHFDKHTnYSILKLGKH | 424 | 53326 |
| 171 | TWPKHFDKHLFYSILKLGKH | 733 | 50940 | | 412 | TWPKHFDKHTFnSILKLGKH | 591 | 62073 |
| 172 | TWPKHFDKHNFYSILKLGKH | 720 | 64714 | | 413 | TWPKHFDKHTFYnILKLGKH | 405 | 55842 |
| 173 | TWPKHFDKHPFYSILKLGKH | 1029 | 64104 | | 414 | TWPKHFDKHTFYSnLKLGKH | 330 | 63190 |
| 174 | TWPKHFDKHQFYSILKLGKH | 749 | 58036 | | 415 | TWPKHFDKHTFYSInKLGKH | 394 | 65269 |
| 175 | TWPKHFDKHRFYSILKLGKH | 1316 | 65268 | | 416 | TWPKHFDKHTFYSILnLGKH | 1183 | 16576 |
| 176 | TWPKHFDKHSFYSILKLGKH | 638 | 57463 | | 417 | TWPKHFDKHTFYSILKnGKH | 526 | 60748 |
| 177 | TWPKHFDKHTFYSILKLGKH | 784 | 61085 | | 418 | TWPKHFDKHTFYSILKLnKH | 610 | 63949 |
| 178 | TWPKHFDKHVFYSILKLGKH | 705 | 56394 | | 419 | TWPKHFDKHTFYSILKLGnH | 1017 | 3554 |
| 179 | TWPKHFDKHWFYSILKLGKH | 1041 | 64398 | | 420 | TWPKHFDKHTFYSILKLGKn | 576 | 44539 |
| 180 | TWPKHFDKHYFYSILKLGKH | 497 | 25528 | | 421 | dWPKHFDKHTFYSILKLGKH | 678 | 64984 |
| 181 | TWPKHFDKHTAYSILKLGKH | 430 | 63939 | | 422 | TdPKHFDKHTFYSILKLGKH | 644 | 63094 |
| 182 | TWPKHFDKHTDYSILKLGKH | 282 | 1441 | | 423 | TWdKHFDKHTFYSILKLGKH | 649 | 62459 |
| 183 | TWPKHFDKHTEYSILKLGKH | 275 | 1714 | | 424 | TWPdHFDKHTFYSILKLGKH | 1193 | 41566 |
| 184 | TWPKHFDKHTFYSILKLGKH | 855 | 64658 | | 425 | TWPKdFDKHTFYSILKLGKH | 999 | 59624 |
| 185 | TWPKHFDKHTGYSILKLGKH | 428 | 64420 | | 426 | TWPKHdDKHTFYSILKLGKH | 894 | 62426 |
| 186 | TWPKHFDKHTHYSILKLGKH | 217 | 64545 | | 427 | TWPKHFdKHTFYSILKLGKH | 1644 | 62141 |
| 187 | TWPKHFDKHTIYSILKLGKH | 531 | 65437 | | 428 | TWPKHFDdHTFYSILKLGKH | 1410 | 10983 |
| 188 | TWPKHFDKHTKYSILKLGKH | 352 | 65192 | | 429 | TWPKHFDKdTFYSILKLGKH | 1543 | 7217 |
| 189 | TWPKHFDKHTLYSILKLGKH | 591 | 62264 | | 430 | TWPKHFDKHdFYSILKLGKH | 839 | 15696 |
| 190 | TWPKHFDKHTNYSILKLGKH | 448 | 63324 | | 431 | TWPKHFDKHTdYSILKLGKH | 859 | 55544 |
| 191 | TWPKHFDKHTPYSILKLGKH | 483 | 62224 | | 432 | TWPKHFDKHTFdSILKLGKH | 1193 | 7994 |
| 192 | TWPKHFDKHTQYSILKLGKH | 479 | 62775 | | 433 | TWPKHFDKHTFYdILKLGKH | 935 | 1481 |
| 193 | TWPKHFDKHTRYSILKLGKH | 573 | 64158 | | 434 | TWPKHFDKHTFYSdLKLGKH | 818 | 64643 |
| 194 | TWPKHFDKHTSYSILKLGKH | 454 | 62974 | | 435 | TWPKHFDKHTFYSIdKLGKH | 444 | 37803 |
| 195 | TWPKHFDKHTTYSILKLGKH | 440 | 62963 | | 436 | TWPKHFDKHTFYSILdLGKH | 687 | 1571 |
| 196 | TWPKHFDKHTVYSILKLGKH | 666 | 53433 | | 437 | TWPKHFDKHTFYSILKdGKH | 433 | 13315 |
| 197 | TWPKHFDKHTWYSILKLGKH | 743 | 63036 | | 438 | TWPKHFDKHTFYSILKLdKH | 453 | 1970 |
| 198 | TWPKHFDKHTYYSILKLGKH | 524 | 65327 | | 439 | TWPKHFDKHTFYSILKLGdH | 919 | 21060 |
| 199 | TWPKHFDKHTFASILKLGKH | 647 | 62651 | | 440 | TWPKHFDKHTFYSILKLGKd | 656 | 55458 |
| 200 | TWPKHFDKHTFDSILKLGKH | 245 | 443 | | 441 | *WPKHFDKHTFYSILKLGKH | 672 | 62084 |
| 201 | TWPKHFDKHTFESILKLGKH | 205 | 264 | | 442 | T*PKHFDKHTFYSILKLGKH | 686 | 60739 |
| 202 | TWPKHFDKHTFFSILKLGKH | 1060 | 18429 | | 443 | TWP*HFDKHTFYSILKLGKH | 666 | 48599 |
| 203 | TWPKHFDKHTFGSILKLGKH | 961 | 64798 | | 444 | TWPK*FDKHTFYSILKLGKH | 936 | 36618 |
| 204 | TWPKHFDKHTFHSILKLGKH | 592 | 63404 | | 445 | TWPKH*DKHTFYSILKLGKH | 797 | 45318 |
| 205 | TWPKHFDKHTFISILKLGKH | 826 | 4353 | | 446 | TWPKHF*KHTFYSILKLGKH | 700 | 24318 |
| 206 | TWPKHFDKHTFKSILKLGKH | 480 | 64178 | | 447 | TWPKHFD*HTFYSILKLGKH | 765 | 27686 |
| 207 | TWPKHFDKHTFLSILKLGKH | 786 | 7668 | | 448 | TWPKHFDK*TFYSILKLGKH | 1518 | 22938 |
| 208 | TWPKHFDKHTFNSILKLGKH | 510 | 64225 | | 449 | TWPKHFDKH*FYSILKLGKH | 2420 | 44451 |
| 209 | TWPKHFDKHTFPSILKLGKH | 486 | 63852 | | 450 | TWPKHFDKHT*YSILKLGKH | 2959 | 64582 |
| 210 | TWPKHFDKHTFQSILKLGKH | 400 | 64949 | | 451 | TWPKHFDKHTF*SILKLGKH | 859 | 65530 |
| 211 | TWPKHFDKHTFRSILKLGKH | 944 | 64927 | | 452 | TWPKHFDKHTFY*ILKLGKH | 614 | 50314 |
| 212 | TWPKHFDKHTFSSILKLGKH | 678 | 64790 | | 453 | TWPKHFDKHTFYS*LKLGKH | 180 | 3218 |
| 213 | TWPKHFDKHTFTSILKLGKH | 752 | 64702 | | 454 | TWPKHFDKHTFYSI*KLGKH | 303 | 2805 |
| 214 | TWPKHFDKHTFVSILKLGKH | 730 | 8321 | | 455 | TWPKHFDKHTFYSIL*LGKH | 315 | 1427 |
| 215 | TWPKHFDKHTFWSILKLGKH | 761 | 62505 | | 456 | TWPKHFDKHTFYSILK*GKH | 373 | 21668 |
| 216 | TWPKHFDKHTFYSILKLGKH | 868 | 63785 | | 457 | TWPKHFDKHTFYSILKL*KH | 895 | 63671 |
| 217 | TWPKHFDKHTFYAILKLGKH | 509 | 2288 | | 458 | TWPKHFDKHTFYSILKLG*H | 794 | 40856 |
| 218 | TWPKHFDKHTFYDILKLGKH | 279 | 1075 | | 459 | TWPKHFDKHTFYSILKLGK* | 619 | 31461 |
| 219 | TWPKHFDKHTFYEILKLGKH | 375 | 1859 | | 460 | WPKHFDKHTFYSILKLGKH | 1048 | 64703 |
| 220 | TWPKHFDKHTFYFILKLGKH | 842 | 1241 | | 461 | PKHFDKHTFYSILKLGKH | 698 | 62680 |
| 221 | TWPKHFDKHTFYGILKLGKH | 650 | 31394 | | 462 | KHFDKHTFYSILKLGKH | 575 | 62066 |
| 222 | TWPKHFDKHTFYHILKLGKH | 439 | 64188 | | 463 | HFDKHTFYSILKLGKH | 877 | 34704 |
| 223 | TWPKHFDKHTFYIILKLGKH | 772 | 1069 | | 464 | FDKHTFYSILKLGKH | 1033 | 29425 |
| 224 | TWPKHFDKHTFYKILKLGKH | 368 | 61616 | | 465 | DKHTFYSILKLGKH | 698 | 7934 |
| 225 | TWPKHFDKHTFYLILKLGKH | 657 | 797 | | 466 | KHTFYSILKLGKH | 776 | 24411 |
| 226 | TWPKHFDKHTFYNILKLGKH | 340 | 62914 | | 467 | HTFYSILKLGKH | 1063 | 5056 |
| 227 | TWPKHFDKHTFYPILKLGKH | 469 | 64029 | | 468 | TFYSILKLGKH | 1646 | 10363 |
| 228 | TWPKHFDKHTFYQILKLGKH | 462 | 26734 | | 469 | FYSILKLGKH | 1551 | 6679 |
| 229 | TWPKHFDKHTFYRILKLGKH | 571 | 64567 | | 470 | TWPKHFDKHTFYSILKLGK | 669 | 41784 |

| | | | | | | | | |
|---|---|---|---|---|---|---|---|---|
| 230 | TWPKHFDKHTFYSILKLGKH | 823 | 63349 | | 471 | TWPKHFDKHTFYSILKLG | 1590 | 13126 |
| 231 | TWPKHFDKHTFYTILKLGKH | 771 | 50393 | | 472 | TWPKHFDKHTFYSILKL | 1909 | 43701 |
| 232 | TWPKHFDKHTFYVILKLGKH | 438 | 850 | | 473 | TWPKHFDKHTFYSILK | 1073 | 30939 |
| 233 | TWPKHFDKHTFYWILKLGKH | 326 | 32151 | | 474 | TWPKHFDKHTFYSIL | 1219 | 1143 |
| 234 | TWPKHFDKHTFYYILKLGKH | 266 | 2251 | | 475 | TWPKHFDKHTFYSI | 247 | 290 |
| 235 | TWPKHFDKHTFYSALKLGKH | 420 | 64686 | | 476 | TWPKHFDKHTFYS | 158 | 138 |
| 236 | TWPKHFDKHTFYSDLKLGKH | 361 | 24174 | | 477 | TWPKHFDKHTFY | 255 | 234 |
| 237 | TWPKHFDKHTFYSELKLGKH | 262 | 12544 | | 478 | TWPKHFDKHTF | 259 | 174 |
| 238 | TWPKHFDKHTFYSFLKLGKH | 809 | 63773 | | 479 | TWPKHFDKHT | 157 | 147 |
| 239 | TWPKHFDKHTFYSGLKLGKH | 453 | 62817 | | pos1 | Human_IgG | 65535 | 65468 |
| 240 | TWPKHFDKHTFYSHLKLGKH | 306 | 64877 | | pos2 | Human_IgG | 64327 | 65231 |
| 241 | TWPKHFDKHTFYSILKLGKH | 775 | 64984 | | pos3 | Human_IgG | 65372 | 65028 |

**Figure S7. AlphaLISA data and curve fits for stapled peptides.** Three independent trials are shown.

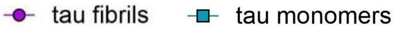


ST1

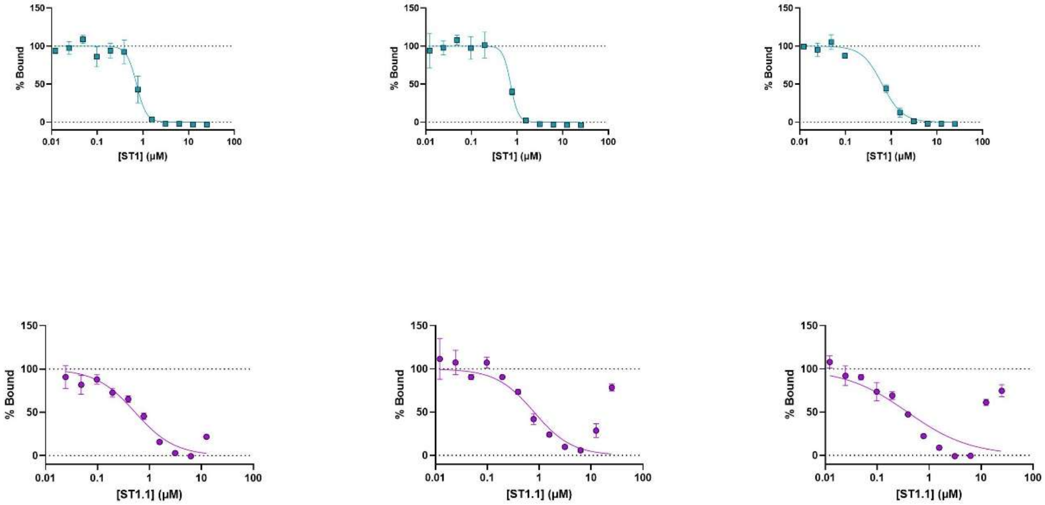


ST1.1

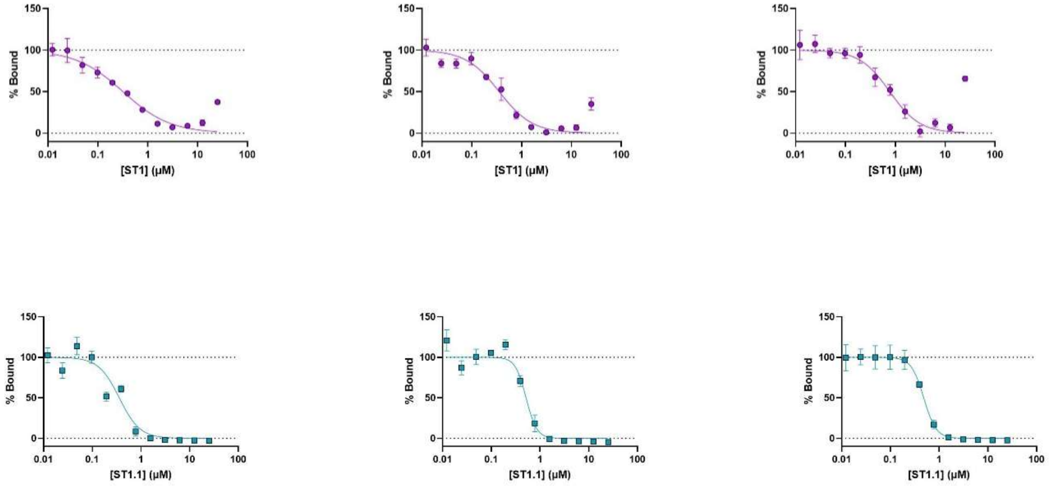

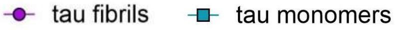

tau fibrils
tau monomers


# ST2

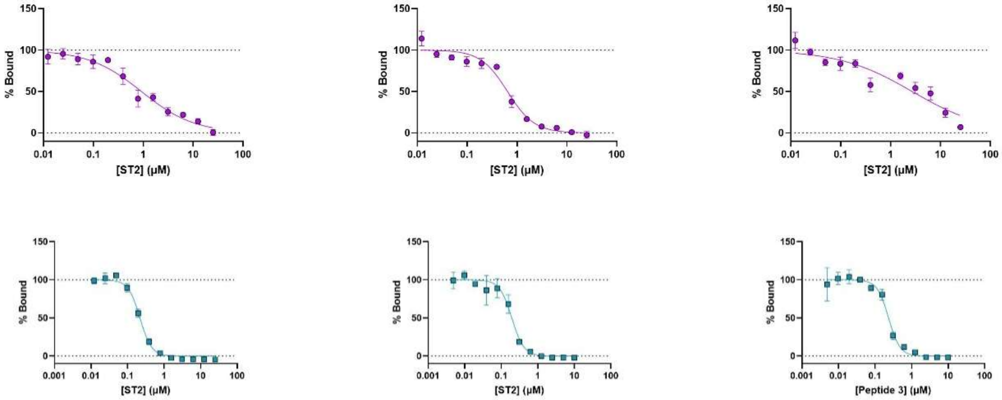

% Bound
150
100
50
0
0.01 0.1 1 10 100
[ST2] (µM)
% Bound
150
100
50
0
0.01 0.1 1 10 100
[ST2] (µM)
% Bound
150
100
50
0
0.01 0.1 1 10 100
[ST2] (µM)
% Bound
150
100
50
0
0.001 0.01 0.1 1 10 100
[ST2] (µM)
% Bound
150
100
50
0
0.001 0.01 0.1 1 10 100
[ST2] (µM)
% Bound
150
100
50
0
0.001 0.01 0.1 1 10 100
[Peptide 3] (µM)


# ST2.1

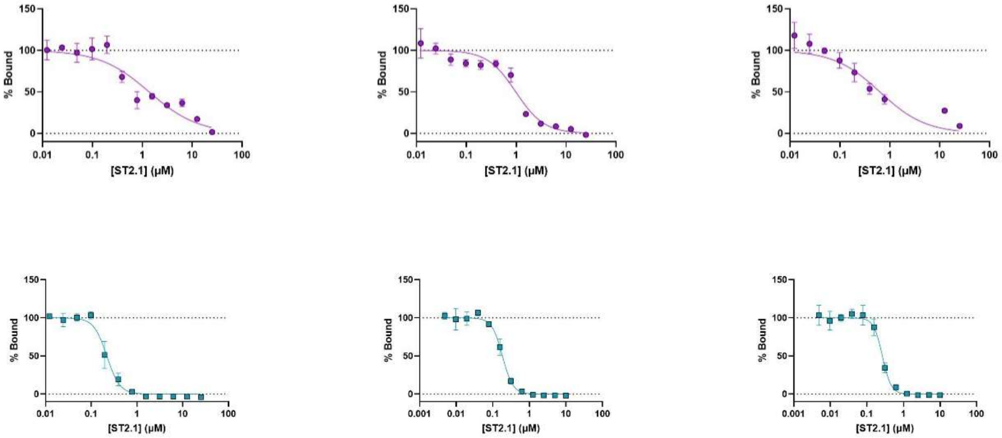

% Bound
150
100
50
0
0.01 0.1 1 10 100
[ST2.1] (µM)
% Bound
150
100
50
0
0.01 0.1 1 10 100
[ST2.1] (µM)
% Bound
150
100
50
0
0.01 0.1 1 10 100
[ST2.1] (µM)
% Bound
150
100
50
0
0.01 0.1 1 10 100
[ST2.1] (µM)
% Bound
150
100
50
0
0.001 0.01 0.1 1 10 100
[ST2.1] (µM)
% Bound
150
100
50
0
0.001 0.01 0.1 1 10 100
[ST2.1] (µM)

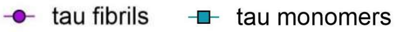

tau fibrils
tau monomers


## ST3

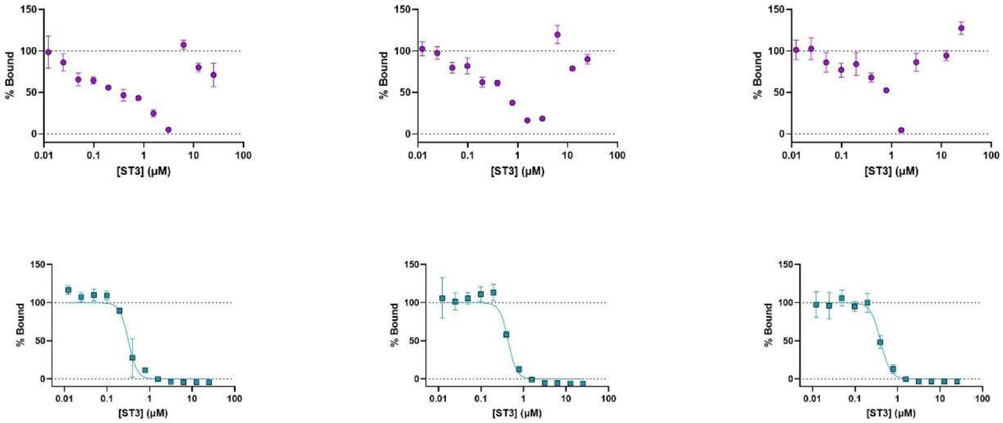

% Bound
150
100
50
0
0.01 0.1 1 10 100
[ST3] (µM)

% Bound
150
100
50
0
0.01 0.1 1 10 100
[ST3] (µM)

% Bound
150
100
50
0
0.01 0.1 1 10 100
[ST3] (µM)

% Bound
150
100
50
0
0.01 0.1 1 10 100
[ST3] (µM)

% Bound
150
100
50
0
0.01 0.1 1 10 100
[ST3] (µM)

% Bound
150
100
50
0
0.01 0.1 1 10 100
[ST3] (µM)


## ST3.1

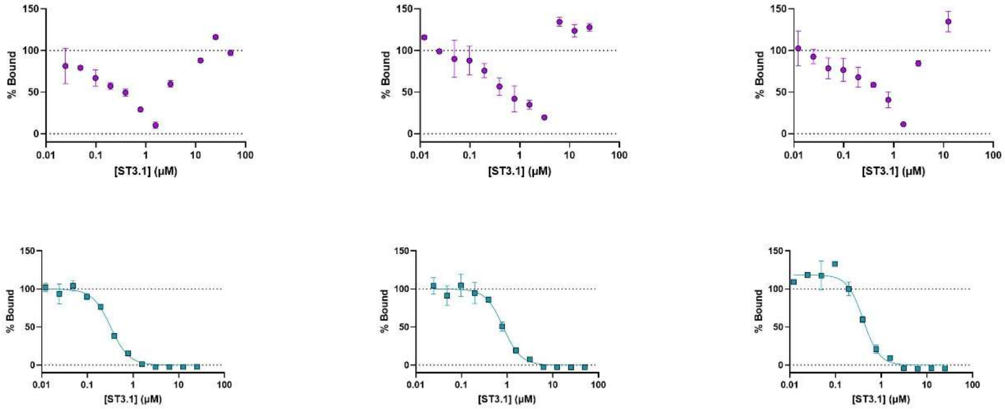

% Bound
150
100
50
0
0.01 0.1 1 10 100
[ST3.1] (µM)

% Bound
150
100
50
0
0.01 0.1 1 10 100
[ST3.1] (µM)

% Bound
150
100
50
0
0.01 0.1 1 10 100
[ST3.1] (µM)

% Bound
150
100
50
0
0.01 0.1 1 10 100
[ST3.1] (µM)

% Bound
150
100
50
0
0.01 0.1 1 10 100
[ST3.1] (µM)

% Bound
150
100
50
0
0.01 0.1 1 10 100
[ST3.1] (µM)

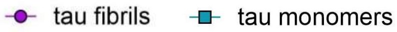

tau fibrils
tau monomers


## ST4

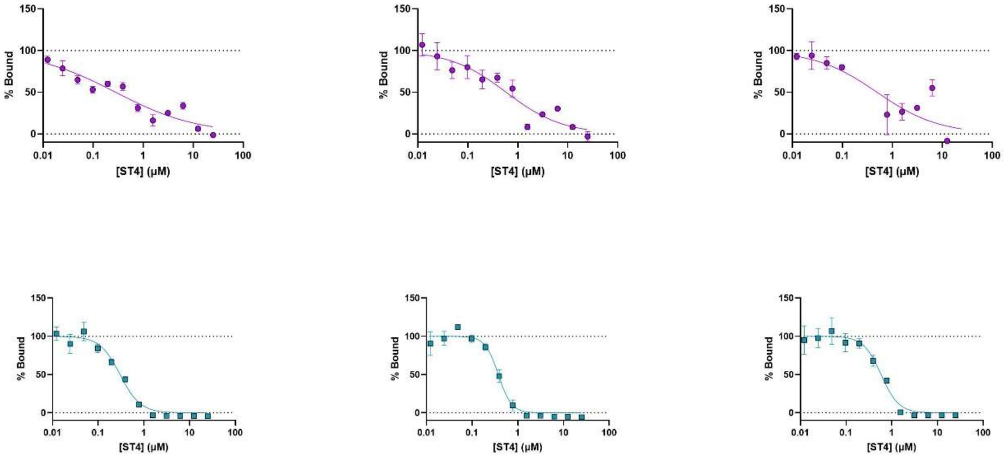

% Bound
150
100
50
0
0.01 0.1 1 10 100
[ST4] (µM)
% Bound
150
100
50
0
0.01 0.1 1 10 100
[ST4] (µM)
% Bound
150
100
50
0
0.01 0.1 1 10 100
[ST4] (µM)
% Bound
150
100
50
0
0.01 0.1 1 10 100
[ST4] (µM)
% Bound
150
100
50
0
0.01 0.1 1 10 100
[ST4] (µM)
% Bound
150
100
50
0
0.01 0.1 1 10 100
[ST4] (µM)


## ST4.1

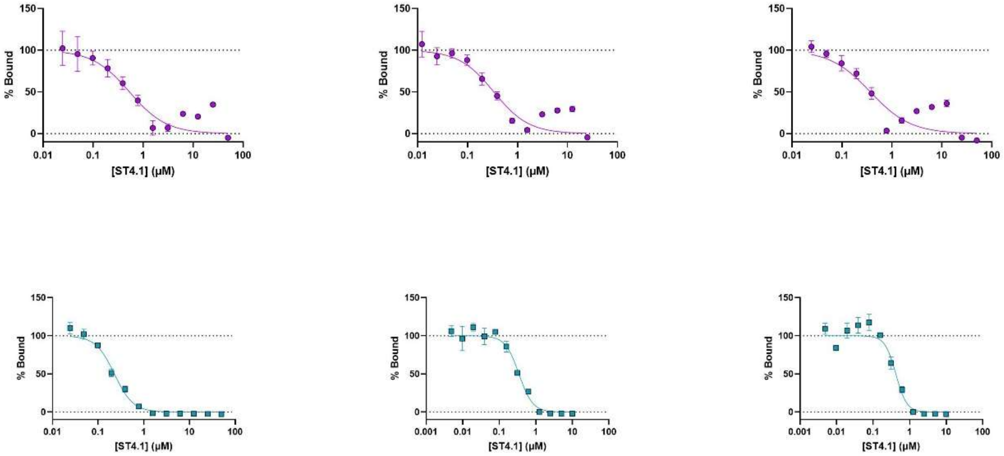

% Bound
150
100
50
0
0.01 0.1 1 10 100
[ST4.1] (µM)
% Bound
150
100
50
0
0.01 0.1 1 10 100
[ST4.1] (µM)
% Bound
150
100
50
0
0.01 0.1 1 10 100
[ST4.1] (µM)
% Bound
150
100
50
0
0.01 0.1 1 10 100
[ST4.1] (µM)
% Bound
150
100
50
0
0.001 0.01 0.1 1 10 100
[ST4.1] (µM)
% Bound
150
100
50
0
0.001 0.01 0.1 1 10 100
[ST4.1] (µM)

tau fibrils    tau monomers

## ST5

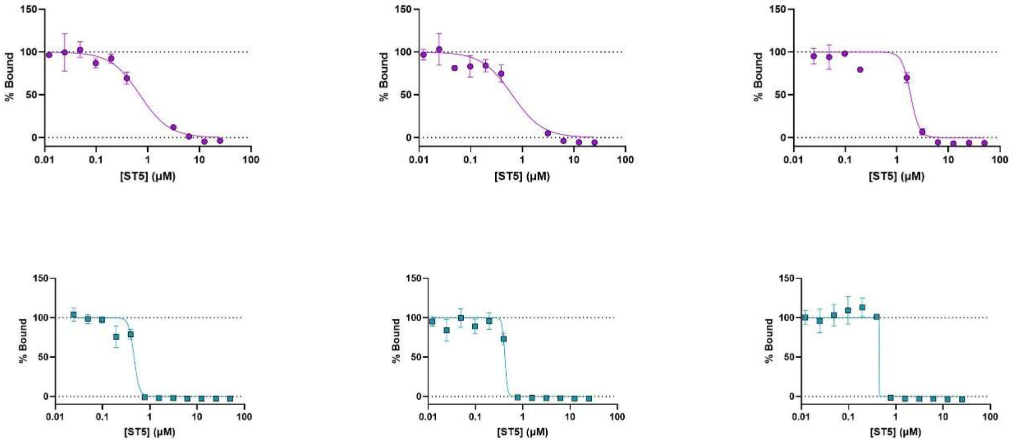


## ST6

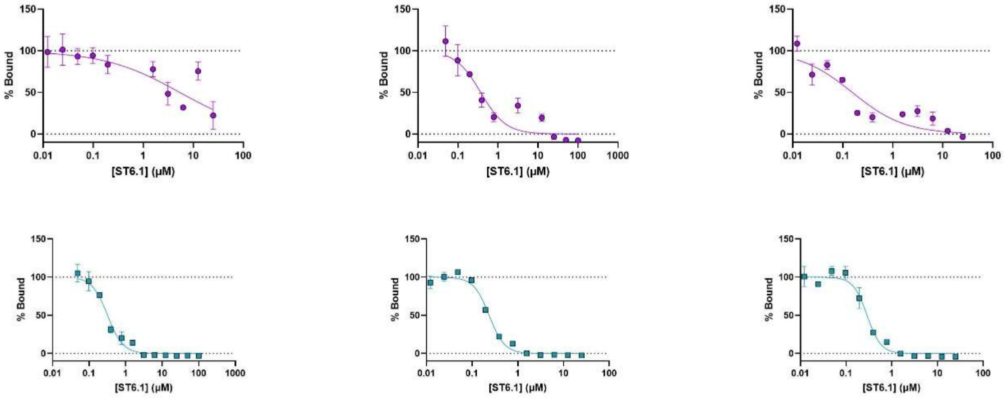


## ST6.1

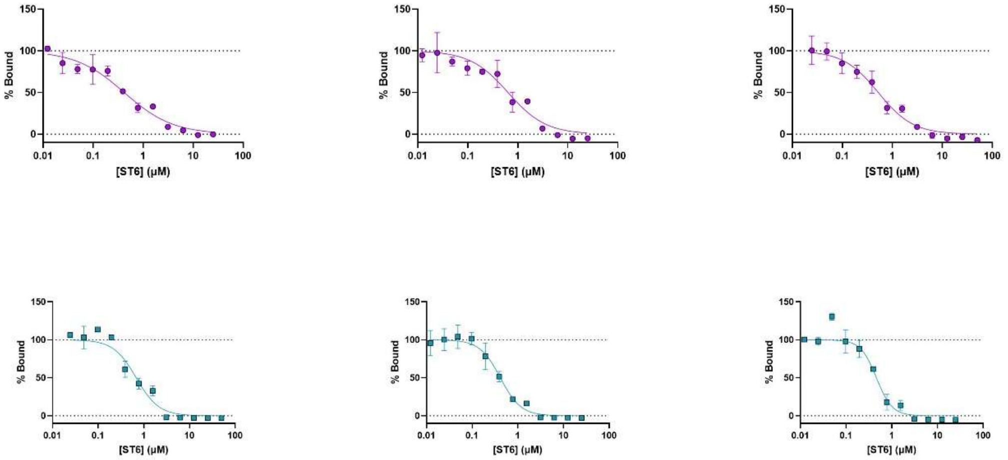

tau fibrils   tau monomers

## ST7

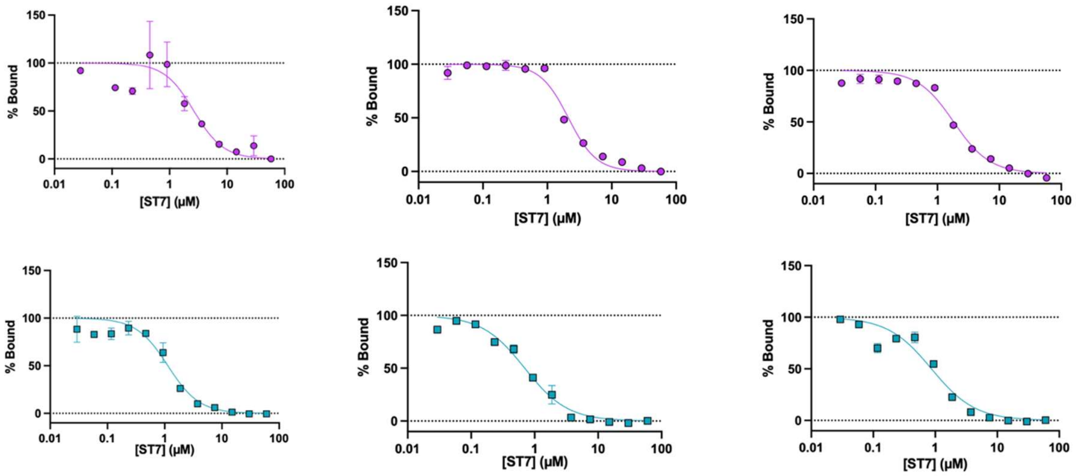


## ST7.1

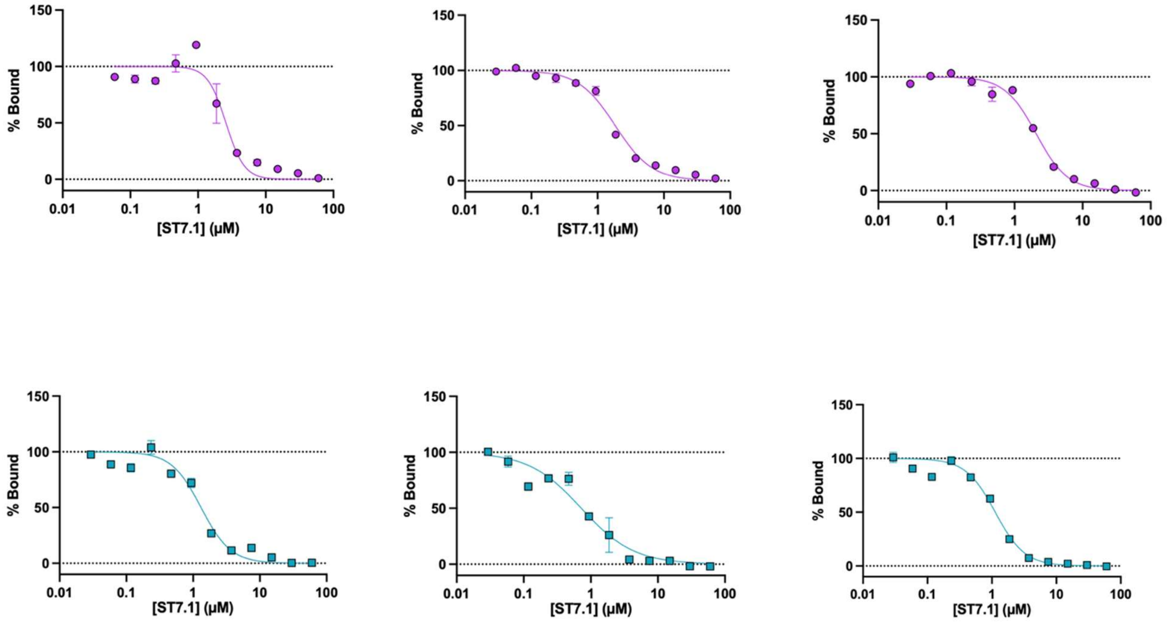

**Table S3. $IC_{50}$ values for inhibition of LRP1-tau interaction with stapled peptides.** $IC_{50}$ values are reported as the average and standard error of the mean from three independent trials. Raw data and curve fits are shown in Fig. S7.

| Peptide | $IC_{50}$ (µM) monomers | $IC_{50}$ (µM) fibrils |
| --- | --- | --- |
| L57 | 0.39 ± 0.04 | 0.17 ± 0.06 |
| ST1 | 0.45 ± 0.05 | 0.56 ± 0.12 |
| ST1.1 | 0.71 ± 0.04 | 0.48 ± 0.14 |
| ST2 | 0.22 ± 0.02 | 0.99 ± 0.21 |
| ST2.1 | 0.21 ± 0.01 | 0.72 ± 0.10 |
| ST3 | 0.51 ± 0.15 | *inconclusive* |
| ST3.1 | 0.38 ± 0.03 | *inconclusive* |
| ST4 | 0.33 ± 0.05 | 0.41 ± 0.06 |
| ST4.1 | 0.42 ± 0.08 | 0.45 ± 0.08 |
| ST5 | 0.44 ± 0.01 | 1.05 ± 0.39 |
| ST6 | 0.28 ± 0.02 | 0.58 ± 0.32 |
| ST6.1 | 0.52 ± 0.08 | 0.53 ± 0.06 |
| ST7 | 0.90 ± 0.13 | 2.20 ± 0.24 |
| ST7.1 | 1.05 ± 0.17 | 2.17 ± 0.22 |

### Data from biophysical and cell-based assays

**Figure S8. Circular Dichroism spectroscopy for linear and stapled peptides.** Percent helical structure was calculated based on the amplitude of the mean residue ellipticity at 222 nm as described.[2]

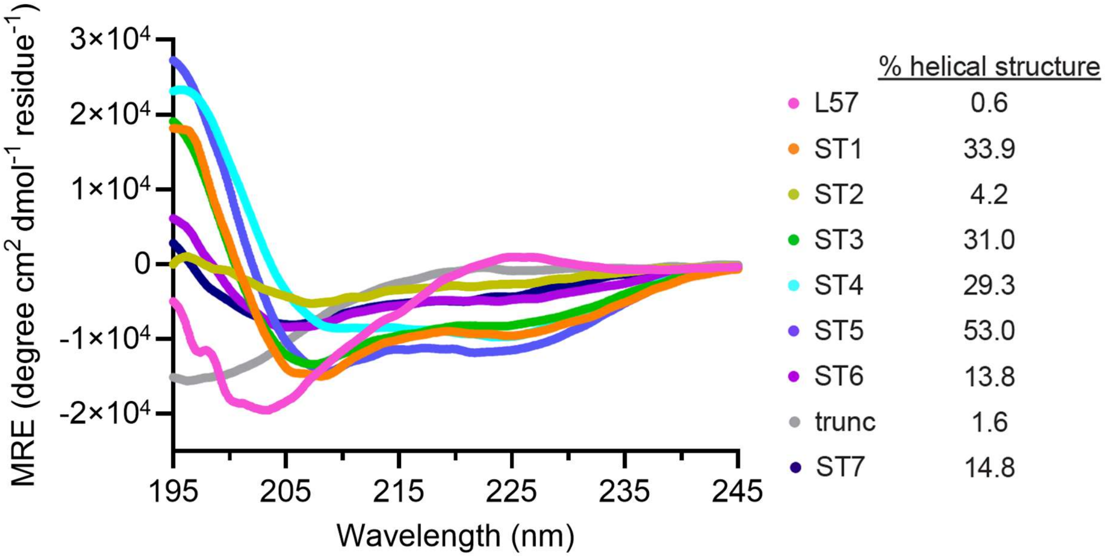


| | % helical structure |
| --- | --- |
| L57 | 0.6 |
| ST1 | 33.9 |
| ST2 | 4.2 |
| ST3 | 31.0 |
| ST4 | 29.3 |
| ST5 | 53.0 |
| ST6 | 13.8 |
| trunc | 1.6 |
| ST7 | 14.8 |

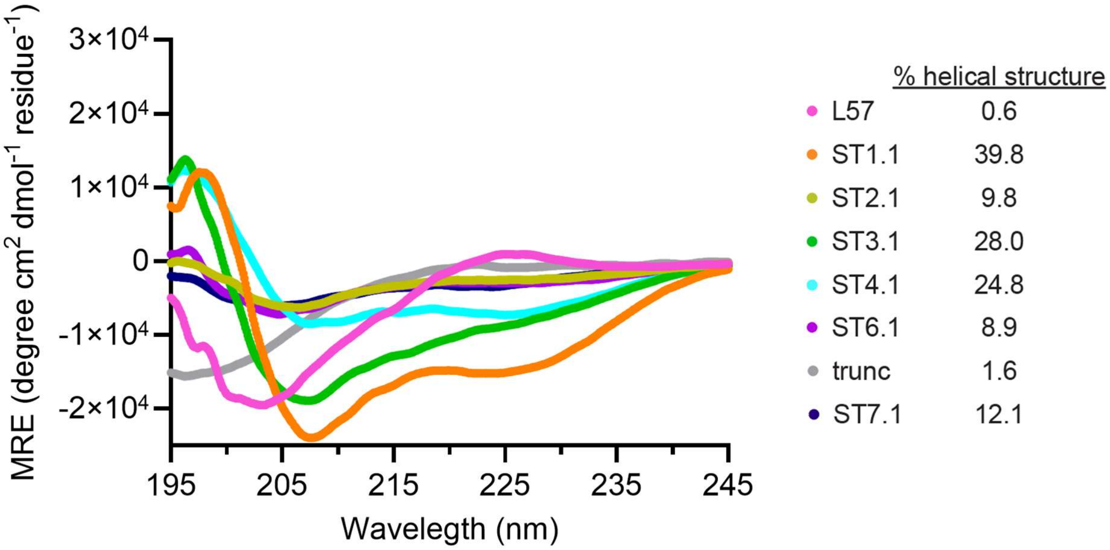


| | % helical structure |
| --- | --- |
| L57 | 0.6 |
| ST1.1 | 39.8 |
| ST2.1 | 9.8 |
| ST3.1 | 28.0 |
| ST4.1 | 24.8 |
| ST6.1 | 8.9 |
| trunc | 1.6 |
| ST7.1 | 12.1 |

**Figure S9. Lysate Stability data for selected stapled peptides.** Biological stability of L57 and stapled peptides, measured by incubating peptides in fresh HeLa lysate for 1, 3, and 6 hours. HPLC was used to quantify fraction of peptide remaining at each time point. Plot shows three independent trials, with mean and standard error. Data on additional stapled analogs are shown in Fig. S10.

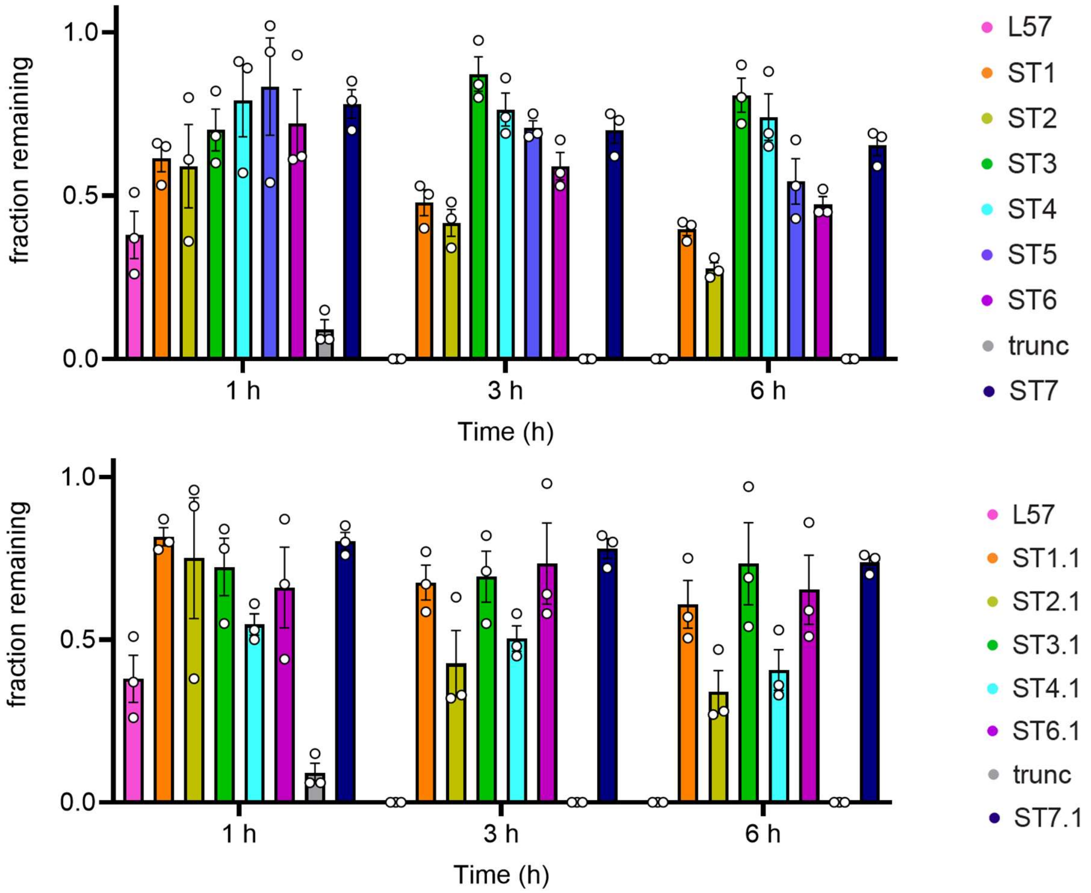

**Figure S10. Stapled peptides inhibit tau uptake in cultured H4 neuroglioma cells after 1 hour incubation.** Competition of monomeric tau uptake in H4 neuroglioma cells after 1h of incubation. Percent tau uptake were quantified by flow cytometry and data were normalized to untreated cells (0% positive) and cells treated with tau only (100% positive).

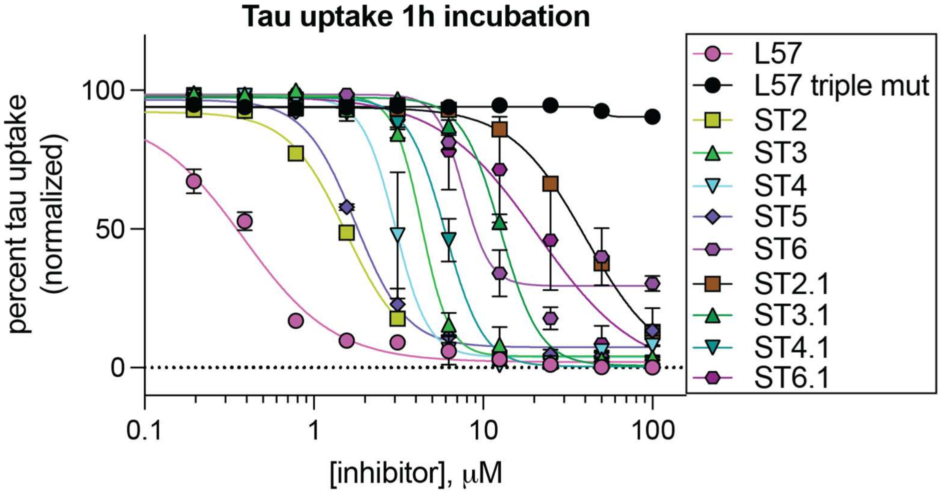


**Figure S11. Viability in H4 neuroglioma cells.** Cells were incubated with 25 μM peptide for 8 hours. Viability was measured using flow cytometry with propidium iodide as described in Methods. 90% viability is indicated with a dotted line.

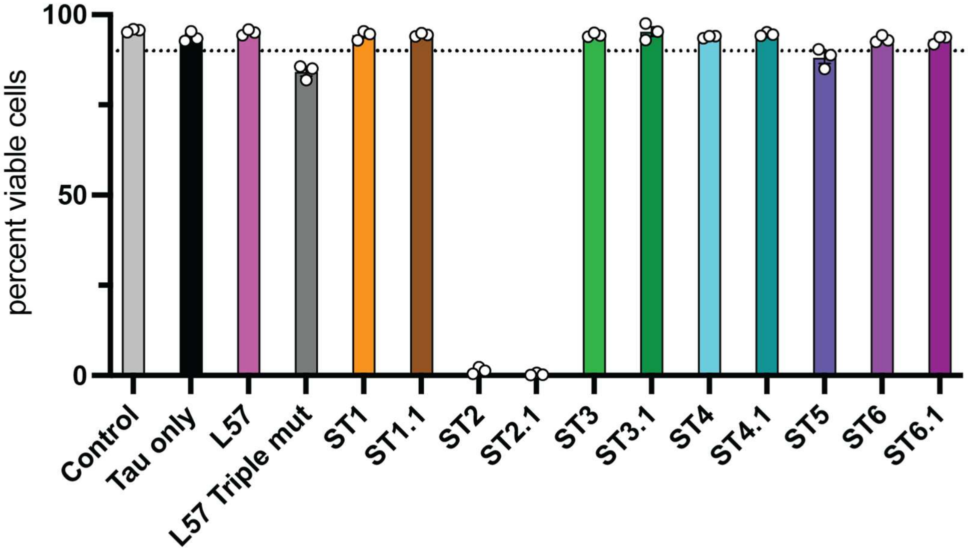

**Figure S12. Tau uptake in H4 cells after 8 hour incubation.** Competition of monomeric tau uptake in H4 neuroglioma cells after 8h of incubation**.** Percent tau uptake was quantified by flow cytometry and data were normalized to untreated cells (0% positive) and cells treated with tau only (100% positive). Average $IC_{50}$ values from 3 or 4 independent experiments are listed in Table S4.

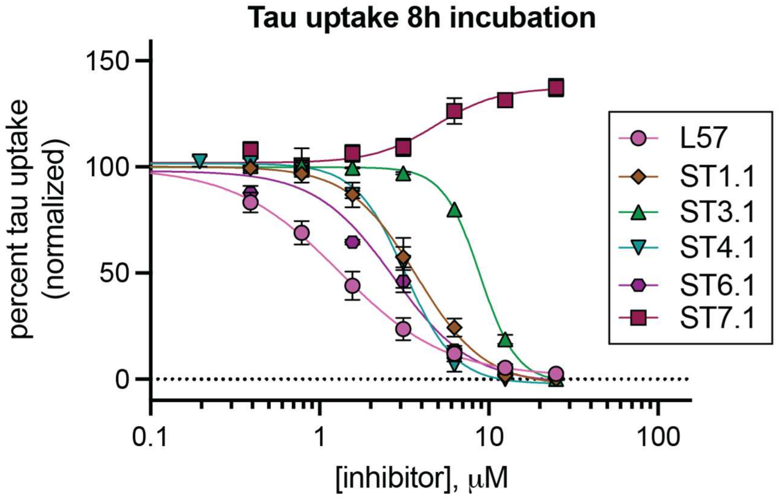


**Figure S13. Tau viability with truncated, stapled peptides.** H4 neuroglioma cells were incubated with serial dilutions of peptides for 8 hours and viability was quantified by flow cytometry using propidium iodide as described in the Methods. 95% viability is indicated with a dotted line.

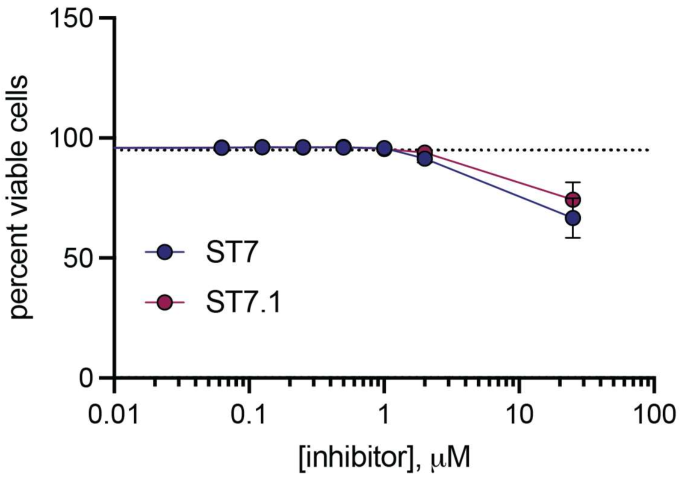

**Table S4. $IC_{50}$ values for inhibition of tau uptake in H4 cells after 8 hour incubation.** $IC_{50}$ values are reported as the average with 95% confidence intervals for 3-4 independent trials. Representative data and curve fits are shown in Figs. 4b and S12.

| Peptide | $IC_{50}$ (µM) |
| --- | --- |
| L57 | 1.44 (95% CI: 0.76-2.7) |
| ST1 | 2.09 (95% CI: 1.28-3.41) |
| ST1.1 | 3.30 (95% CI: 2.06-5.29) |
| ST2 | Not tested |
| ST2.1 | Not tested |
| ST3 | 4.94 (95% CI: 3.09-7.89) |
| ST3.1 | 7.53 (95% CI: 4.93-11.49) |
| ST4 | 2.06 (95% CI: 0.89-4.74) |
| ST4.1 | 2.98 (95% CI: 1.59-5.57) |
| ST5 | 1.72 (95% CI: 1.07-2.77) |
| ST6 | 2.05 (95% CI: 0.72-5.82) |
| ST6.1 | 2.10 (95% CI: 0.54-8.13) |
| trunc | > 25 |
| ST7 | increased uptake up to 12 µM, toxic above 12 µM |
| ST7.1 | increased uptake up to 12 µM, toxic above 12 µM |

**Figure S14. Plasma half-life and brain penetration.** Mice were injected with 20 mg/kg L57 or ST5 via intravenous tail vein injection, and plasma and brain tissue were sampled at 5 minutes, 15 minutes, and 30 minutes. Data show mean values for three mice per group. Each group was mixed among male and female mice.

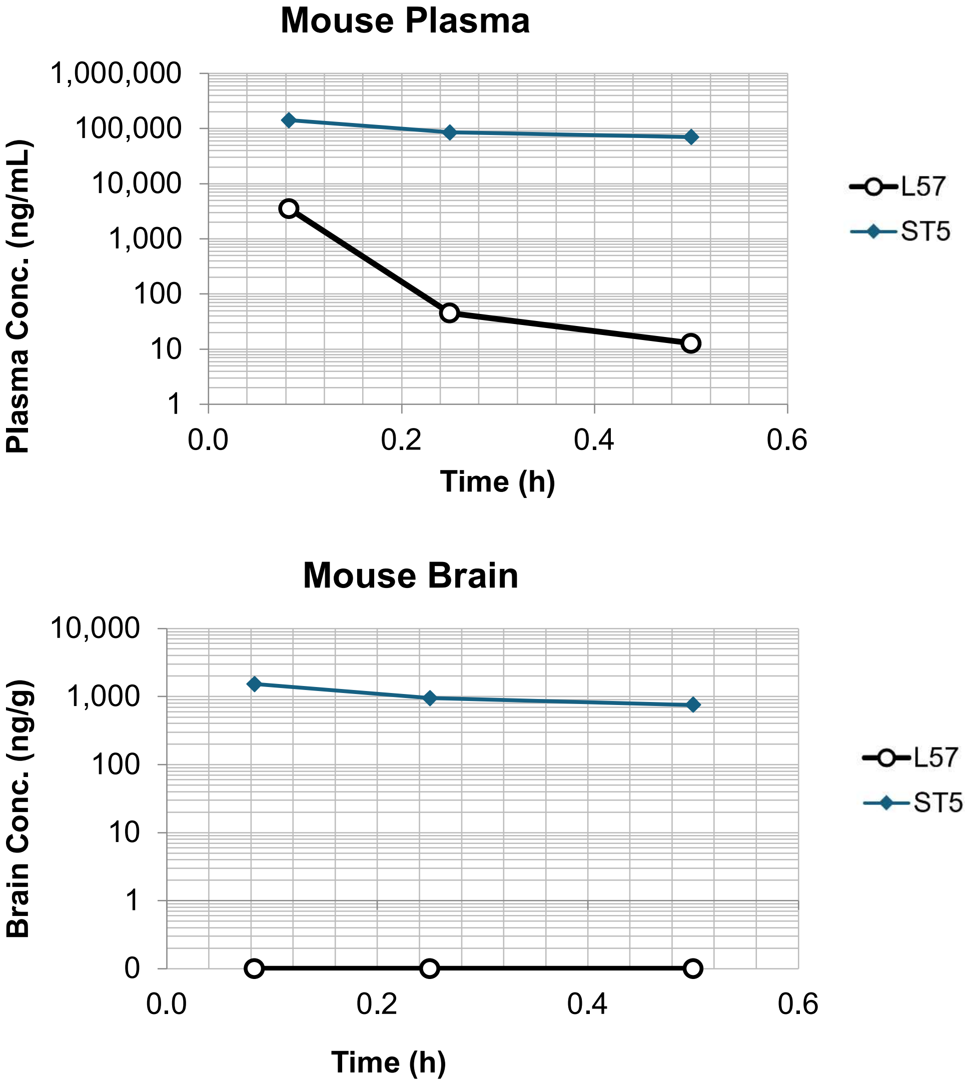
